# Urbanisation reshapes vervet monkey space use

**DOI:** 10.64898/2026.12.18.774262

**Authors:** Benjamin Robira, Stephanie Mercier, Loïc Brun, Erica van de Waal, Erik P. Willems, Sofia Forss

## Abstract

Over time, natural environments have become increasingly anthropised, affecting how resources are spatiotemporally distributed. These changes are predicted to influence both *how much* and *how* animals move. For group-living species, changes in resource distribution can reshape the ecological pressures constraining group sizes and how it affects group movement. We tested these possibilities by comparing the space-use patterns of three wild vervet monkey populations (*Chlorocebus pygerythrus*; 10 groups; 4235 group-days of observation) living in non-urban or urbanised environments in South Africa. We quantified both long-term space use (home range size - representing the exploitation range, route network density - representing the degree of spatial restriction, and route network heterogeneity - representing how selective groups are when travelling) and short-term movement patterns (daily path length - proxy for the overall foraging effort, the distance between movement breaks - proxy for the distance between foraging/resting patches, and break duration - proxy for patch exploitation). Home range size, route network density and route network heterogeneity all decreased with urbanisation, by 66, 49 and 65%, respectively. Similarly, between-break distance and break duration decreased by 36% and 29% in urbanised groups, whereas daily path length slightly increased on average across seasons by 5%. Additionally, variability in short-term movement metrics was 12% larger in non-urban environments. Group sizes did not differ between environments and affected similarly movement across environments. While smaller groups were associated with greater distance between breaks and longer break duration, this was not the case for daily path length. Overall, this study shows that urbanisation reshapes vervet monkey movement strategies by reducing long-term space use and short-term movement variability.

## Introduction

### The impact of urbanisation on resource distribution

For animals in anthropised environments, resource patterns may be radically different from those in non-anthropised environments. Agricultural landscapes, for example, have led to a homogenisation of resource types in unexpected locations (e.g., as a consequence of irrigation systems), as well as to resource phenology that is less constrained by natural periodicity than by human-imposed cycles. Such landscape transformations can radically change the ecological pressures imposed on wild animals (Rigoudy et al. 2024). Urban ecosystems represent even more extreme cases. Cities, for example, tend to have limited “green” areas, such as private and communal gardens or parks, that can host vegetation exploited by urban animals (Stillfried et al. 2017). However, while the availability of natural food decreases, new food sources become available as by-products of human consumption. Leftovers or unprotected human food (Yoda et al. 2012) and garbage (Klump et al. 2021) provide animals with resources worth exploiting, even when natural resources remain available. In Uganda, for example, chimpanzees (*Pan troglodytes*) raid crops regardless of changes in fruit availability (Lacroux et al. 2022). Indeed, human food may sometimes be easier to find than natural food, as it is often highly predictable in space and time (Fehlmann et al. 2023), providing a “buffer” for species able to flexibly adjust their diets (Evans and Gawlik 2020). As a consequence, anthropogenically driven food sources may affect diet (Murray et al. 2015; Contesse et al. 2004), life history (Cozzi et al. 2016), social organisation (Struller et al. 2022; Southwick et al. 1976), and behaviour, including movement (Cozzi et al. 2016; Quinn and Whisson 2005).

### The impact of resource distribution on movement

To meet their daily food requirements, animals may anticipate *what* resources are available, *where* they can be found, and *when* they will be available (Trapanese, Meunier, and Masi 2019). Accordingly, to follow the pace of temporal change and cope with resource heterogeneity, animals may shift their global location (Merkle et al. 2016; Aikens et al. 2020), travel longer (daily) distances (Nandintsetseg et al. 2019), and rely on memory-driven movement strategies (Sulikowski and Burke 2011; Bracis et al. 2015; Boyer and Walsh 2010; Benhamou 1994; Reyna-Hurtado et al. 2018). For example, in the tropical rainforest of the Congo Basin, following the oscillating regime of fruit abundance western gorillas (*Gorilla gorilla*) can shift their range for multiple days to sometimes distant habitats to ensure mineral balance (Robira et al. 2024). They can also travel longer distances during the frugivorous season compared with the folivorous season (Robira, Benhamou, Fuh, et al. 2023), while overall relying on memory of food tree locations and phenology to decide when and where to forage (Robira, Benhamou, Bayanga, et al. 2023; Robira, Benhamou, Fuh, et al. 2023). Driven by the pulsating regime and the heterogeneity of natural resources, an animal’s space-use pattern may thus reflect the foraging challenge it faces (Riotte-Lambert and Matthiopoulos 2020; Abrahms et al. 2021).

### The impact of urbanisation on movement

By altering the spatial and temporal distribution of resources, urbanisation is thus expected to influence animal movement (Lowry, Lill, and Wong 2013). This should affect three aspects. First, it should influence the amount animals move, i.e., the extent to which they explore and exploit their environment. Because the incentive to move generally increases when resources are scarce or unpredictable (Morellet et al. 2013), the greater spatial and temporal predictability of anthropogenic resources may reduce the need for animals to search extensively for food. Urban animals may consequently travel shorter distances both overall and between food patches. Over longer time scales, repeatedly exploiting predictable resources within a more restricted area may result in smaller home ranges. Furthermore, by buffering day-to-day and seasonal variation, urbanisation should also reduce overall variability in exploration patterns. However, urban environments are also associated with higher levels of disturbance (Gaynor et al. 2018). Repetitive disturbance should lead to more frequent displacements. Although these small-scale displacements may not affect the overall amount animals move, they should reduce continuous exploitation or resting time, visible through shorter movement pauses.

Second, urbanisation may impact how animals move by modifying their foraging and navigational strategies. Many animal species navigate their home ranges by relying on a system of game trails, often referred to as routes. These routes may allow them to monitor the environment (Guinea et al. 2019) and revisit valuable food patches efficiently. For species like frugivorous primates that rely on ephemeral but predictable resources (Janmaat et al. 2016), tracking resource phenology is key to maintaining high foraging efficiency (Robira et al. 2021). Reduced variability and increased predictability of resources should therefore facilitate phenology tracking (Robira et al. 2021) and thus likely lead to a reduced reliance on the route network.

Finally, in group-living species, movement can affect and be affected by group size, a rationale known as the ecological constraint model (Chapman 2000). Larger group size can increase the overall efficiency of foraging movement through shared knowledge (Simons 2004), and can thereby indirectly increase the sensory range of individuals by allowing them to benefit from what conspecifics also perceive (Sassi et al. 2024). However, more individuals also means more mouths to feed, which often means that larger groups have to travel farther to maintain an energetic balance (Majolo, Bortoli Vizioli, and Schino 2008). In addition, as the number of individuals increases, overall group coordination can become progressively more difficult, and conflicts may arise due to divergent needs and motivational states (King and Sueur 2011), or asymmetries in individual abilities (Herbert-Read et al. 2013). Such situations can eventually slow down the group. Thus, an optimal group size may emerge to maximise the benefits of movement while minimising its costs (Grove 2012). By affecting the quality, quantity and distribution of resources, urbanisation may thus play a role in shaping both the direct effect on group size (i.e., what is the optimal group size) and its cascading effects (i.e., how group size affects group movement).

### Vervet monkeys as a model system

In this study, we aimed to characterise the space-use patterns of wild, group-living vervet monkeys (*Chlorocebus pygerythrus*) living in semi-urban (mosaic of urban and forest patches; three groups) and non-urban (lowly anthropised habitat only; seven groups) environments. Vervet monkeys are considered opportunistic generalists. They typically rely on patchy and ephemeral foods such as fruits, seeds and young leaves (Tournier et al. 2014; Brun et al. 2022), but also on insects and small invertebrates, and frequently feed on anthropogenic foods when available (Cancelliere et al. 2018; Thatcher, Downs, and Koyama 2020; Felsch et al. 2026). Travelling both arboreally and terrestrially, human infrastructures pose little limitation to their movement, making their space use a direct indicator of their foraging strategies. Based on GPS tracking data, we sought to understand whether an urbanised environment was associated with changes in space-use patterns compared with monkeys from non-urban environments. We focused on monkey groups’ space-use patterns at two temporal scales: long-term (over multiple weeks) and short-term (over a day). Specifically, we described long-term trends in space use by estimating groups’ home ranges, and refined a methodological approach to map the route networks within each home range and estimate their density and heterogeneity (see Supplementary Material, Validating route network identification procedure). At the short-term scale, we estimated the daily distance travelled (hereafter daily path length), between-break distance (the distance between stationary events, i.e., when monkeys remained at the same location for long periods), and break duration, and further investigated whether daily estimates changed across seasons (fruit-rich *vs* fruit-poor seasons) and with group size. Because of the expected impacts of urbanisation on resource distribution described above, we expected all these space-use metrics to be lower and less variable in the urbanised environment.

## Methods

### Movement data collection

Movement data were collected on habituated vervet monkey populations at three field sites which differed in their level of urbanisation ().

### Non-urban sites: “Mawana” and “Lajuma”

Six groups were tracked in the Mawana Game Reserve, KwaZulu-Natal Province, South Africa (28.0055°S, 31.2059°E) under the umbrella of the INKAWU Vervet Project, from December 2011 to August 2014, totaling 3211 group-days of tracking. Time gaps in data collection occurred inconsistently (max gap = 391 days, Figure S1). Data were collected by collaring one individual per group. GPS loggers were produced by e-Obs (https://e-obs.de/), and deployed on a single adult female within each group. They were programmed to collect coordinates at 30-min intervals during the animals’ daily activity period. The Mawana Game Reserve is located in a savanna habitat (Rutherford, Mucina, and Powrie 2006; Van Wyk 2013), regenerated from past farmlands. This leads to a mosaic structure where dense forest patches alternate with open woodlands and dense thickets of early successional trees and shrubs. Additionally, rivers, roads, and fence lines enforce the habitat fragmentation. This site exhibits marked seasonal differences in rainfalls, reflected in vegetation abundance and fruit productivity between summer (November to March) and winter (April to October). Temperature ranges between a monthly average of 21.75° and 28.43°, peaking in February and being the lowest in July. Rainfall ranges between a monthly average of 7.67 mm and 111.92 mm, peaking in March and being the lowest in July (Figure S2). At this site, during the time of data collection, the monkeys also underwent frequent “field” experiments, to test for information transmission related to foraging, cooperation, cognitive abilities or predation (Waal, Borgeaud, and Whiten 2013; Borgeaud, Waal, and Bshary 2013; Waal, Claidière, and Whiten 2015; Arseneau-Robar et al. 2016).

Additionally, one group was tracked at the Lajuma Research Centre located in the western part of the Soutpansberg Mountain range, South Africa (23.0000°S 29.8667°E) from May 2005 to April 2006, seven days a month, totaling 84 days of tracking. Data were collected with a handheld GPS (Garmin GPS 72; Garmin, Olathe, Kansas, USA) at a 30-min interval from dawn to dusk. The Lajuma site is a mountainous area (ranging from ca. 1150 to ca. 1750 meters) hosting an endemic Soutpansberg mist-belt forest which combines structural and vegetational elements of the forest, thicket, savanna, and grassland biomes. The area presents seasonal differences in temperature and rainfalls with a hot but rainy summer (December to February) and a cold but dry winter (May to August), respectively associated with higher and lower fruit availability (Willems, Barton, and Hill 2009). Temperature ranges between a monthly average of 20.32° and 28.83°, peaking in November and being the lowest in July. Rainfall ranges between a monthly average of 0 mm and 86.44 mm, peaking in January and being the lowest in June,July,September (Figure S2). At this site, monkeys could also be subject to some field experiments, although to a lesser extent than in Mawana (Barnes et al. 2026).

### Semi-urban site: “Simbithi”

Three groups were tracked in the Simbithi Eco-Estate, Ballito, KwaZulu-Natal Province, South Africa (29.5140°S, 31.2197°E) under the umbrella of the Urban Vervet Project, from January 2023 to July 2025, totaling 940 group-days of tracking. Time gaps in data collection occurred inconsistently (max gap = 137 days, Figure S1). Data were collected using the GAIA application installed on outdoor rugged phones (Blackview devices BV4900) set up to continuously record movement, either concomitantly or alternatively (depending on the workforce at the time) and following the group closely (i.e., within 20 meters from at least one individual) for more than 6 h (the effective duration of a tracking shift; this amounted 57, 73, 73% of the monitored days for each group) or for less. The Simbithi Eco-Estate is a recent urbanised area (ca. four decades) where human-planted local vegetation alternates with impervious surfaces of roads and buildings, creating a fragmented landscape that is fully exploited by vervet monkeys (Patterson, Kalle, and Downs 2018) who feed both on non-anthropogenic and anthropogenic foods (Thatcher, Downs, and Koyama 2020; Felsch et al. 2026). It hosts around 1600 residences for about 460 hectares (i.e., ca. 350 residences/km^2^, https://www.simbithi.com/property/), thus leading to a moderate degree of urbanisation (i.e., an urban cluster, Dijkstra et al. 2021). The local climate is warm and temperate. While there is a hot wet summer (November to March, Thatcher, Downs, and Koyama 2024), a decent amount of rain does occur throughout the whole year, even in the colder drier winter months. Temperature ranges between a monthly average of 22.84° and 27.56°, peaking in January and being the lowest in July. Rainfall ranges between a monthly average of 16.48 mm and 109.67 mm, peaking in October and being the lowest in June (Figure S2). This leads to an overall greener habitat, less marked by seasonality in fruit abundance than the two other sites.

### Space-use metrics extraction

All data processing and analyses were conducted with *R* software (v.4.3.3 and v.4.5.2, R Core Team 2024). Packages subsequently mentioned refer to *R* packages, and unless readily available in *R*, are associated with their corresponding reference.

Based on cleaned and standardised tracks across datasets (see Supplementary Material, Data cleaning), we described space-use strategies based on three long-term metrics (home range size, route network density, and route network heterogeneity) and three short-term metrics (daily path length, between-break distance and break duration) which should reflect the exploration/exploitation behaviour of the monkeys (Table S1).

#### Long-term space-use metrics

##### Home Range Size (HRS)

For each tracked group, we defined home ranges as stationary spatial ranges (Burt 1943). To do so, we used a two-step approach. First, we determined stationary spatial range periods using bivariate segmentation (on easting, *x*, and northing, *y*, coordinates) based on Lavielle’s method (Lavielle 2005; “segmentation” function of the *segclust2d* package Patin et al. 2020). For each stationary period, we then estimated the 50% (core area) and 95% (home range) spatial utilisation distribution (UD) with Brownian-bridge-based kernels (Benhamou 2011) using the *adehabitatHR* package (Calenge 2024) (see Supplementary Material, Home range and route network estimation, for further description of the parameterisation of this approach). The home range size (i.e., the surface covered by the 95% UD) was then estimated to account for topography, as our study areas include hilly landscapes (“surfaceArea” function of the *sp* package, Pebesma and Bivand 2005; Bivand, Pebesma, and Gomez-Rubio 2013). Elevation data were accessed from the Amazon Web Service using the *elevatr* package (Hollister et al. 2025).

At the study site of Simbithi, a fence crossable by the monkeys but not by ourselves, affected the tracking of one group. This group lives at the edge of the Eco-Estate and sometimes ranges outside, in the neighbouring forest. Therefore, for this group, we also corrected the home range size since it may have been underestimated (hence, in favour of our prediction). Specifically, we mapped the restricted forest area (due to the presence of a highway and roads around) possibly used (as certified by the human observers, who could keep sight of the group with binocculars) using Google Earth. We then added this size of the area to the estimated home range sizes.

##### Route Network Density (RND)

After having estimated each home range, we estimated the associated route networks (see Supplementary Material, Validating route network identification procedure, for a proof of concept of this approach). We defined routes as *repeatedly* travelled *linear* features. The notion of *repeatability* here covers both an *absolute* and a *relative* dimension. To be considered a route, the monkeys had to travel the same path *several times*. Some areas may have been used more than others, and similarly some routes may have been used more than others. Yet, this does not imply that underused areas are necessarily deprived of routes. To account for the *absolute* aspect of repeatability, we only considered the 95% UD which we re-estimated *without* diffusion, reflecting the fact that animals should stick to the route itself when travelling. We then considered routes as density ridges of the standardised cropped UD (which is thus analogous to a 2D probability density). Density ridges delineate the curves in a density distribution where the probability is locally maximised along their normal direction, as would be the case for a route (Fagan et al. 2025). See Supplementary Material, Home range and route network estimation, for further description of the implementation of this approach. Supplementary Material, Home range and route network illustrations, visualises the identified home ranges and associated route networks, for each study group. We defined the route network density as the proportion of space occupied by routes within the groups’ home ranges. To have a scalable measure with home range size, we used Mitani and Rodman’s defendability index (Mitani and Rodman 1979).

##### Route Network Heterogeneity (RNH)

We also described global heterogeneity in route-use, that is the tendency of some routes to be used more than others. We measured this heterogeneity as the skewness of all relative local probabilities of use (i.e., the values of the UD), crossed by routes.

Additionally, as further description of monkeys’ movement, we also calculated the overlaps between consecutive home ranges and route networks within groups (Supplementary Material, Long-term supplementary measures: Core range size, home range shift distances, within-group consecutive home ranges’ overlaps). However, due to some groups restricting their space use to one home range only, we did not statistically investigate the consequence of environmental variations on them.

#### Short-term space-use metrics

##### Daily Path Length (DPL)

The daily path length corresponds to the cumulated distance between successive GPS locations within a day.

##### Between-Break Distance (BBD)

Between-break distance corresponds to the daily average of distances between break locations. We defined a break when two consecutive locations (hence separated by 30 minutes) were separated by a maximum of 40 meters, which is two times the value used to consider movement stationarity when estimating home ranges. This way we accounted robustly for potential GPS error and the group spread (observers often walked from one individual to another within the group to collect behavioural data). A break stopped when the distance between two consecutive locations was larger than 40 meters. Such a break can reflect restricted foraging, resting or social events (e.g., grooming or playing). We then estimated the distance between the average location of each break (i.e., the BBD).

##### Breaks Duration (BD)

Break duration corresponds to the daily average of the durations of breaks. We assumed a break to be continued as long as consecutive locations were within 40 meters.

### Statistical analysis

We used linear models to analyse the long-term and short-term space use response of vervet monkeys to environmental conditions (urbanisation and season). We expected all metrics to decrease with urbanisation, either because the urban environment constrains space use (Tucker et al. 2018), or because it offers a less challenging context to find food (more predictable and added anthropogenic food sources), with less marked seasonal variations compared with non-urban environments. In daily metrics, we expected an urban buffer to translate into less variability from day to day overall. As such, we specifically used hierarchical linear models (Cleasby, Nakagawa, and Schielzeth 2015) for daily metrics to account for both an impact of urbanisation and seasons on the mean and variance response. Hierarchical models not only model a mean response (i.e., referred to as the **conditional effect**), but also consider the deviation to this mean response (i.e., the variance) by also modelling the residual variance (referred as the **dispersion effect**), relaxing the assumption that the residuals are sampled from one unique Gaussian distribution. This gave us the possibility to test whether urbanisation buffers environmental challenges overall (effect on the mean expected) or only in some extreme cases (effect on the variance expected).

#### Long-term metrics

For the three long-term metrics (HRS, RND, RNH), we used the same model structure as follows

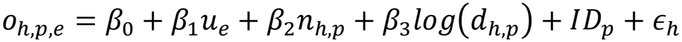

where *o* represents the output response variable (HRS, RND, or RNH) for each home range *h* of each group *p* living in environment *e*. *u* represents the urbanisation level (categorical; semi-urban *vs* non-urban). *n* represents the average group size (number of adults/subadults and juveniles; infants were excluded) during the duration (i.e., lifetime) *d* of the home range. We controlled for *n* and *d* as we expected that environment exploitation requirements to increase together with the number of individuals (Robira et al. 2026), and over longer time periods (hence longer home range lifetime), as it should be associated with groups covering larger areas (Janmaat and Chancellor 2010). *ID_p_* represents the random effect of the group id. The *β*s are the estimated parameters. Note that route-based metrics were not investigated for Lajuma site, as data were not collected over enough days to do so.

#### Short-term metrics

To investigate the daily response of vervet monkey movement to the environmental conditions, we used two different model structures (to avoid overparameterisation) to model a *mean* and a *dispersion* response. We modelled the variation of the output variable *o* (DPL, BBD, or BD) for a day *i* (belonging to the fortnight week *w*) of the group *p* living at site *s* using a Gamma generalised linear model with a log-link:

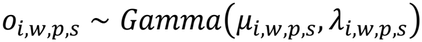

We constrained the data to the days when the DPL was within the 99*^t^*^ℎ^ percentile, to avoid abnormally high values likely to be associated with GPS dysfunction, and only focused on days for which at least five hours of effective tracking (i.e., not accounting for time gaps in the tracking of more than 60 minutes) were available.

*Mean conditional model structure.* The expected value *μ_i_*_,*w*,*p*,*s*_ was modelled as:

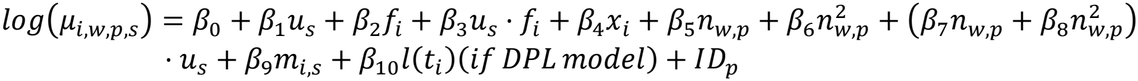

*u* represents the environment (binary; semi-urban *vs* non-urban) and *f* the seasonal fruit availability (binary: fruit-poor or fruit-rich; the additive, but not interactive term, being considered as a control predictor). Fruit availability shows a general association with temperature (the higher, the more fruits) and rainfall (the rainier, the more fruits) patterns (Tutin and Fernandez 1993; Dunham et al. 2018). Since a direct measure of fruit availability was unavailable at the study sites, we thus retrieved average daily temperature and overall daily rainfall data from the Open Meteo repository using the *openmeteo* package (Pisel 2023). Figure S2 illustrates the observed monthly variations. We then extracted a meteorological daily index *m_i_*_,*s*_ for a given site *s* as 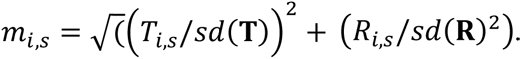 This was used as a control predictor to account for environmental differences between days and habitats. We then defined the daily meteorological anomaly *a_i_*_,*s*,*y*_ at site *s* during year *y* such as *a_i_*_,*y*,*s*_ = *k*(*m_i_*_,*s*_) − *k*(*m̄*)*_s_*_,*y*_, where *k()* represents a Gaussian kernel used for smoothing the time series (“ksmooth” function of the *stats* package, with a bandwith set to 30 days). The fruit-poor season corresponded to any time period comprised between the first and last occurrence of negative meteorological anomaly. The opposite period corresponded to the fruit-rich season (Figure S3). To ease interpretability when the interaction (i.e., the product) was not significant, we present the models when the variables were only additive and only report the likelihood ratio test comparing the models with and without the interaction. *x* represents a categorical variable whether field experiments (and whether it was involving a food reward, or a predation stimulus) were conducted during the day of record *i* (i.e., “None”, “Food”, “Predation”), as such experiments may have occurred at Mawana and Simbithi. We indeed expected such experiments to interfere with the natural monkey behaviour. On the one hand, experiments including nutritional rewards (labelled as “Food”) potentially discourage movement. Accordingly, we additionally removed experimental days, during which a large number of monkeys were provided with a large quantity of food, as monkeys should move less during these days. On the other hand, experiments mimicking predation events (labelled as “Predation”) should encourage movement, as part of a predator-avoidance response. *n* represents the group size (number of adults/subadults and juveniles; infants were excluded as they are not independent movers). We used biweekly census to estimate these sizes (accessible for 97% of the observational days; one group at Mawana had no such information and was dropped out for this analysis). This removed short-term variability due to independent exploration (hence fission from the group) which may take place for some individuals (sub-adult males in particular). It also reduced the biases in daily inventories, where human observers may miss some individuals at a given day. We specifically used a second-order polynomial form to account for the fact that movement can scale with group size following a trade-off between the energetic requirement and the inertia of moving, both of which should increase with the group size (Robira et al. 2026). *t*, the tracking time, for a day *i* represents the total duration from the first location record of the day, to the last one, removing time gaps where groups were lost. This is added as a control variable for the DPL model because, due to a difference in sampling effort, our data presented a considerable amplitude in tracking time, likely affecting DPL. *l()* represents the logarithmic function. The *β*s are the estimated parameters. *ID_p_* represents the random effect of the group id on the intercept and is sampled in a Gaussian distribution N(0, *σ_ID_*) whose variance *σ_ID_* is estimated. The error term (i.e., the residuals) *ε_i_*, the random noise, was drawn from 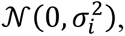 where 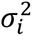 were used as a response variable in the dispersion model (see below).

##### Dispersion model structure

To account for inhomogeneous variance in the movement metrics, we modelled the dispersion parameter *λ_i_*_,*w*,*p*,*s*_ on the log scale as a function of site-level urbanisation, season, and meteorological conditions:

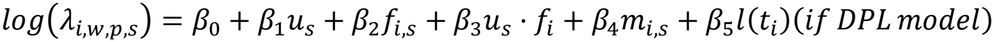

where all parameters are described as for the mean model. As previously, if the interaction of urbanisation and season proved to be insignificant, we only considered the additive terms.

#### Group size comparison

We compared group sizes between the two environments using a Poisson GLMM, accounting for repeated measurements of the same groups through a random intercept for group identity and temporal autocorrelation using an Ornstein–Uhlenbeck (OU) correlation structure.

#### Model implementation and test

We fitted all models with the “glmmTMB” function of the *glmmTMB* package (Brooks et al. 2017; McGillycuddy et al. 2025). For each model, most continuous predictors were z-transformed (mean of 0 and standard deviation of 1) to ease interpretability (Schielzeth 2010). We tested variable significance altogether or singularly using likelihood ratio tests. Finally, we verified all necessary assumptions for such modelling, and models’ robustness, which highlighted no major issue (see Appendix, Models’ implementation and verifications). To present the models’ estimated marginal means (i.e., when other covariates’ effects are averaged), we relied on the *emmeans* package (Lenth and Piaskowski 2025). Any quantitative reference to a singular predictor thus corresponds to its marginal effect.

## Results

### Group size does not differ between environments

We found no evidence of a difference in group size between environments (Chi = 0.29, df = 1, p = 0.588)).

### Long-term metrics: Urbanisation reduces home range, route-network size, and route-use heterogeneity

In the groups’ home ranges, the core area (50% of the UD) covered on average 21% ([min, max] = [13, 34]) of the total home range area (95% of the UD; Figure S5A). Overall, vervet monkeys’ site fidelity was high: home ranges were used for an average of 255 days (Table S1; although this may be incorrectly estimated due to data collection gaps which can lead to missing a spatial shift). As such, during their study time, groups used from 1 to 5 home ranges (Table S1). When the groups changed home range, the home range barycenter shifted by 267 meters ([min,max] = [35, 969], Figure S5B; Table STable S1), resulting in a total volumetric overlap (i.e., taking into account space use intensity in addition to surface overlap) of 0.8 ([min,max] = [0.6, 0.93], Figure S5C). Within these overlaps, 61% of the routes were on average the same as the most anterior route network (surface overlap), a value tendentially higher than what would be expected by chance (ratio between the observed overlap and the expected overlap under null condition: mean [CI_95%_] = 1.11 [1.05, 1.17]).

#### Home Range Size (HRS)

Urbanisation affected the observed size of vervet monkey home ranges, with a decrease of 82.32 ha (CI_95%_ = [47.45, 117.2]) in the urbanised environment compared with non-urban environments, that is of about 66% (CI_95%_ = [46, 81]) (Table 2 and Figure 2 and Figure S8). By contrast, the size of the home range was unaffected by the size of the group (*p* = 0.438).

**Figure 1:**
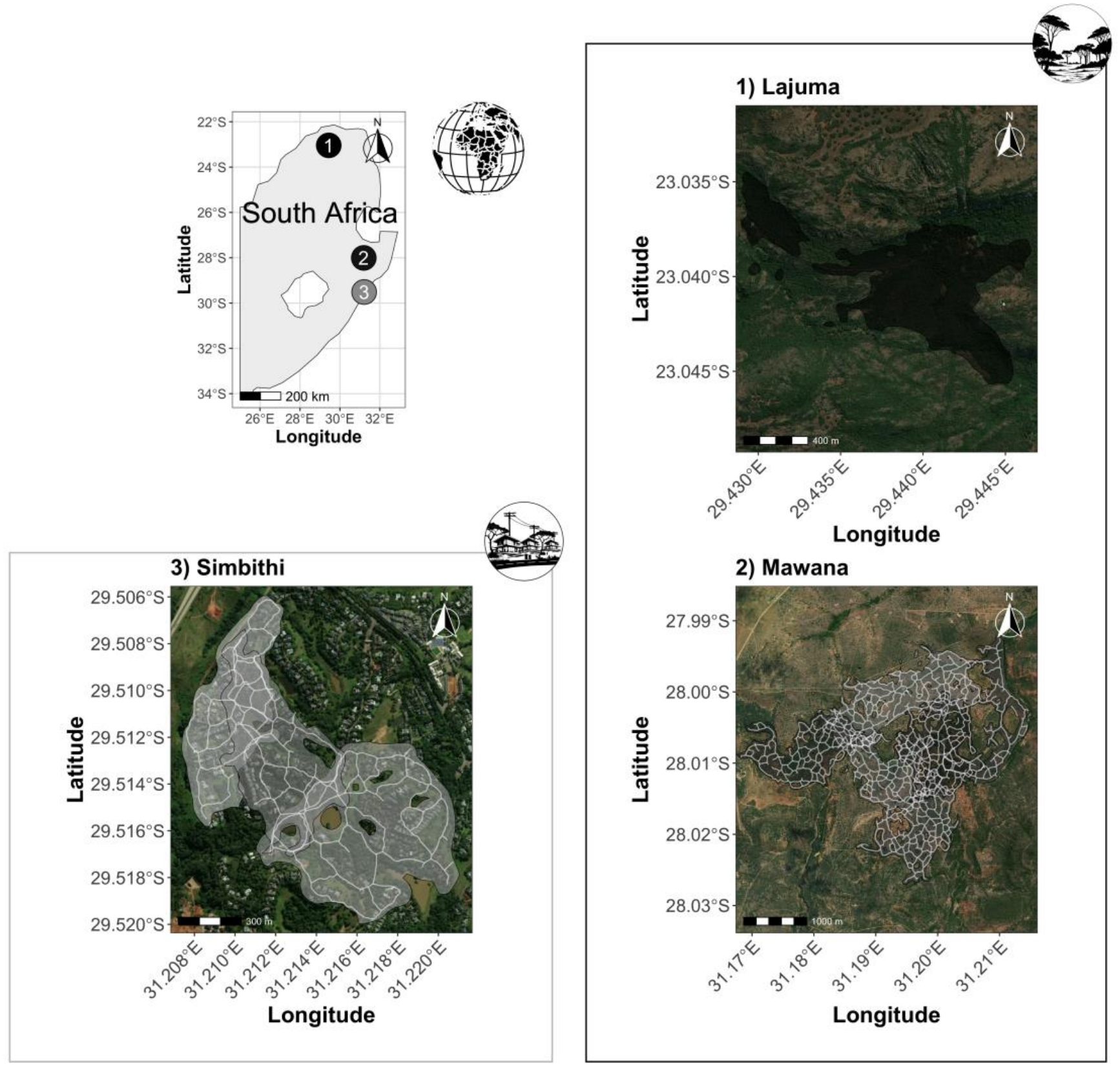
Study site locations, monkey groups’ study ranges and their route network distributions | We tracked three groups at Simbithi, six groups at Mawana, and one group at Lajuma. For readability, the maps illustrate the whole study ranges (the semi-transparent polygons; black-contoured for each group) and their route networks (the grey lines). These ranges correspond to the 95% utilisation distribution (UD) computed over the whole tracking period, from which the route network was extracted as explained in the Methods section. To be comparable with Lajuma site (1), where tracking occurred only seven days per month, we subsampled for this figure the tracks at the other two sites (Mawana (2) and Simbithi (3)) to reach comparative cumulated tracking hours per month.

**Figure 2:**
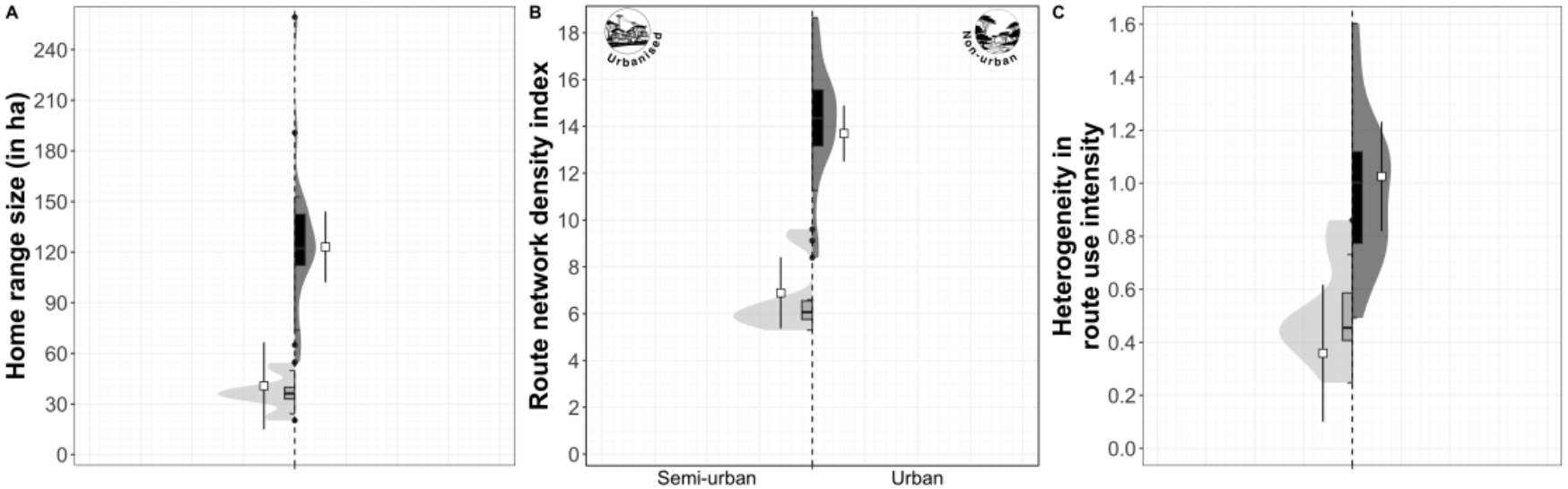
Urbanisation reduced (A) Home Range Size, (B) Route Network Density and (C) Route Network Heterogeneity | The raw values’ distribution is depicted by the half-violins and half-boxplots. The white squares and black vertical segments represent the model predictions and their 95% confidence intervals. Within each plot, left are the semi-urban groups, right the non-urban ones.

**Table 1:** Definitions of long-term and short-term variables used to describe and statistically investigate space use of vervet monkeys in the study as a function of urbanisation.

| **Variable** | **Abbreviation** | **Definition** | **Ecological.proxy** | **Value.range** |
|---|---|---|---|---|
| Home Range Size | HRS | Size of the home range, that is the area corresponding to the 95% of the utilisation distribution (i.e, a 2D spatial relative presence probability distribution) during a stationary space use period (i.e., the 'home range' lifetime). | Proxy for how much space the monkeys need to live. Larger values mean the monkeys uses a bigger area, suggesting wider-ranging resource use or lower resource density. | [0, +∞] |
| Route Network Density | RND | Mitani and Rodman's defendability index, such as the route network density equals sqrt(r/(4a/pi)), where r is the cumulated length of the route network (in m), and a is the area of the associated home range (in m<sup>2</sup>). | Proxy for how satured the home range is with travelling routes. Higher values mean the animal has a denser network of routes. | [0, +∞] |
| Route Network Heterogeneity | RNH | Skewness of all cell values from the raster depicting the home range (resolution of 30 m) which were crossed by routes. | Proxy for how selective an animal is when travelling. It indicates whether an animal uses its paths evenly or sticks to a few highways. High skewness means they are very picky about which specific paths they reuse, leaidng to such highways. | [-∞, +∞] |
| Daily Path Length | DPL | Total distance travelled during the day. | Proxy for how much the monkeys move or explore within a day. Higher values mean that the monkeys travel longer distances, indicating more active exploration or directed relocation overall. | [0, +∞] |
| Between-Break Distance | BBD | Distance between two consecutive break locations. | Proxy to measure the dispersion of favoured resources/areas where monkeys rest, socialise or feed over a prolonged period of time. Higher values mean that the monkeys had to travel longer distances to reach key locations. | [0, +∞] |
| Break Duration | BD | Duration of a break. | Proxy for how long an area can be exploited (either for feeding, socialising or resting). Higher values mean that the monkeys spent most of their time at specific locations. | [0, +∞] |

**Table 2:** Models’ summary table of long-term metrics: Home range size (HRS), route network density (RNS) or route network heterogeneity (RNH) as a function of urbanisation and other control variables (see Methods section) | The significant p-values (p < 0.05) are highlighted in bold. CI corresponds to the 95% confidence intervals.

|  | **Model HRS** |  |  | **Model RND** |  |  | **Model RNH** |  |  |
| *Predictors* | *Estimates* | *CI* | *p* | *Estimates* | *CI* | *p* | *Estimates* | *CI* | *p* |
|---|---|---|---|---|---|---|---|---|---|
| (Intercept) | 121.08 | 99.64 – 142.52 |  | 13.59 | 12.37 – 14.80 |  | 1.04 | 0.83 – 1.25 |  |
| Urbanisation [Urban] | -82.32 | -117.20 – -47.45 | **0.001** | -6.81 | -8.91 – -4.71 | **< 0.001** | -0.67 | -1.01 – -0.32 | **0.002** |
| Group size (scaled) | 6.69 | -10.29 – 23.66 | 0.438 | 0.38 | -0.68 – 1.45 | 0.486 | -0.03 | -0.17 – 0.11 | 0.668 |
| Lifetime (log of days,scaled) | 16.72 | 1.68 – 31.76 | 0.039 | 0.88 | -0.05 – 1.81 | 0.073 | -0.10 | -0.19 – -0.02 | 0.03 |
| Random Effects |  |  |  |  |  |  |  |  |  |
| σ2 | 1121.95 |  | 1121.95 |  | 4.74 |  |  | 0.03 | 0.03 |
| τ00 | 106.12 id |  | 106.12 id |  | 0.00 id |  |  | 0.04 id | 0.04 id |
| ICC | 0.09 |  | 0.09 |  | 0.00 |  |  | 0.56 | 0.56 |
| N | 9 id |  | 9 id |  | 8 id |  |  | 8 id | 8 id |
| Observations | 26 |  |  | 25 |  |  | 26 |  |  |
| Marginal R2 / Conditional R2 | 0.645 / 0.676 |  |  | 0.745 / 0.745 |  |  | 0.618 / 0.831 |  |  |

#### Route Network Density (RND)

Urbanisation affected the observed size of route network, with a decrease of 6.81 in the defendability index (CI_95%_ = [4.71, 8.91]) in the urbanised environment compared with non-urban environments (i.e., denser network in non-urban sites), that is of about 49% (CI_95%_ = [37, 59]) (Table 2 and Figure 2 and Figure S8).

#### Route Network Heterogeneity (RNH)

Urbanisation affected the heterogeneity of route-use (i.e., whether some routes are more regularly used than others), with a decrease of 0.67 of the skewness of use (CI_95%_ = [0.32, 1.01]) in the urbanised environment compared with non-urban environments (i.e., monkeys favouring specific routes more in non-urban sites), that is of about 65% (CI_95%_ = [39, 82]) (Table 2 and Figure 2 and Figure S8).

### Short-term metrics: Urbanisation decreases the variability in Daily Path Length, Between-Break Distance and Break Duration

#### Daily Path Length (DPL)

Urbanisation and season did not jointly affect mean DPL (*χ*^2^ = 0.23, df = 1, p = 0.634; Table 3 and Figure 3). Rather, season affected independently mean DPL (LRT = 14.7, df = 1, p < 0.001, Table 3, Figures 3 and Figure S9). Specifically, DPL increased in the fruit-poor season of 73 m (CI_95%_ = [35, 110], which represents an increase of 4% (CI_95%_ = [2, 7]) (Table 3 and Figure 3). By contrast, when all other covariates’ effects were averaged, urbanisation led to a 5% (CI_95%_ = [-12, 26]) increase of DPL. Furthermore, group size also affected DPL but this depended on urbanisation (*χ*^2^ = 24.04, df = 2, p < 0.001). The largest and smallest groups had the largest DPL in the urbanised environment, while the pattern was opposite in the non-urban environment (Table 3, Figures 4 and Figure S9). Besides, DPL decreased during food-experiment days, but remained mostly unchanged during predation-experiment days (Table 3 and Figure S9).

**Figure 3:**
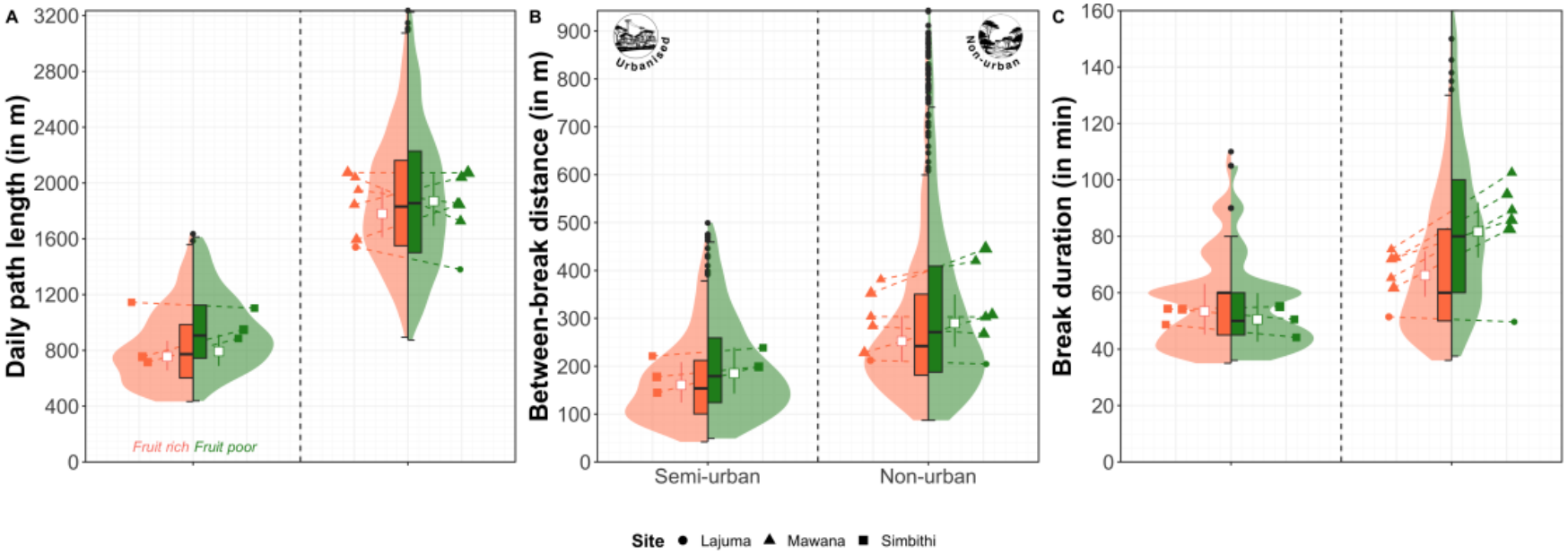
Urbanisation reduced variability in (A) daily path length, (B) between-break distance and (C) break duration | The 95% density curves of raw data are shown with a semi-transparent background for each season and urbanisation level. The site averages and their 95% confidence intervals are shown by the plain points and matching vertical segments in colour. The size of the points is relative to the number of observation days. The model marginal predictions and their 95% confidence intervals are shown by the white squares and matching vertical segments. Within each plot, left are the urban groups, right the non-urban ones.

**Figure 4:**
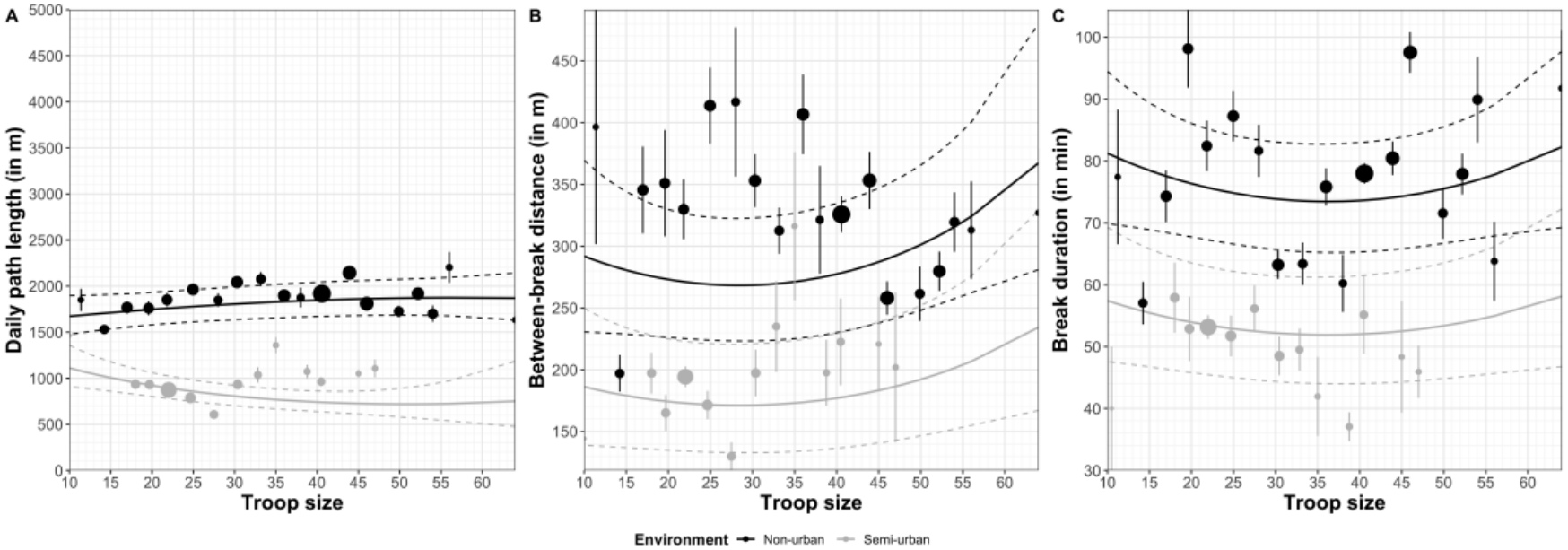
Group size affected (A) Daily Path Length, (B) Between-Break Distance and (C) Break Duration | The plain lines represent the marginal average prediction (adjusted for the average tracking time in each environment), while the dashed/dotted lines represent the 95% confidence interval. The points represent the raw data.

**Table 3:**
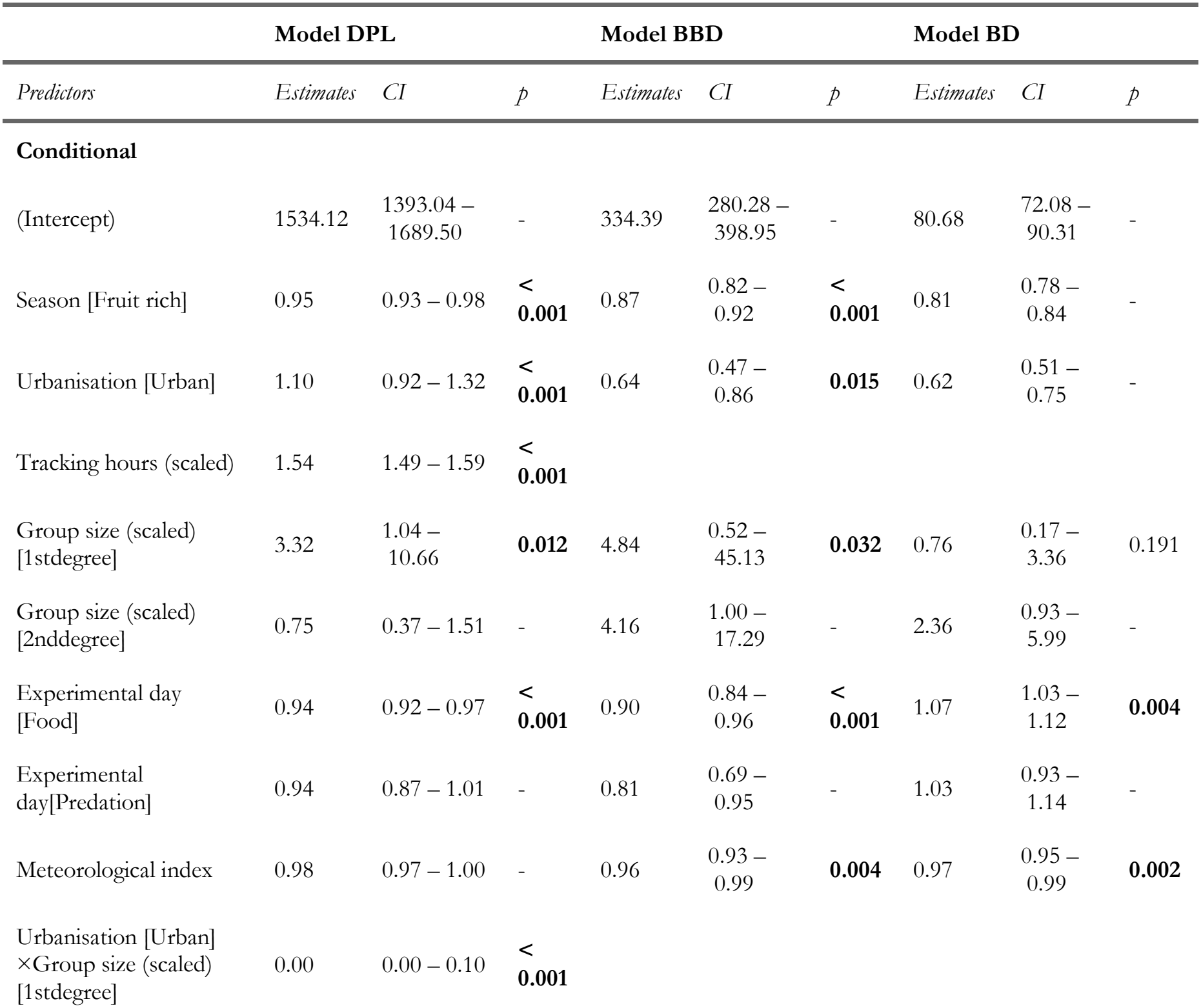
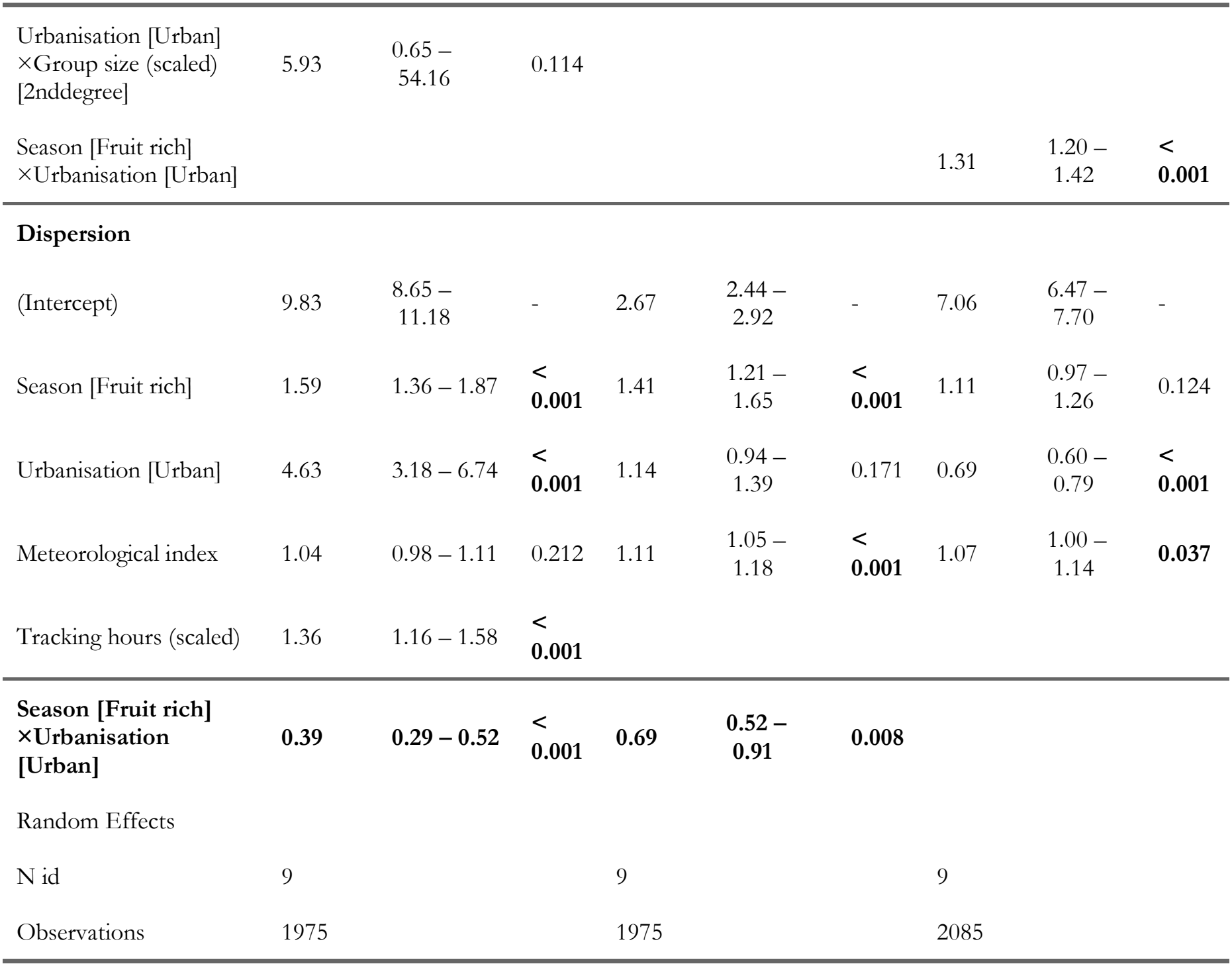
Models’ summary table of daily metrics: daily path length (DPL), between-break distance (BBD) or break duration (BD) | The significant p-values (p < 0.05) are highlighted in bold, while meaningless p-values are indicated by a ‘-’. CI corresponds to the 95% confidence intervals. A random effect on the intercept for the group id was considered (N = number of levels in the random effect).

Finally, urbanisation and season jointly affected the variance in DPL (*χ*^2^ = 38.43, df = 1, p < 0.001). Specifically, the variance increased in the non-urban environment compared with the urbanised environment of 6% in the fruit-rich season, and of 18% in the fruit-poor season (Table 3 and Figure 3 and Figure S9).

#### Between-Break Distance (BBD)

Urbanisation and season (*χ*^2^ = 0.06, df = 1, p = 0.81) did not jointly affect the mean BBD (Table 3 and Figure 3). Rather, seasonal affected mean BBD independently (LRT = 24.13, df = 1, p < 0.001, Table 3, Figures 3 and Figure S9). Specifically, BBD increased in the fruit-poor season of 30 m (CI_95%_ = [17, 43], which represents an increase of 13% (CI_95%_ = [8, 17]) (Table 3 and Figure 3). By contrast, when all other covariates’ effects were averaged, urbanisation led to a decrease of 36% (CI_95%_ = [13, 52]) of BBD. Additionally, BBD reached a minimum for intermediate group sizes (Table 3, Figures 4 and Figure S9), and this pattern was unchanged by urbanisation (*χ*^2^ = 0.24, df = 2, p = 0.887).

Finally, urbanisation and season jointly affected BBD variance (*χ*^2^ = 6.96, df = 1, p = 0.008). Specifically, the variance in BBD increased in the non-urban environment compared with the urbanised environment of 4% in the fruit-poor season, while there was a marginal decrease of 6% in the fruit-rich season (Table 3 and Figure 3 and Figure S9).

#### Break Duration (BD)

Urbanisation and season (*χ*^2^ = 36.03, df = 1, p < 0.001) jointly affected mean BD (Table 3 and Figure 3). More precisely, BD decreased in the urbanised environment compared with non-urban environments, and even more so in the fruit-poor season. When all other covariate effects are averaged, BD decreased by 32 min (CI_95%_ = [19, 44]), representing a decrease of 38% (CI_95%_ = [24, 49]) in the fruit-poor season, while this was of 13 min (CI_95%_ = [2, 25]) in the fruit-rich season, which represents a decrease of 19% (CI_95%_ = [1, 33]) (Table 3, Figure 3). Similarly to BBD, BD reached a minimum for intermediate group sizes (Table 3, Figures 4 and Figure S9), and this pattern was unchanged by urbanisation (*χ*^2^ = 1.41, df = 2, p = 0.494).

Finally, urbanisation and season did not jointly affect the variance in BD (*χ*^2^ = 0.12, df = 1, p = 0.726). Rather, urbanisation alone affected the variance in BD (z = -5.46, p < 0.001), whereas season did not (z = 1.54, p = 0.124). Specifically, the variance increased by 7% in the non-urban environment compared with the urbanised environment (Table 3, Figures 3 and Figure S9).

## Discussion

Urbanisation affects the distribution of resources in space and time, thereby reshaping the foraging and movement challenges faced by wildlife (Lee and Thornton 2021; Sarkar and Bhadra 2022). Here we used state-of-the-art movement-based analyses to show how urbanisation alters the movement patterns of wild vervet monkeys. Additionally, we fine-tuned a fast-computing approach to identify the travelling routes based on location data (see Supplementary Material, Validating route network identification procedure, Simulation Approach). Movement patterns differed both in the long-term (over weeks) and in the short-term (within a day). Compared to conspecifics living in non-urban savanna forests, and accounting for other environmental difference (see Environmental covariates: Temperature, rainfall and NDVI patterns), the home ranges of urban vervet monkey groups were 66% smaller and the associated route networks were 49% less dense and 65% less heterogeneous. This means that vervet monkeys living in urbanised environments ranged in smaller areas and used fewer travelling routes than vervet monkeys living in non-urban conditions. Short-term metrics (Daily Path Length, Between-Break Distance and Break Duration) were also affected by urbanisation both in terms of mean and variance, with a reduction of both in the urbanised environment.

### Urbanisation affected long-term space use of urban vervet monkeys

As a general trend, home range size decreases with urbanisation in the majority of terrestrial vertebrates (O’Donnell and delBarco-Trillo 2020). We demonstrated that this pattern also holds for vervet monkeys, even though the urbanised environment included here also contained large vegetation areas. Compared to the non-urban environments, urban vervet monkeys exhibited more restricted space use, used fewer routes and used them more equally. Routes generally serve to monitor the environment, whether for food (Guinea et al. 2019; Watkins et al. 2022) or territorial defence/marking (Bojarska et al. 2020). This suggests that vervet monkeys in urbanised environments may engage less in one, or both, of these activities, or that a thorough monitoring may require less routes, allowing for increased space-use restriction. Overall, the observed space-use restriction may stem from two factors.

First, habitat fragmentation and numerous human-made obstacles hindering movement have been linked to a general decrease in the overall movement of terrestrial mammals (Tucker et al. 2018). However, vervet monkeys appear to be less affected by human-made infrastructures due to their semi-arboreal lifestyle. For example, although a fence surrounds Simbithi Eco-Estate, it does not prevent one of the studied urban groups from regularly ranging in a nearby forest outside the estate to forage and sleep. On the contrary, these infrastructures (e.g., fences, roofs, buildings, etc.) may facilitate locomotion by bridging otherwise non-walkable areas, and may further aid navigation by providing salient landmarks or obvious visual paths and heightened rooftop viewpoints where monkeys can monitor their environment. Primates indeed mostly rely on panoramic-view recognition (Trapanese, Meunier, and Masi 2019), for which such landmarks are key.

Second, the observed reduction in ranging and route use by the monkeys living in the urbanised environment can likely be explained by alterations in the spatiotemporal distribution of food (Patterson, Kalle, and Downs 2019). Indeed, home ranges are expected to decrease when food abundance and predictability increase, as animals may need to explore less (Mezzini et al. 2025). Urban areas can offer highly calorific new food sources, for example through human-provided resources and introduced plant species, which are mostly stable over time. As the vervet monkeys at this study site exploit food of anthropogenic origin (Felsch et al. 2026), this may explain the observed space-use difference. However, predictability of (non-human) food source may depend on additional climatic drivers. In this regard, the study sites are not subject to exactly the same ecological (and hence foraging) conditions. The semi-urban site, located near the coast, offers milder conditions (see Supplementary Material, Environmental covariates: Temperature, rainfall and NDVI patterns). We accounted for these ecological differences both when defining seasons and, overall, in the statistical models, by considering the daily meteorological index as a covariate. However, this index only indirectly reflects food availability and ecological challenges, and there is no certainty that it is a quantitatively reliable predictor of these factors.

### Urbanisation affected the variability and average in short-term space use of urban vervets

Although long-term space-use metrics showed a drastic reduction when comparing vervet monkey movement from non-urban and urbanised environments, this difference was more nuanced in short-term metrics.

Consistent with the more challenging conditions in the fruit-poor season (as observed in other species, e.g., gorillas Robira, Benhamou, Fuh, et al. 2023), short-term movement indicated a higher foraging effort in the fruit-poor season compared with the fruit-rich season. Both daily path length and between-break distances were reduced in the fruit-rich season, validating that resources should be less scattered, hence easier to find. Accordingly, between-break distance was reduced in the urbanised environment, aligning coherently with a resource-richer environment. By contrast, DPL slightly increased in the urbanised environment, a pattern that appears at odds with the overall range reduction observed on the long-term. A similar paradoxical outcome has been reported in another generalist species, the wild boar (*Sus scrofa*), for which home range sizes decreased from non-urban to urban environments, while distances travelled daily increased (Podgórski et al. 2013). This may be due to monkeys being disturbed more often by human presence or activities, hence displaced, in the urbanised environment. This aligns with the observation of a reduction in their average break duration.

We further observed a decrease in the daily variability of short-term movement metrics, with extreme short-term values being overall rarer in the urbanised environment. On the one hand, the urbanised environment offers many anthropogenic food (either human food, or abundant indigenous planted fruit trees), which may serve as fallback resources when no other “natural” food can be found (Thatcher, Downs, and Koyama 2020; Felsch et al. 2026). This could lead to a significant reduction in foraging investment (Saj, Sicotte, and Paterson 1999; Cancelliere et al. 2018), thereby limiting extremely high values of daily path length or between-break distances. On the other hand, the omnipresence of humans and their pets, who occasionally often exhibit agonistic behaviours (Thatcher, Downs, and Koyama 2019; Robira et al. 2025), can lead to frequent short-scale displacements of individuals and prevent them from resting for prolonged periods at the urban site. This would limit the likelihood of long break durations, compared with non-urban environments, where monkeys can rest relatively undisturbed. This possibility is further supported by the observation that break duration also decreases in the urbanised environment.

### Urbanisation did not affect group size and weakly how it shaped daily movements

Travelling in a group brings new challenges, exacerbating resource consumption and between-individual competition, while imposing coordination requirements (Papageorgiou and Farine 2020). In this context, we observed that urbanisation had little effect on how group size affected movement. Breaks were the longest and most spatially scattered for the smallest and largest group sizes independent of the environment, but the effect was very noisy (Figure 4). Group size only influenced the way it affected daily path length which was either smallest (urban) or largest (non-urban) at intermediate group sizes, although the magnitude of the effect was low (Figure 4), making it difficult to discuss the existence of an optimal group size, possibly different between environments. Such an optimal size related to movement has been reported repeatedly for other species (Papageorgiou and Farine 2020; Grueter et al. 2018; Stevenson and Castellanos 2001; Markham et al. 2015). As urbanisation may affect the social behaviour of individuals (Scheun, Greeff, and Nowack 2019), ampler movement differences may be revealed by further considering group composition (Farine, Montiglio, and Spiegel 2015). While group composition was not considered in the present analyses (group size only included foraging-independent individuals), Robira et al. (2026) showed, for example, that accounting for dependent individuals in group size calculations could alter the relationship between group size and daily travel in western gorillas. Overall, by influencing patch quality, size, and distribution, urbanisation may affect the degree of contest competition and, hence, the level of group coordination, which is consistent with the changes in break duration observed with group size.

## Conclusion

Animals that face drastic environmental changes have two options: leave, or stay and cope by flexibly adjusting to the new conditions. In this study, we evidenced how urbanisation affected *how much*, and *how*, vervet monkeys moved. Specifically, they used less space and travelled lesser distances, had less routes, and movement was overall less variable between days. The compared environments primarily differed in their food spatiotemporal distribution due to urbanisation, thus highlighting that the interplay between movement and food sources may be key in shaping the observed differences in movement patterns between non-urban and urbanised environments. Yet, food is not the only driver of movement. Predation (Laundré, Hernández, and Ripple 2010; Sih et al. 2005), reproductive partner distribution (Jurczyszyn and Zgrabczyńska 2007) or sympatric competitor presence (Gupte, Netz, and Weissing 2023) are, for example, additional factors shaping animals’ space use. All of them can also be affected by urbanisation (Theodorou 2022; Carlon and Dominoni 2023), although likely to a lower extent. In the on-going environmental changes, a thorough understanding of how these multiple layers affect animal movement could thus support efficient conservation and management plans (Allen and Singh 2016).

## Acknowledgements

We are indebted to, and thank, all the students, research assistants, researchers and site managers who are part of the long-term data collection at Simbithi (Urban Vervet Project) and Mawana (Inkawu Vervet Project). We also thank Natacha Bande, for helping with the mapping of water areas at Simbithi, and Emma Chen for delineating the forest area where one group ranges outside the Eco-Estate at Simbithi. We thank Prof. Colleen Downs as our collaborating counterpart at the University of KwaZulu-Natal in South Africa, and we further thank the Simbithi Board and Environmental team for supporting our research activities onsite. Data collection at Simbithi was funded by the KONE Foundation (Finland) grant (to SF), a SNSF SPARK grant (to SF, grant CRSK-3 _220769), and SF’s Academic fellowship funded by UZH FAN (Fonds zur Förderung des Akademischen Nachwuches, Gebauer Stiftung). Data collection at Mawana was supported by the UZH Forschungskredit and Swiss National Science Foundation (SNSF, Sinergia grant CRS133_133040 and grant P300P3_151187). BR was supported by the Dutch Research Council (Veni Fellowship VI.Veni.232.183). SF was supported by a SNSF Ambizione grant (grant PZ00P3_202052). LB and EvdW were supported during the time of the writing of this manuscript by the H2020 European Research Council, Grant/Award Number: 949379.

## Ethics

Data collection at the Mawana site was approved and granted ethical permission by the relevant local authority, Ezemvelo KZN Wildlife, South Africa and the van der Walt family that owns the Mawana Game Reserve where the research is located. Data collection at the Simbithi site was approved by research permit AREC/00005320/2023(00020574) and from the Simbithi Environmental Board.

## CRediT Authorship

BR: Conceptualisation; Methodology; Software; Formal Analysis; Data Curation; Visualisation; Writing - Original Draft; Writing - Review and Editing. SM: Investigation; Writing - Review and Editing. LB: Data Curation; Writing - Review and Editing. EvdW: Resources; Project administration; Funding acquisition; Writing - Review and Editing. EW: Validation; Investigation; Data Curation; Resources; Project administration; Funding acquisition; Writing - Review and Editing. SF: Resources; Project administration; Funding acquisition; Writing - Review and Editing.

