## Supplementary Material for "Urbanisation reshapes vervet monkey space use"

**Journal**

**[Added after acceptance]**

**Authors**
Benjamin Robira, Stéphanie Mercie, Loïc Brun, Erica van de Waal, Erik Willems, Sofia Forss

### Sampling effort

Figure S1 presents the overview of the sampling effort for each group at each study site.

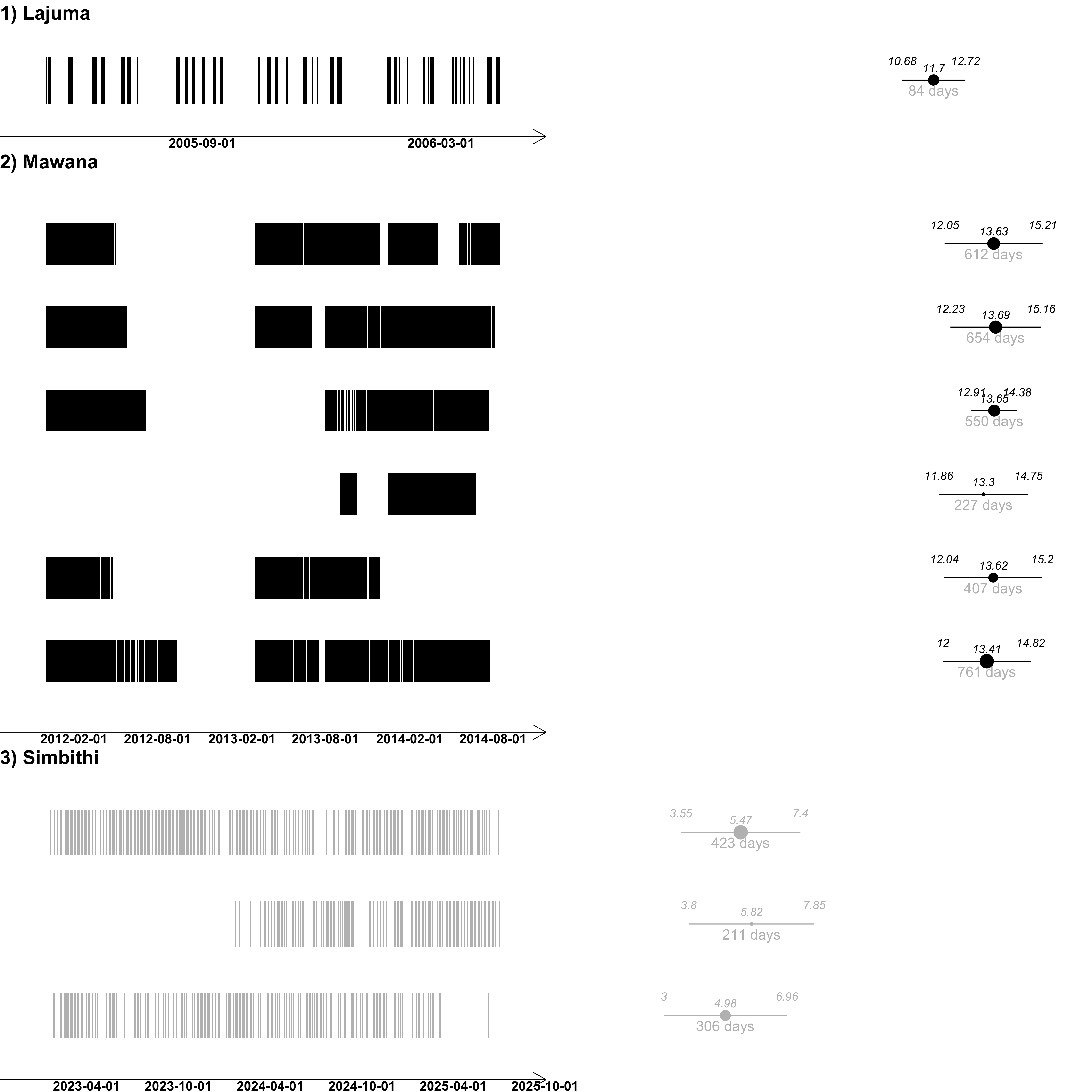

Figure 1: Study site sampling effort | the timeline of tracking days is evidenced by the vertical dashes. Below is plotted the average tracking hours per day for each group with the associated standard deviation. The total number of tracking days is printed below.

### Data processing

#### Environmental covariates: Temperature, rainfall and NDVI patterns

We retrieved the maximum daily temperature and daily rainfall patterns from weather data from the Open Meteo database with the *openmeteo* package (Pisel 2023). To further illustrate the ecological resemblance of the study sites, we furthermore retrieved NDVI data from the SpatioTemporal Asset Catalog using the *rsi* package (Mahoney, n.d.) (Sentinel2 and 1 data, Landset 7 and 8 data) and from the MODIS database using the *MODISTools* package (Hufkens 2023) to compute the monthly mean NDVI and the coefficient of variation (ratio between the variance and the mean; depicting the environmental heterogeneity) on the bounded box encompassing all data from the three sites separately. Whenever possible, we ensured that clouds detected in Sentinel data (2 and 1) did not cover more than 25% of the area; at Simbithi. Monthly variations (restricted to the study period) are illustrated in Figure S2.

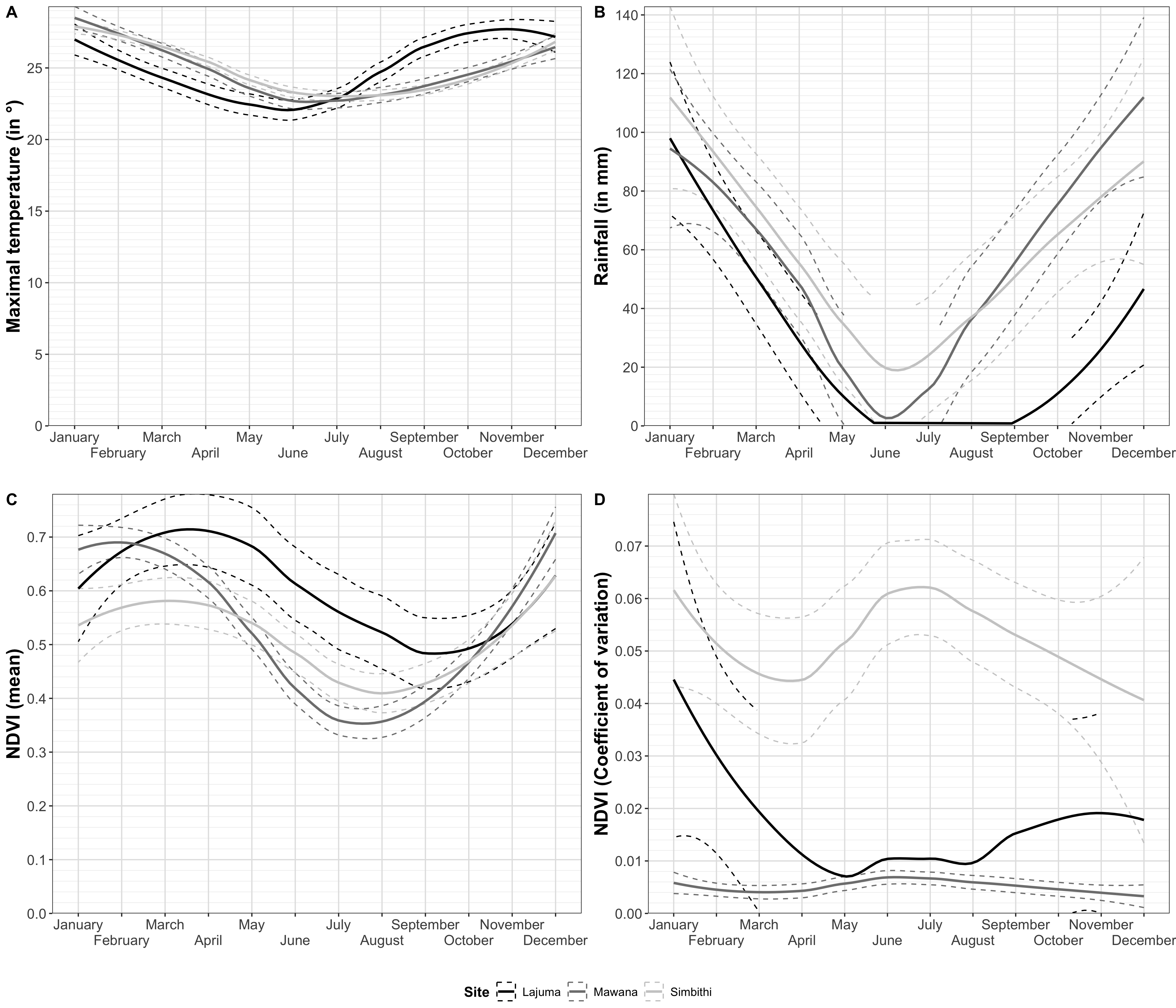

Figure 2: Average daily temperature (A), daily rainfall (B), mean bi-weekly NDVI (C) and bi-weekly NDVI heterogeneity (D) trends at the three study sites | The mean smoothed trend (i.e., loess computation, ‘geom_smooth’ function of the ggplot2 package (Wickham 2016) is represented by the plain line. The associated 95% confidence interval is shown by the dashed lines. Lajuma is in black, Mawana in dark grey, Simbithi in light grey.

Based on both temperature and rainfall, we could define the seasonality of fruit availability (fruit-rich or fruit-poor seasons) based on a meteorological index anomaly. The meteorological index was a composite measure of temperature and rainfall, as both should reflect fruit availability in the short term (Tutin and Fernandez 1993; Dunham et al. 2018). Figure S3 illustrates the distribution of the meteorological index within season for each site (A), and across a yearly span (B).

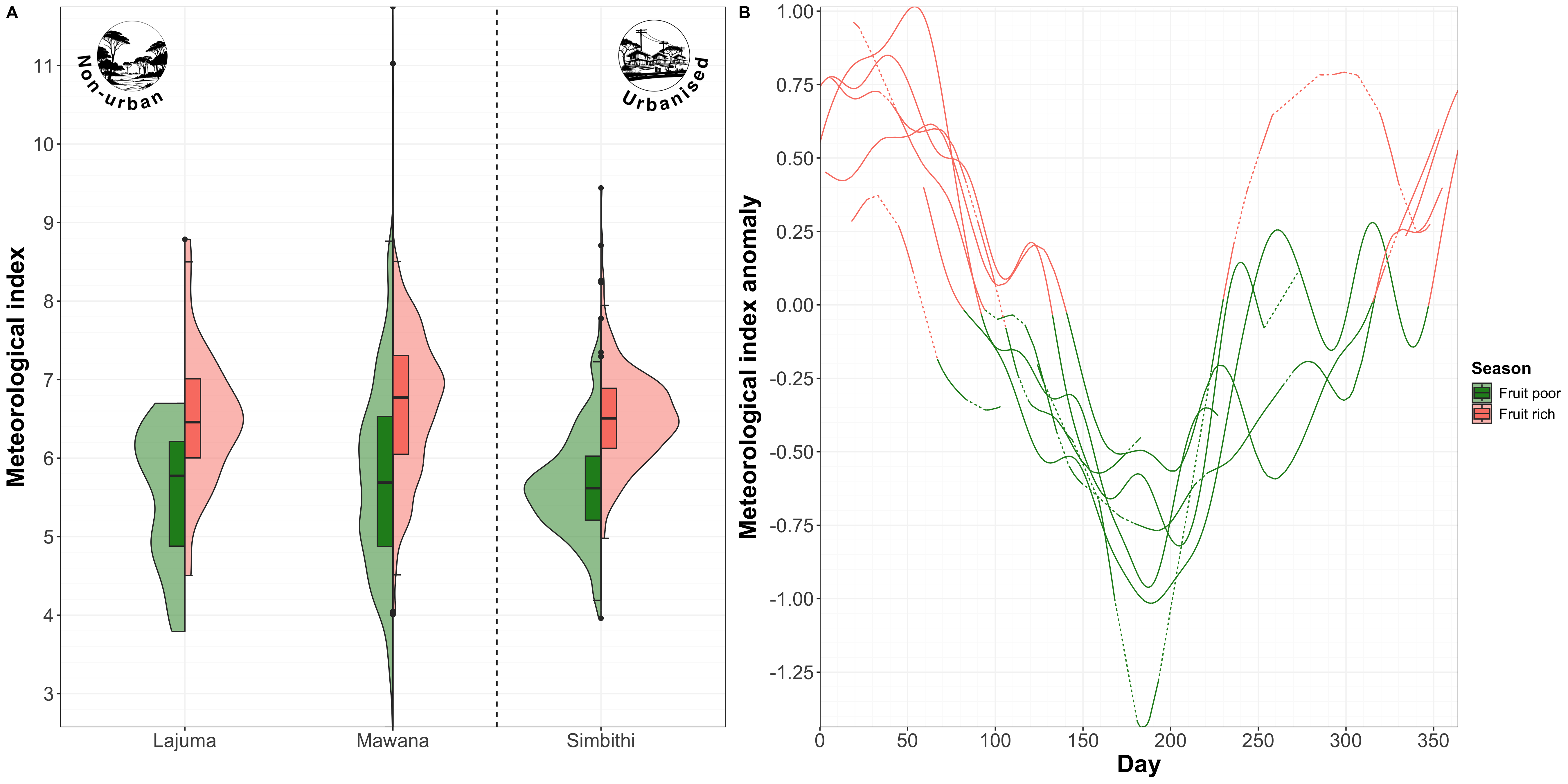

Figure 3: Meteorological index within season and site or its anomaly across the year | (A) Violin and boxplot indicating the first and third quartile, the median, as well as outliers defined as values ranging outside the Tukey fences. (B) Each line corresponds to a study site and year. Recorded observations (matching with behavioural observations) distant of more than 5 days are linked by dots. For all, the fruit-rich (light orange) vs fruit-poor (dark green) periods were estimated based on the daily meteorological anomaly with respect to the yearly average at the site (see Main text).

#### Data cleaning

For each dataset, we performed a minimal cleanup consisting of (1) removing aberrant locations (i.e., at a latitude/longitude difference of more than 0.1° from the previous one), (2) time duplicates (by successively adding 1 second to each duplicate), (3) linearly rediscretising the monkey track at a continuous interval of 30 minutes (to match the lower resolution we had between datasets) provided that two locations were not distant of more than 60 minutes, and (4) keeping only tracking days for which the monkeys travelled at least 40 meters. In addition, we faced several other challenges with Simbithi data.

  Tracking primates can present several challenges: Primates may be difficult to find every day, they may be lost and out-of-sight at some times, or it is just impossible to follow them rigorously due to environmental constraints. The latter has become an even more challenging task in an urban setting, where moving everywhere the primates do is not permitted and/or possible (e.g., roofs of private houses, etc.). Since we this bias was considerably more in the urbanised environment (Simbithi) than in non-urban ones, we proceeded in two steps to reduce it. First, at Simbithi site, the GPS device continuously records the observer’s track (instead of being collected from a device attached to the monkey), therefore leading to locations that are not actually associated with monkeys. Indeed, to respect the privacy of residents living within the estate, it was sometimes impossible to track monkeys in certain restricted areas (e.g., some private gardens) and/or at certain times (e.g., before 8 am and after 5 pm for all private gardens). For this reason, we excluded GPS-recorded areas in a 25-m buffer around houses where the gardens were always inaccessible (and for which the recorded GPS did not reflect monkey tracks). In addition, urban construction, the local topography and vegetation make it sometimes physically impossible to be in close proximity to the monkeys. Therefore, we secondly updated the data collection protocol in August 2024 so that the GPS track better reflected the monkeys’ path. Specifically, we flagged GPS locations associated with events where the monkeys could be ‘seen’ but not at close range (i.e., they were more than 20 metres away from the researcher holding the GPS device in open areas, or they could no longer be heard/seen in closed dense habitats). These false locations were discarded after August 2024. Using these ‘erroneous’ GPS locations, and knowing the pysical permanent barriers, we then traced back *likely* erroneous locations before August 2024 to avoid throwing away all this data and significantly affecting our sample size. Specifically, we first defined the spatial areas of tracking challenge as the 95% utilisation distribution estimated on these erroneous locations. This spatial distribution took the form of a spatially explicit grid (i.e., a raster). For each cell of this grid, we could then estimate the probability that a location was *actually* erroneous, based on the records after August 2024 (i.e., by considering the proportion of GPS records in each grid cell associated with tracking problems). Finally, we considered any location prior to August 2024 to be erroneous if it fell within a grid cell for which the probability of being erroneous was greater than or equal to 0.5. Last, Simbithi site also contains several large water areas that are part of the monkeys’ range but obviously inaccessible. We removed any GPS location that fell within these areas (mapped using the Google Earth Engine, Gorelick et al. 2017). We also removed the water areas for further calculations (e.g., from home range size).

#### Home range and route network estimation

**Stationarity in space use**. To identify periods of stationary space use (i.e., the groups range within the same area over consecutive days, the home range), we relied on Lavielle’s segmentation expanded to bivariate time series (Patin et al. 2020). In short, this method allows for the optimal clustering of multivariate time series in piecewise stationary phases, based on the sole assumption of a minimum phase duration (which we set to 30 days), such that the final phases differ in the mean and/or variance of at least one of the variables of focus (Patin et al. 2020). This long minimum phase was chosen in order to account for potential major time gaps (see Figure S1; at Lajuma site, for example, monkey tracking only occurred seven days a month). To speed up the calculations, we subsampled each daily track into three locations (those closest to 9 am, 12 noon, 15 pm). Of course, we were faced with incomplete tracks within days and between days (Figure S1). Therefore, the segmented time series do not necessarily reflect a continuous time series with constant steps. This implies a possible inaccurate estimation of the spatial autocorrelation and, thus, an underestimation of the ‘lifetime’ of the home range, as well as a possible erroneous estimation of shift/expansion/shrinkage of home range occurrence. This is why (1) we did not focus on home range dynamics differences between urbanisation levels, and (2) we considered the home range lifetime as a control predictor in our analyses (see Movement data analysis).

**Home range estimation** The home range corresponded to the 95% of the spatial utilisation distribution estimated with movement-based kernels. Specifically, we accounted for movement by assuming Brownian bridges between successive relocations (“BRB” function of the *adehabitatHR* package, Calenge 2024). Movement was only considered if (1) relocations were separated by at least 20 metres (as this filters out GPS noise in the case of static behaviour), but (2) did not exceed 60 minutes. We set the smoothing parameter ($h_{min}$) to 20 metres and the resolution of the raster (i.e., the spatial grid on which the kernel estimation is applied to) to 20 meters, while the diffusion coefficient associated with the modelled Brownian bridges was estimated from the data using the “BRB.D” function of the *adehabitatHR* package (Calenge 2024). Table S1 presents a summary of the metrics measured on these home ranges for each group.

Table 1: Summary of home-range associated calculations | Home ranges were estimated as the 95% of the utilisation distribution. The core area represented the 50%. Distances between barycenter and Batthacharyya overlaps were estimated between consecutive home ranges.

| **id** | **Number of home ranges** | **Mean life time (days)** | **Sd life time** | **Mean home range size (ha)** | **Sd home range size (ha)** | **Mean core range size (ha)** | **Sd core range size (ha)** | **Mean distance between barycenters (m)** | **Sd distance between barycenters (m)** | **Mean Battacharyya overlap** | **Sd Battacharyya overlap** |
| --- | --- | --- | --- | --- | --- | --- | --- | --- | --- | --- | --- |
| AK (Mawana) | 4 | 241.74 | 172.45 | 166.93 | 81.03 | 30.67 | 20.39 | 713.67 | 265.77 | 0.75 | 0.14 |
| BD (Mawana) | 2 | 362.74 | 409.39 | 127.46 | 7.40 | 22.84 | 3.68 | 298.91 |  | 0.77 |  |
| CR (Mawana) | 3 | 97.57 | 70.11 | 126.69 | 12.59 | 27.49 | 6.38 | 287.12 | 25.63 | 0.80 | 0.07 |
| KB (Mawana) | 1 | 965.25 |  | 123.46 |  | 20.32 |  |  |  |  |  |
| LT (Mawana) | 4 | 173.92 | 83.89 | 118.79 | 8.62 | 29.35 | 0.83 | 271.89 | 0.47 | 0.81 | 0.01 |
| Lajuma group | 1 | 344.25 |  | 73.66 |  | 18.33 |  |  |  |  |  |
| NH (Mawana) | 4 | 247.03 | 219.45 | 110.90 | 44.29 | 18.98 | 8.22 | 78.32 | 38.11 | 0.87 | 0.05 |
| acacia (Simbithi) | 5 | 175.72 | 101.18 | 36.95 | 2.72 | 6.40 | 0.92 | 149.66 | 57.09 | 0.77 | 0.10 |
| pink (Simbithi) | 2 | 333.02 | 101.72 | 52.16 | 3.30 | 15.21 | 0.69 | 86.11 |  | 0.93 |  |
| savanna (Simbithi) | 3 | 297.70 | 197.65 | 25.79 | 6.43 | 8.37 | 2.32 | 171.18 | 26.03 | 0.77 | 0.06 |

**Route network identification** We identified travel routes as density ridges in the 95% utilisation distribution estimated without diffusion, in order to discard inference beyond the true animal range (e.g., being a by-product of the smoothing used to estimate the utilisation distribution). We mapped these ridges by fine-tuning the “ridge” function of the *ctmm* package (Fleming and Calabrese 2025) to make it applicable to Brownian bridge-based outputs. As this estimation is performed on a raster (and not on spatial points), ridge identification requires further processing the output of this function which is, again, a 2-D raster whose intensity somehow reflects the sharpness of the ridge. The higher the value of the cell, the sharper the ridge. So, we first mapped the isopleths at 0.01 (to only eliminate noise) to extract all the ridges in the form of polygons. Secondly, to obtain linear features, we identified the midline of each using the *midlines* package (Patterson 2024). A wrap-up function is available in the ‘Functions.R’ analysis script and is called ‘extractRoutes’. This gave us access to each group home range route network.

#### Home range and route network illustrations

Below we illustrate the home ranges (semi-transparent polygons) and their route networks (the plain lines) for each home range-group of each site.

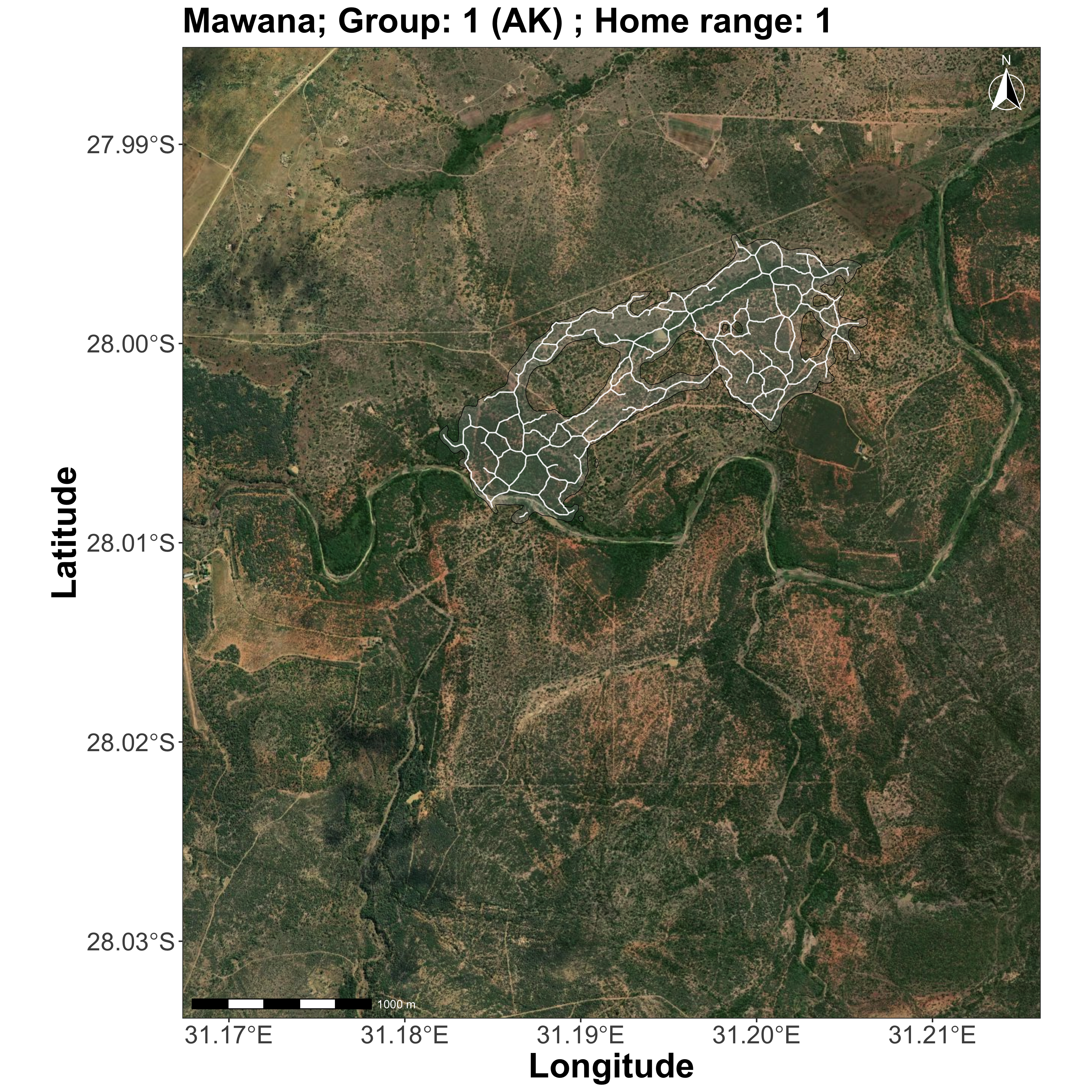

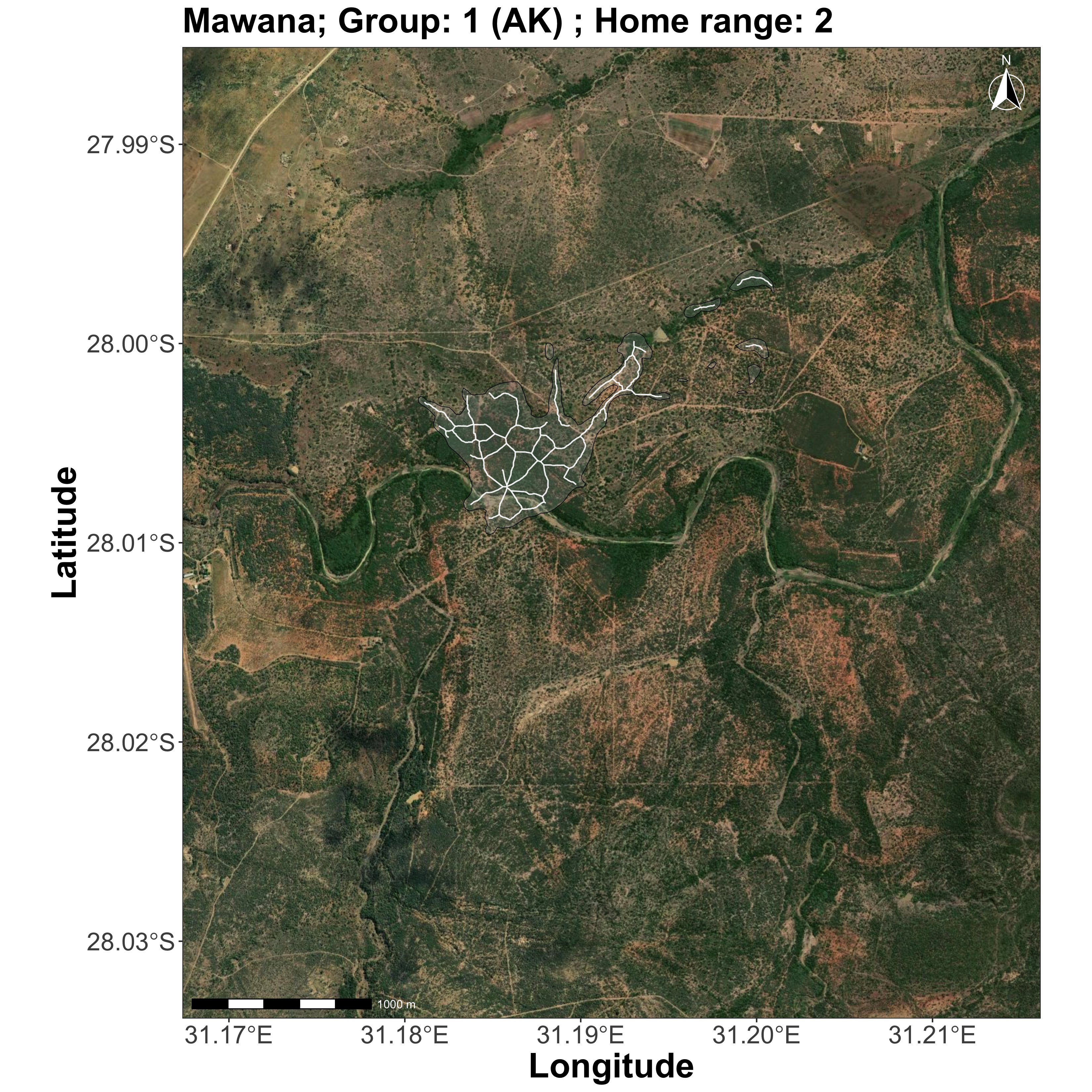

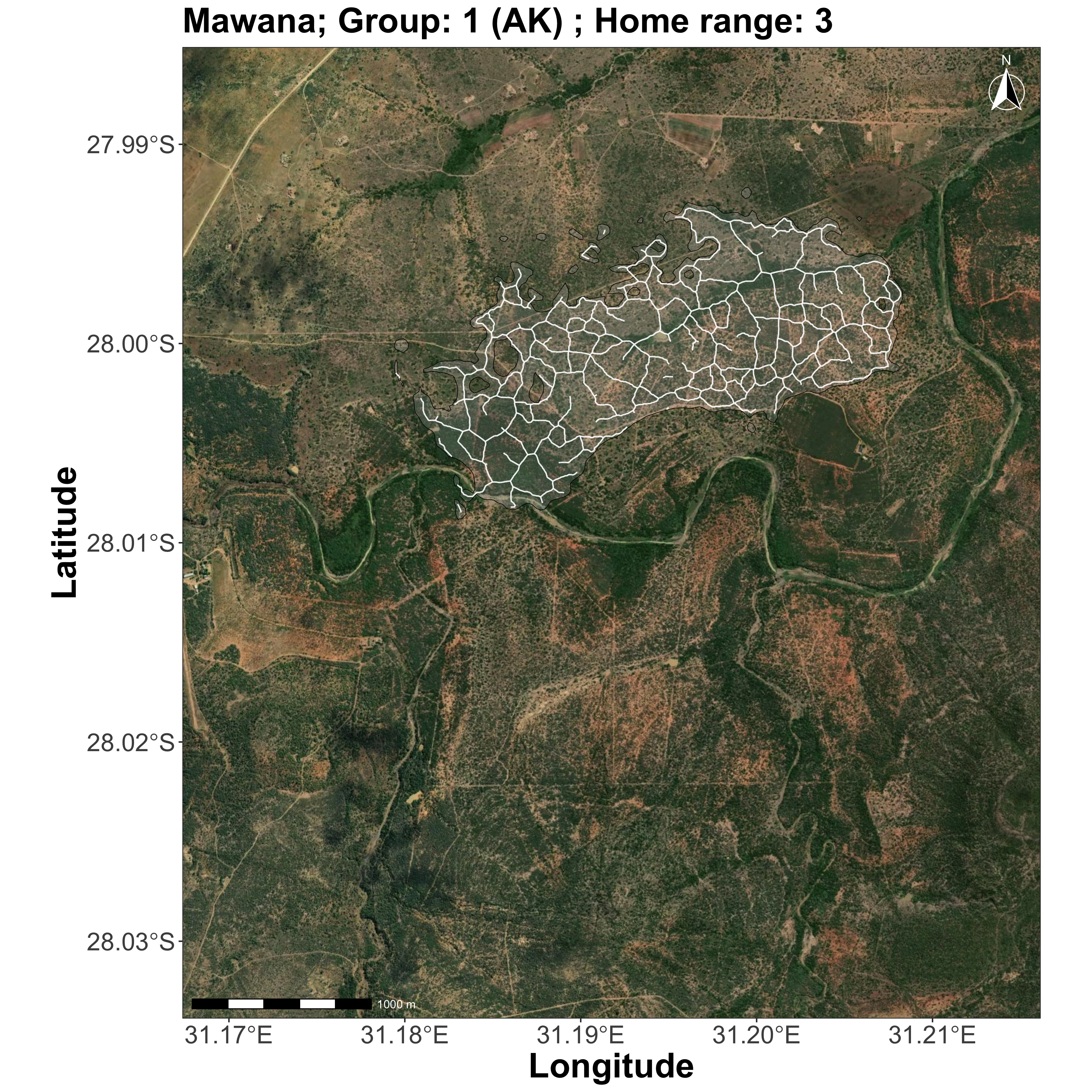

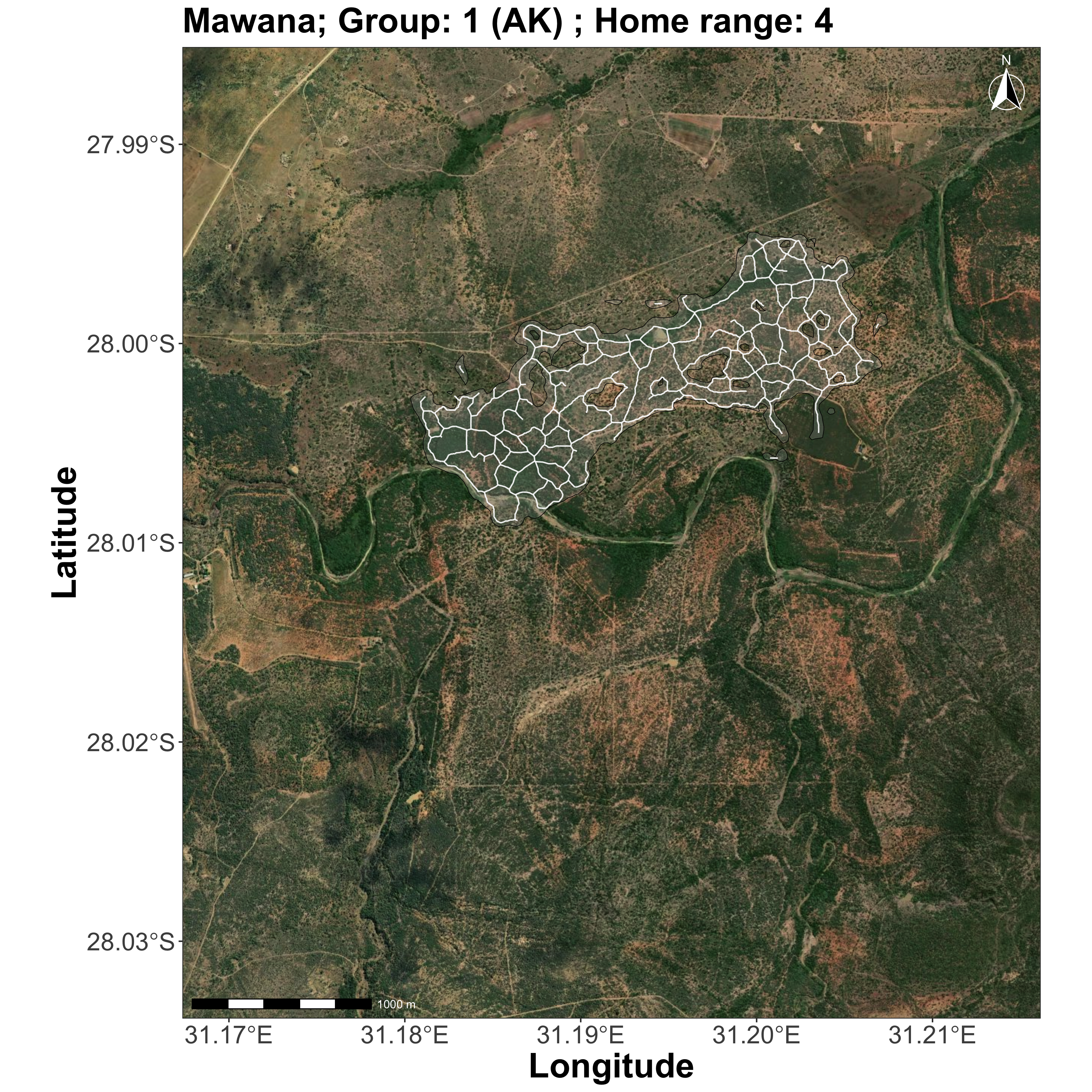

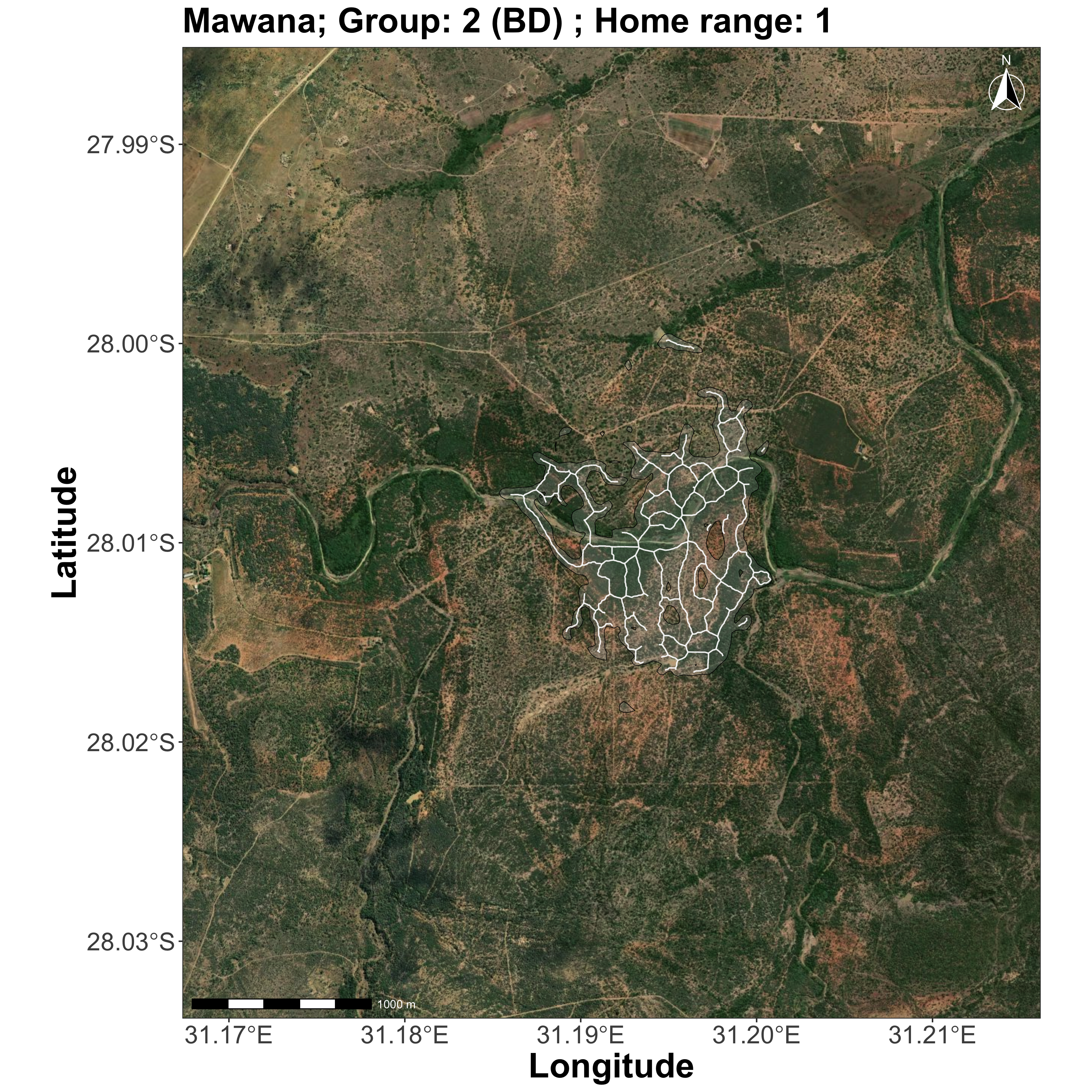

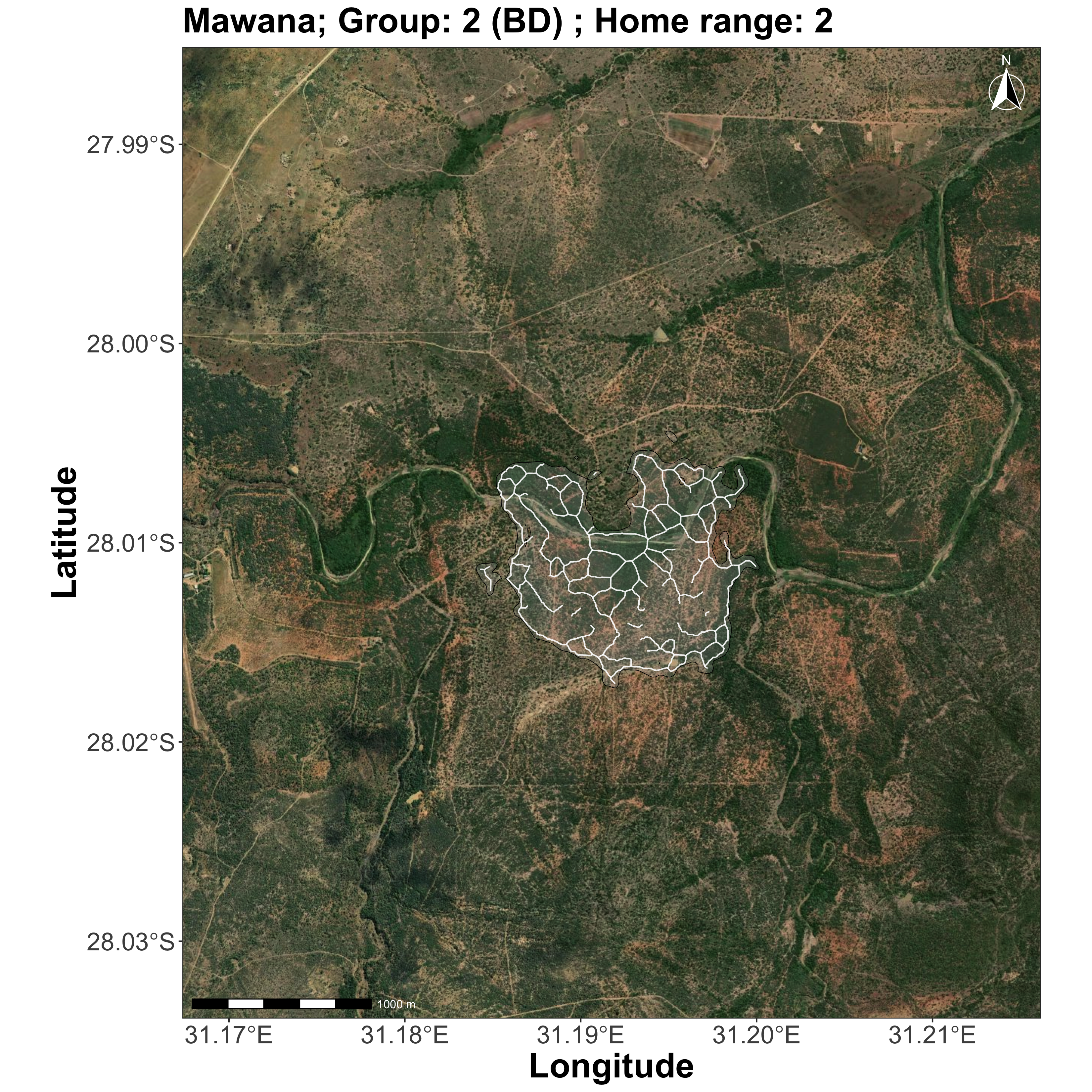

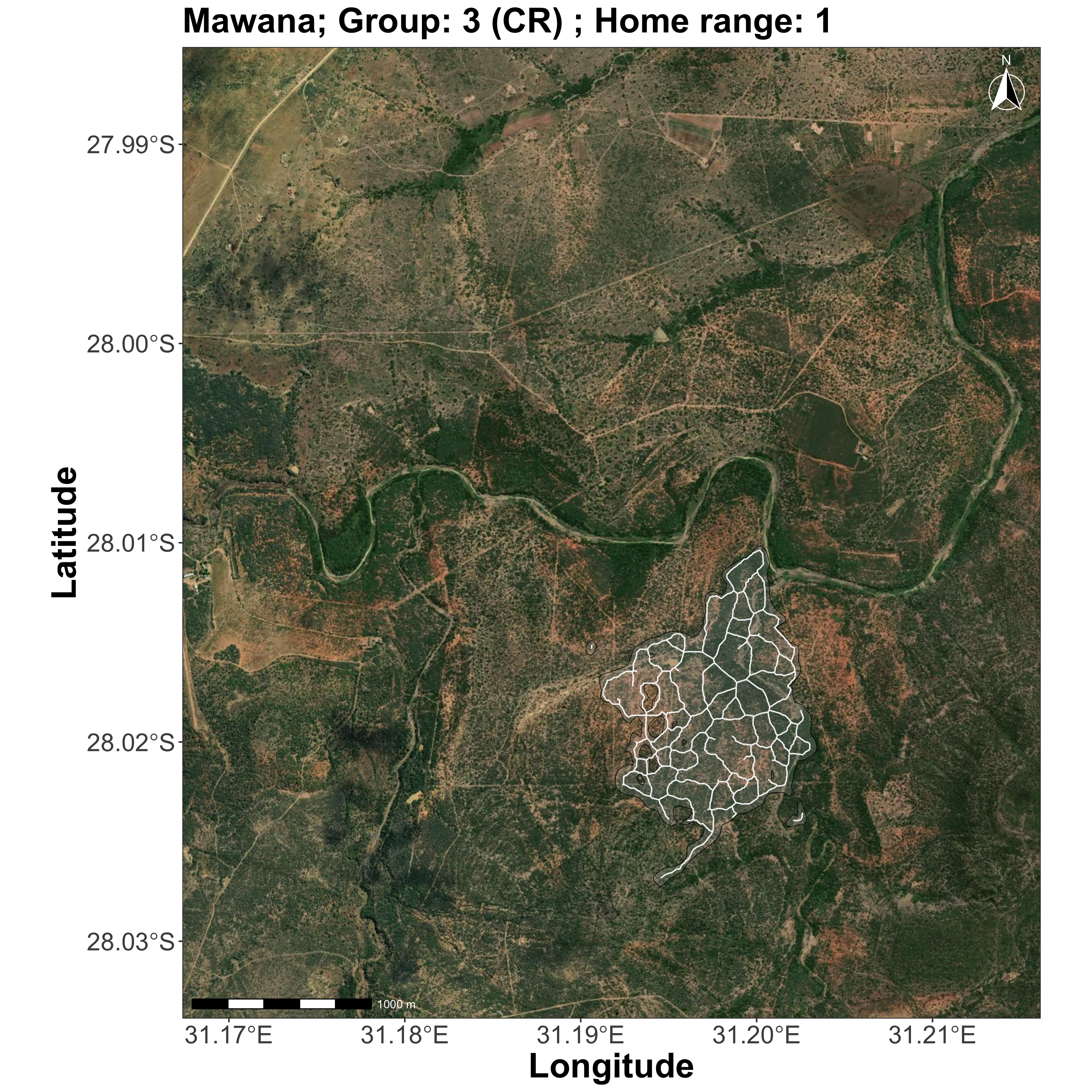

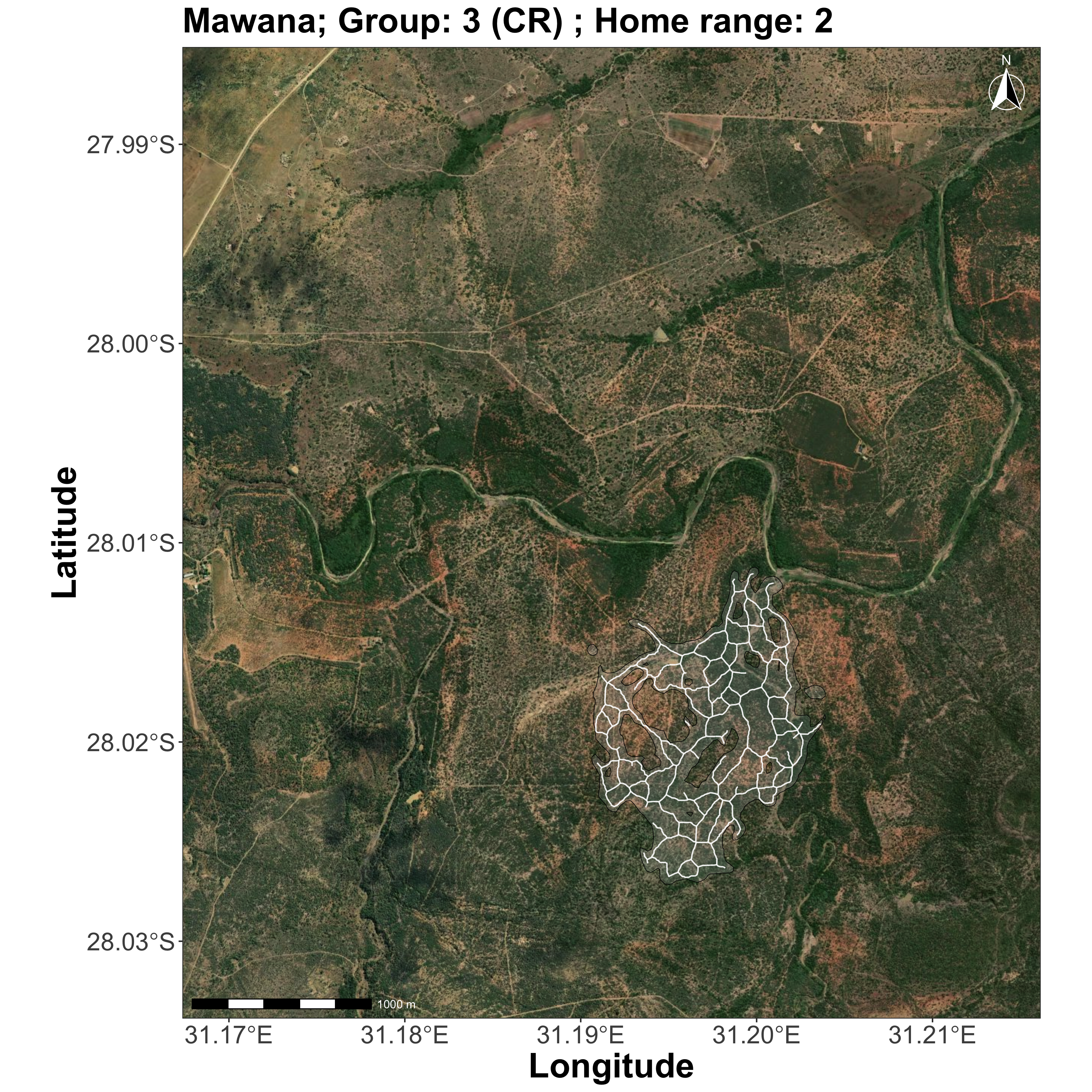

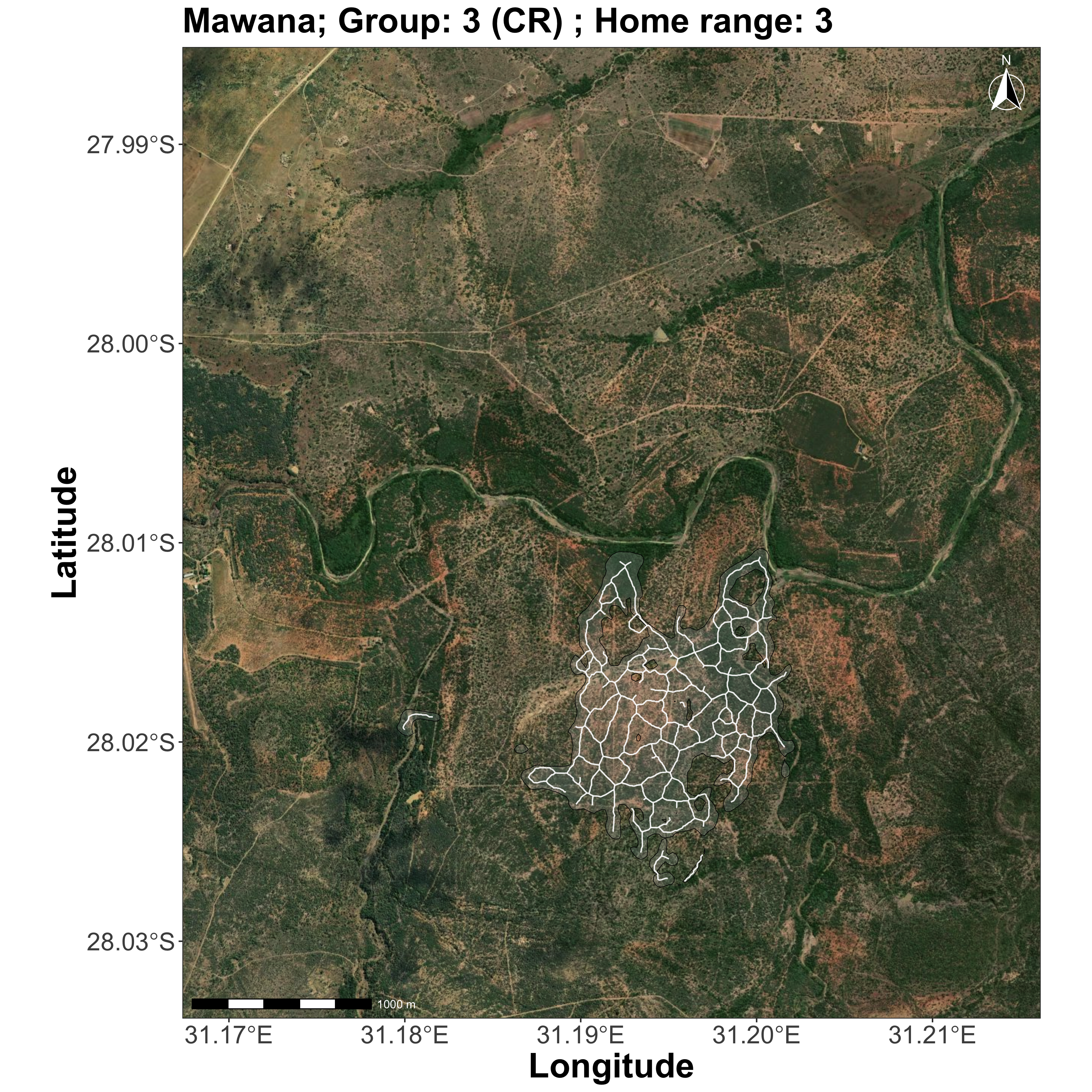

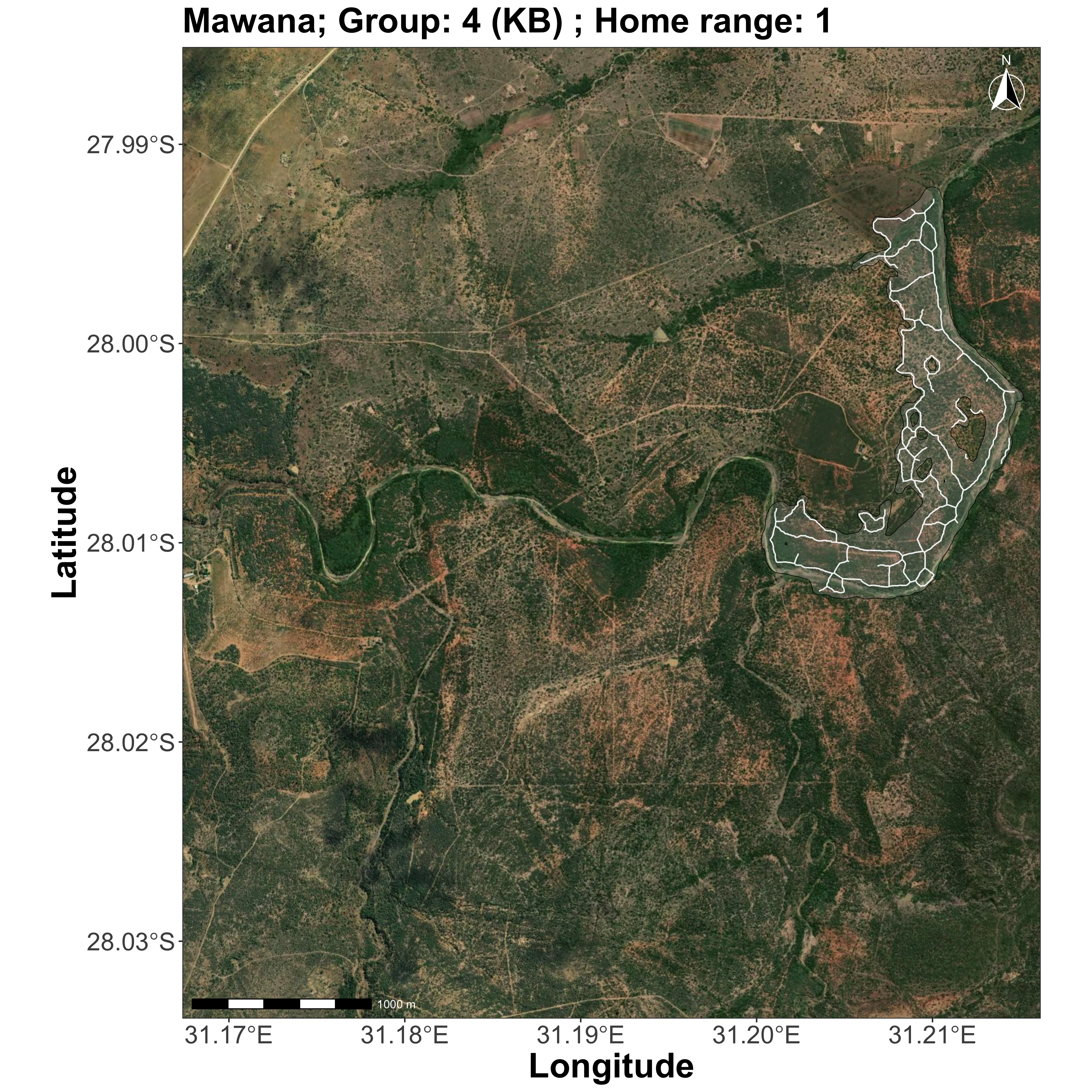

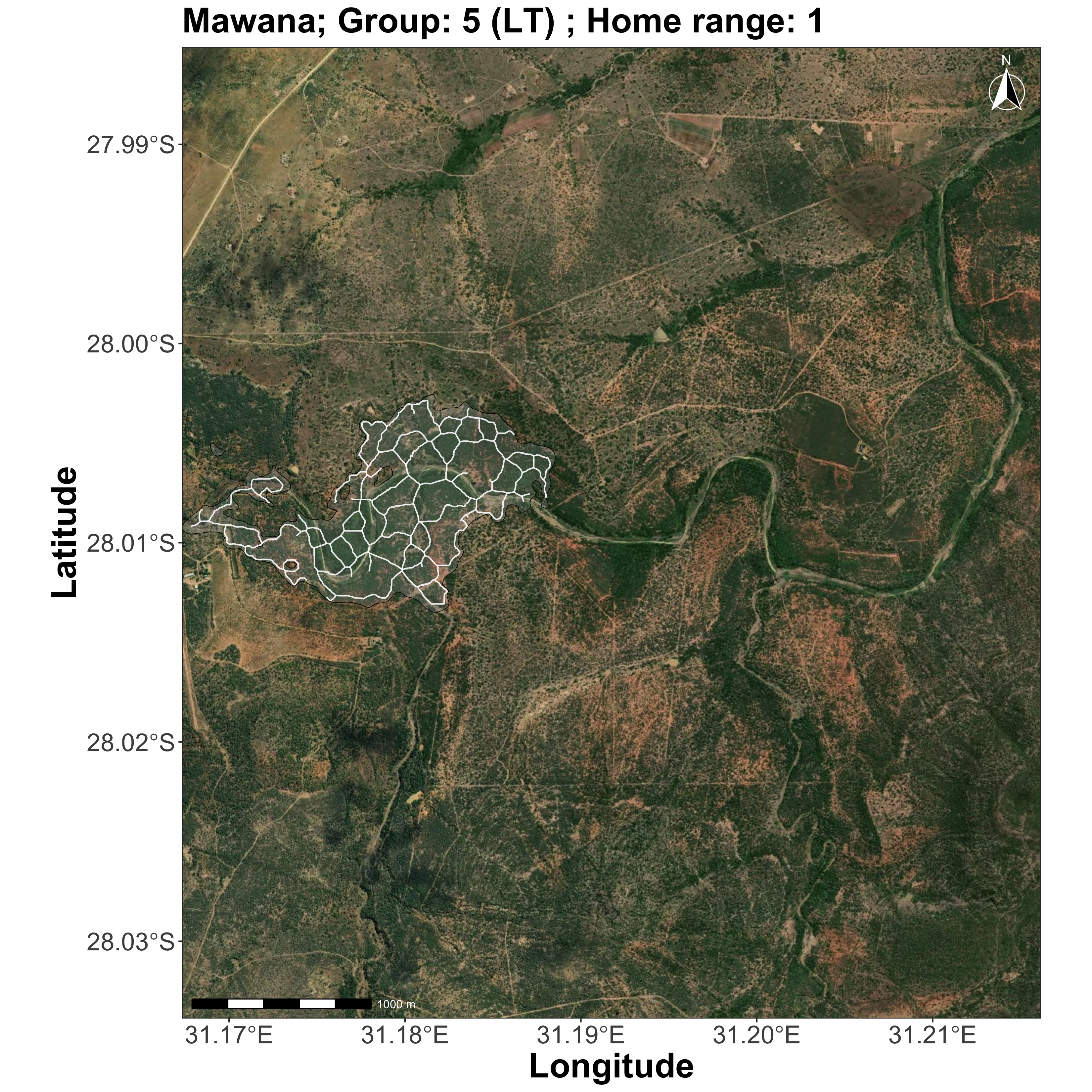

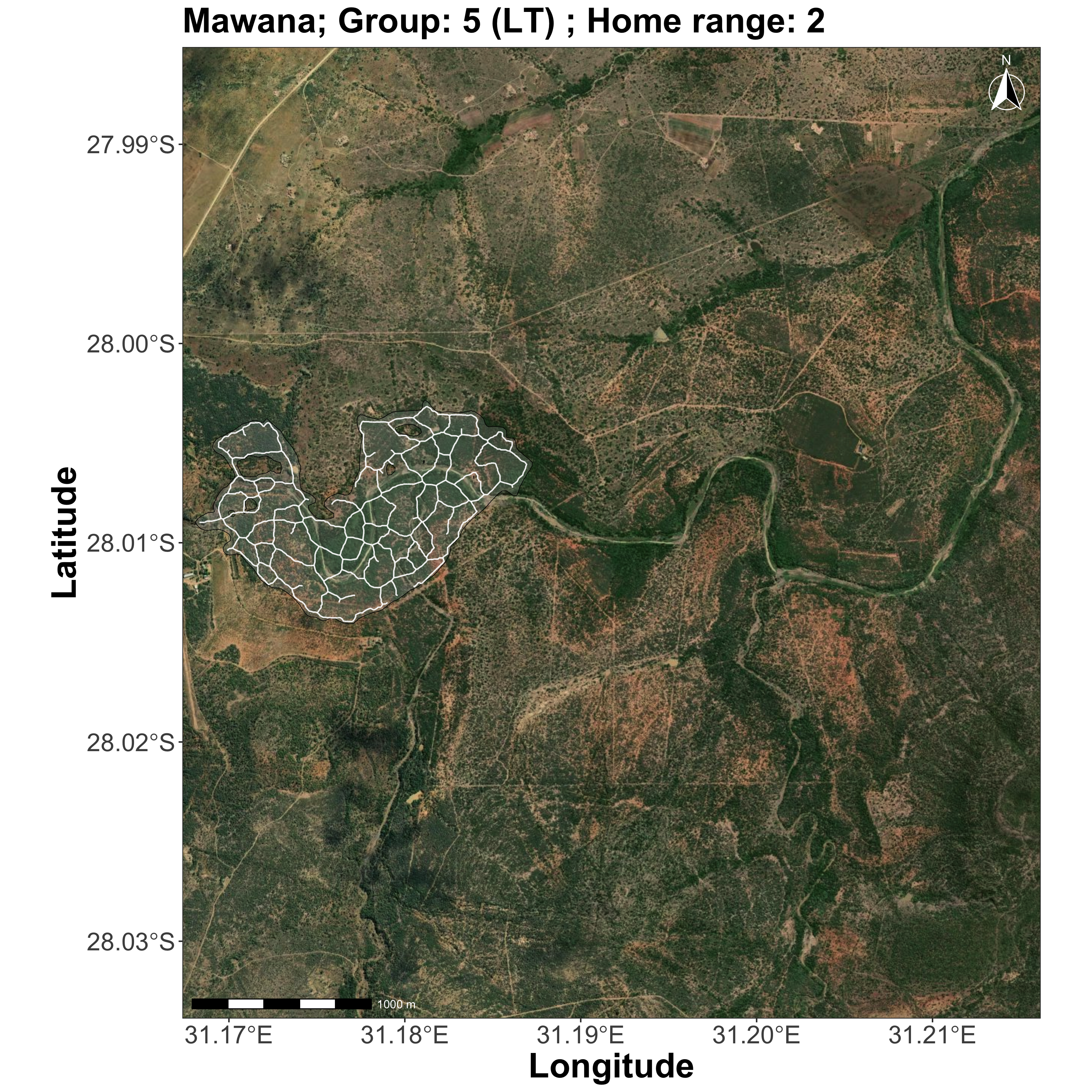

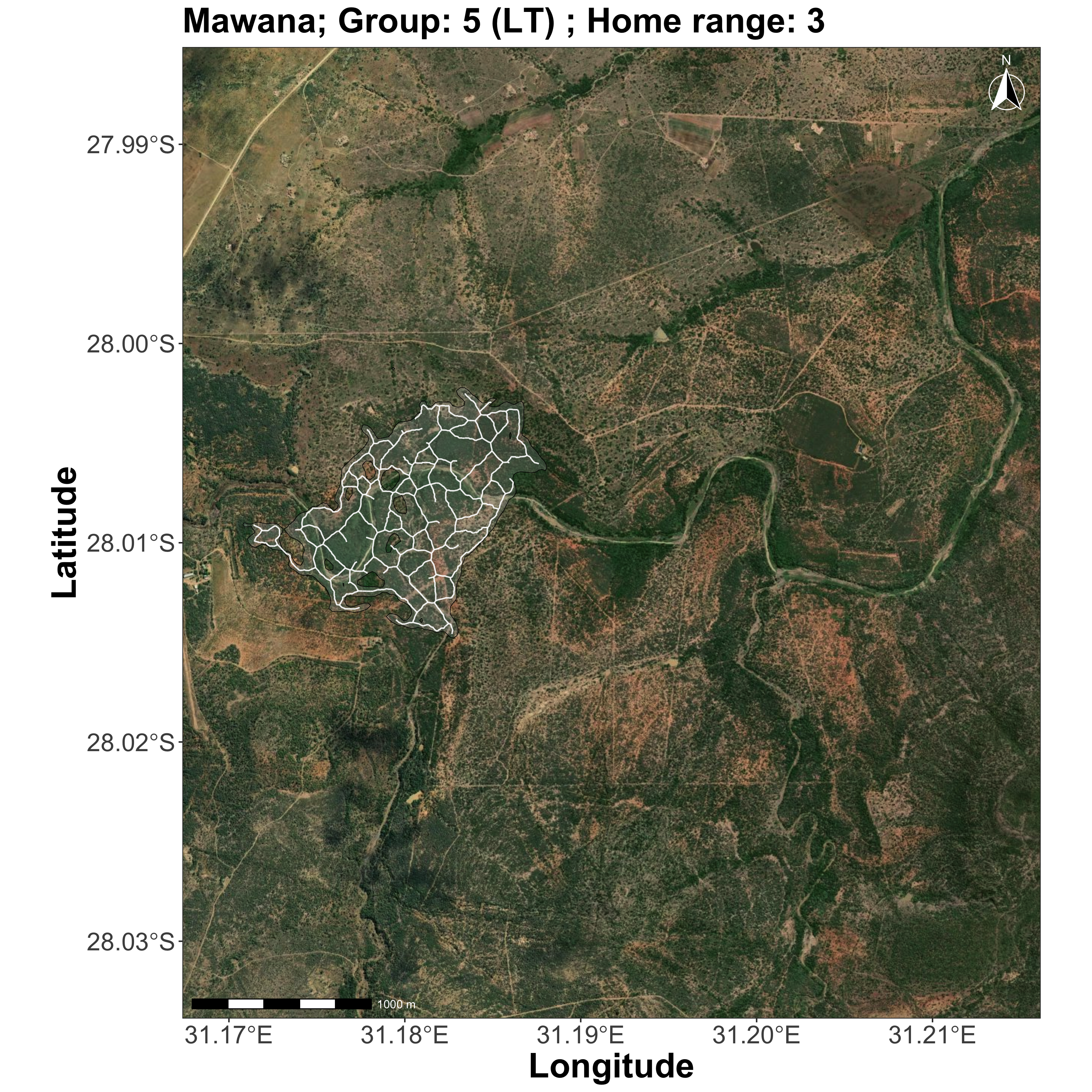

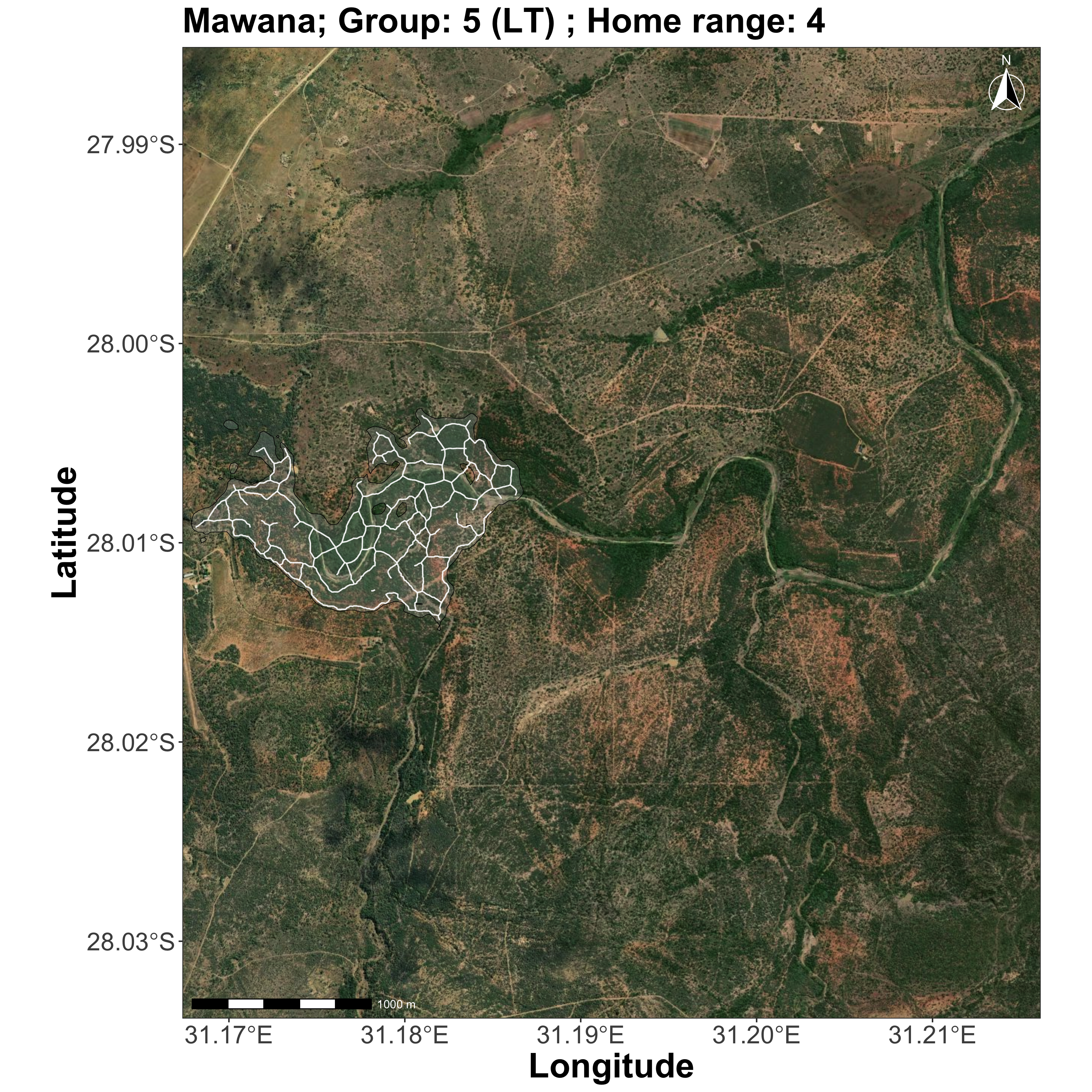

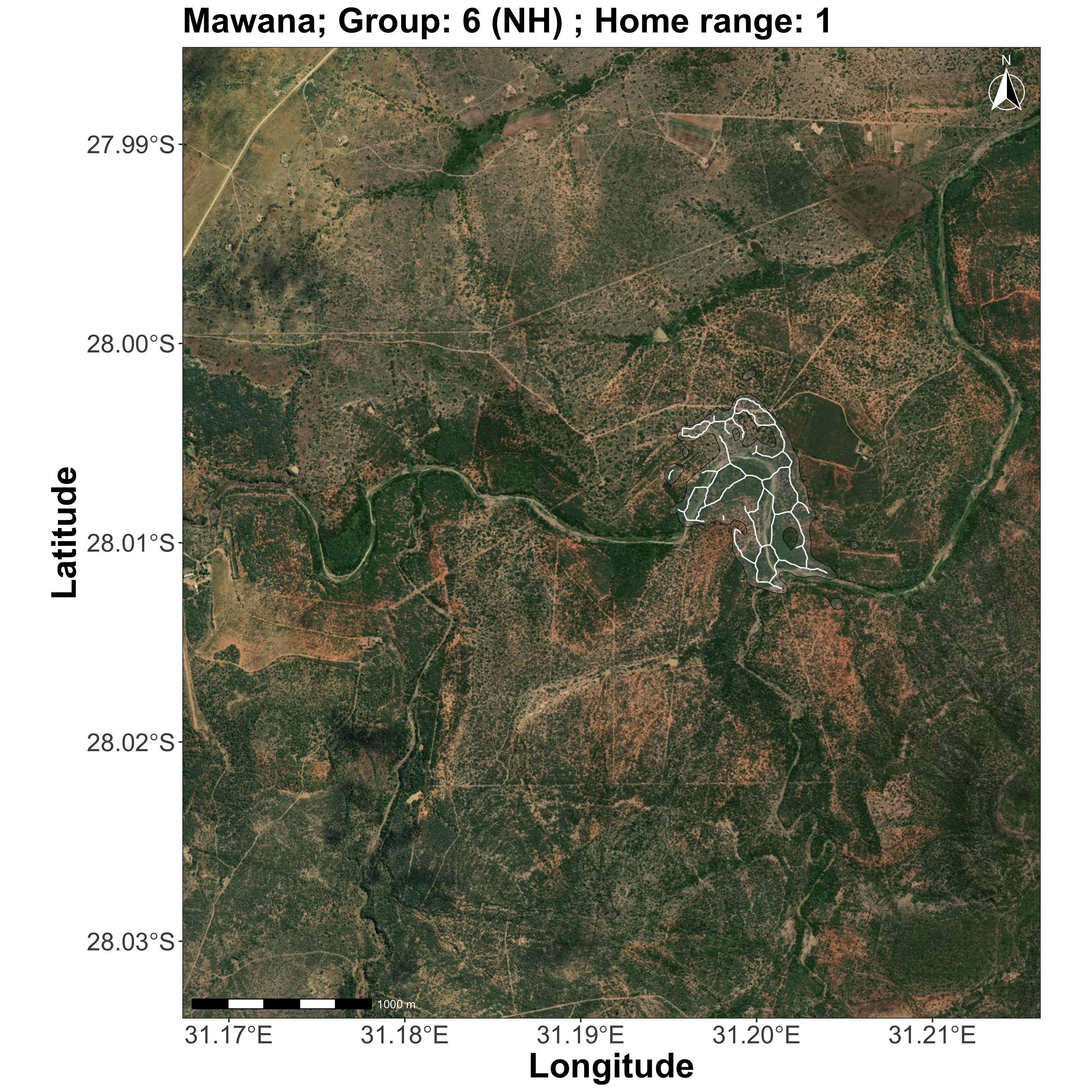

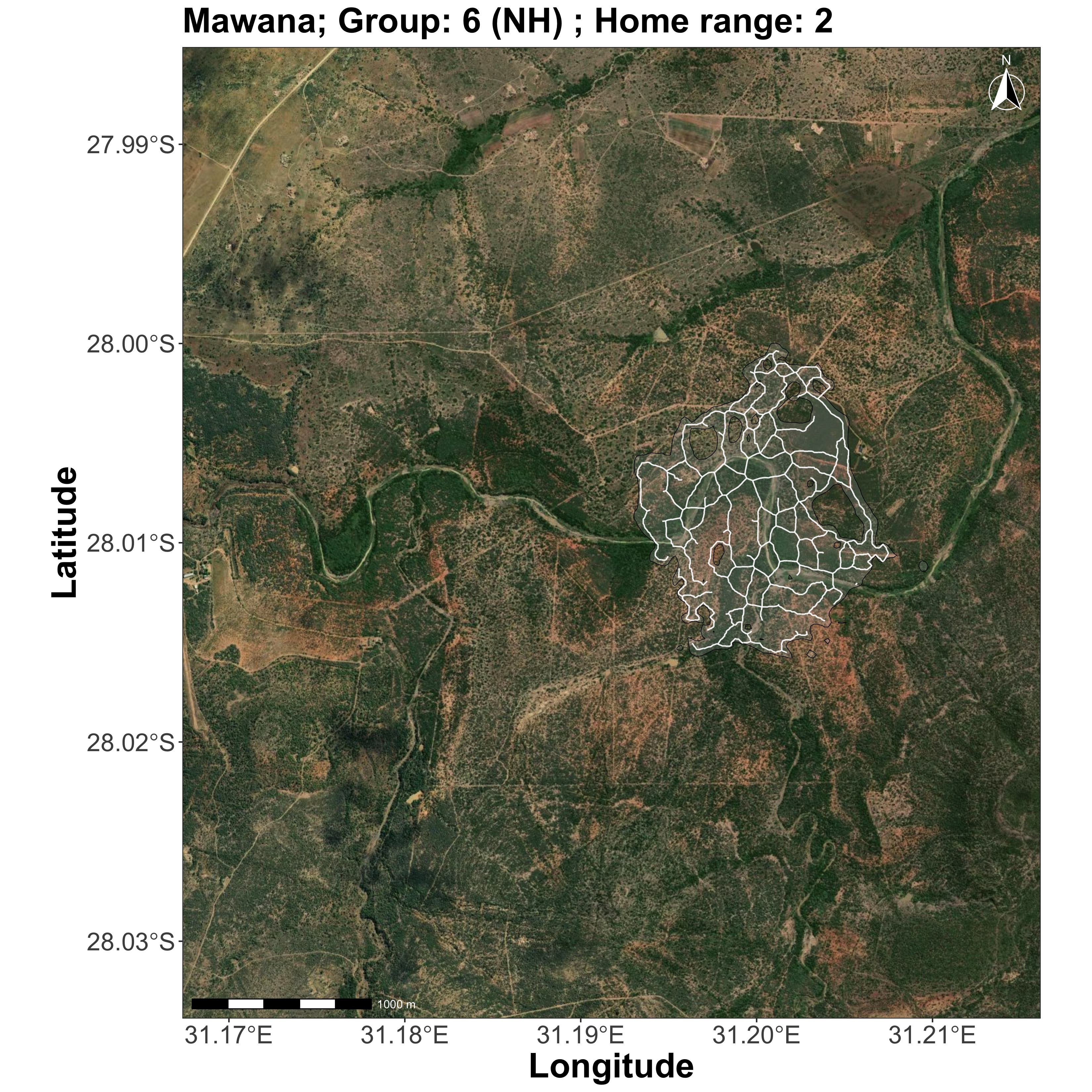

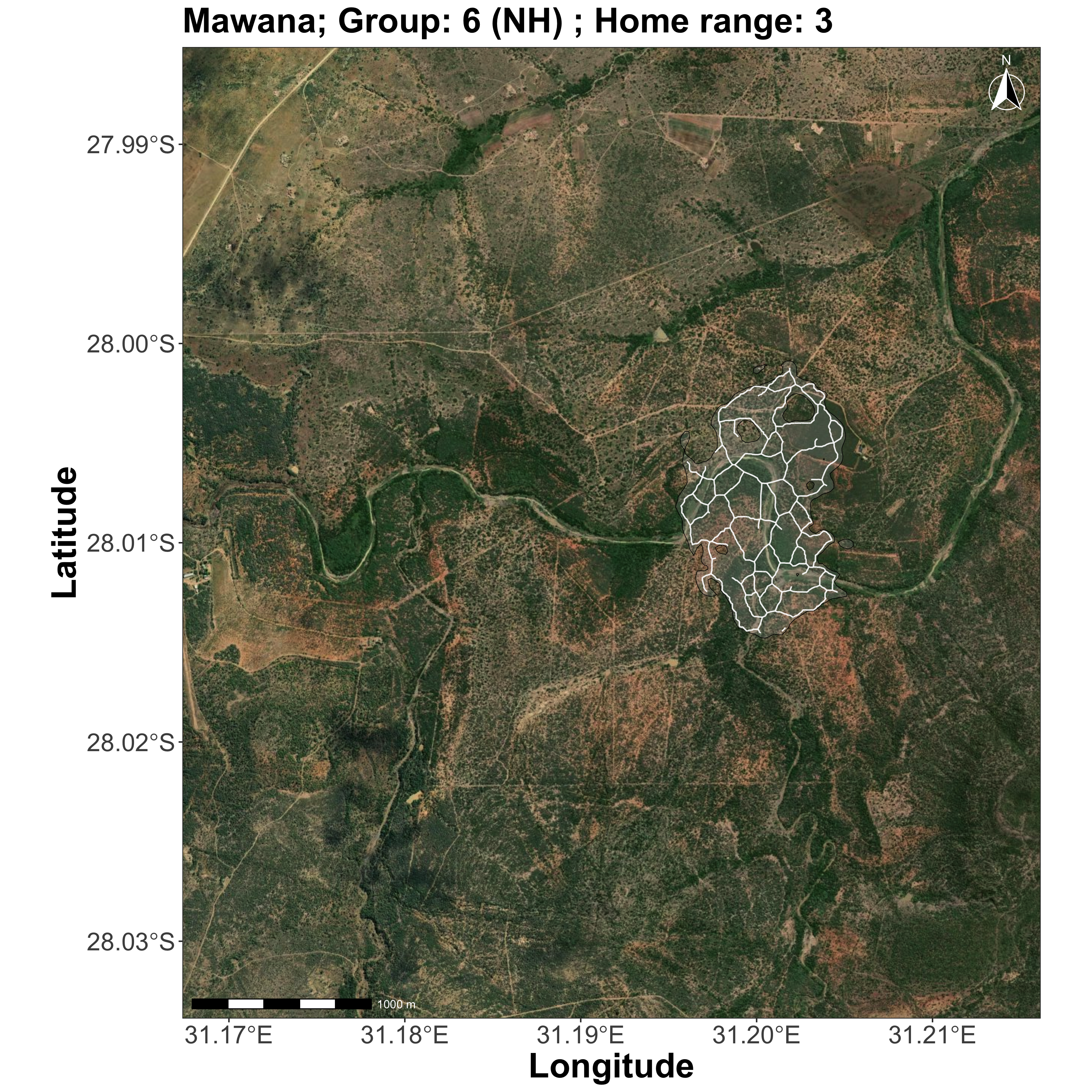

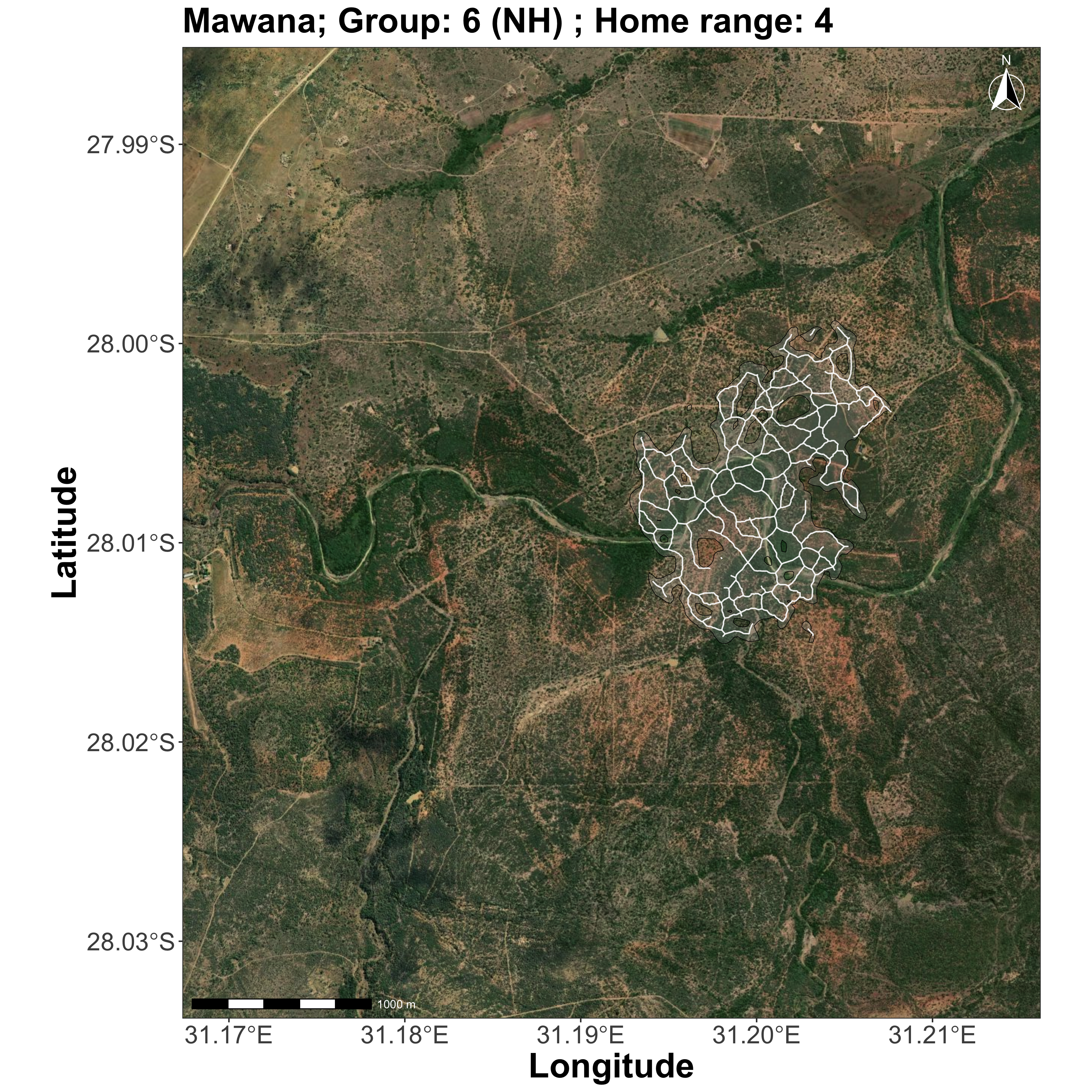

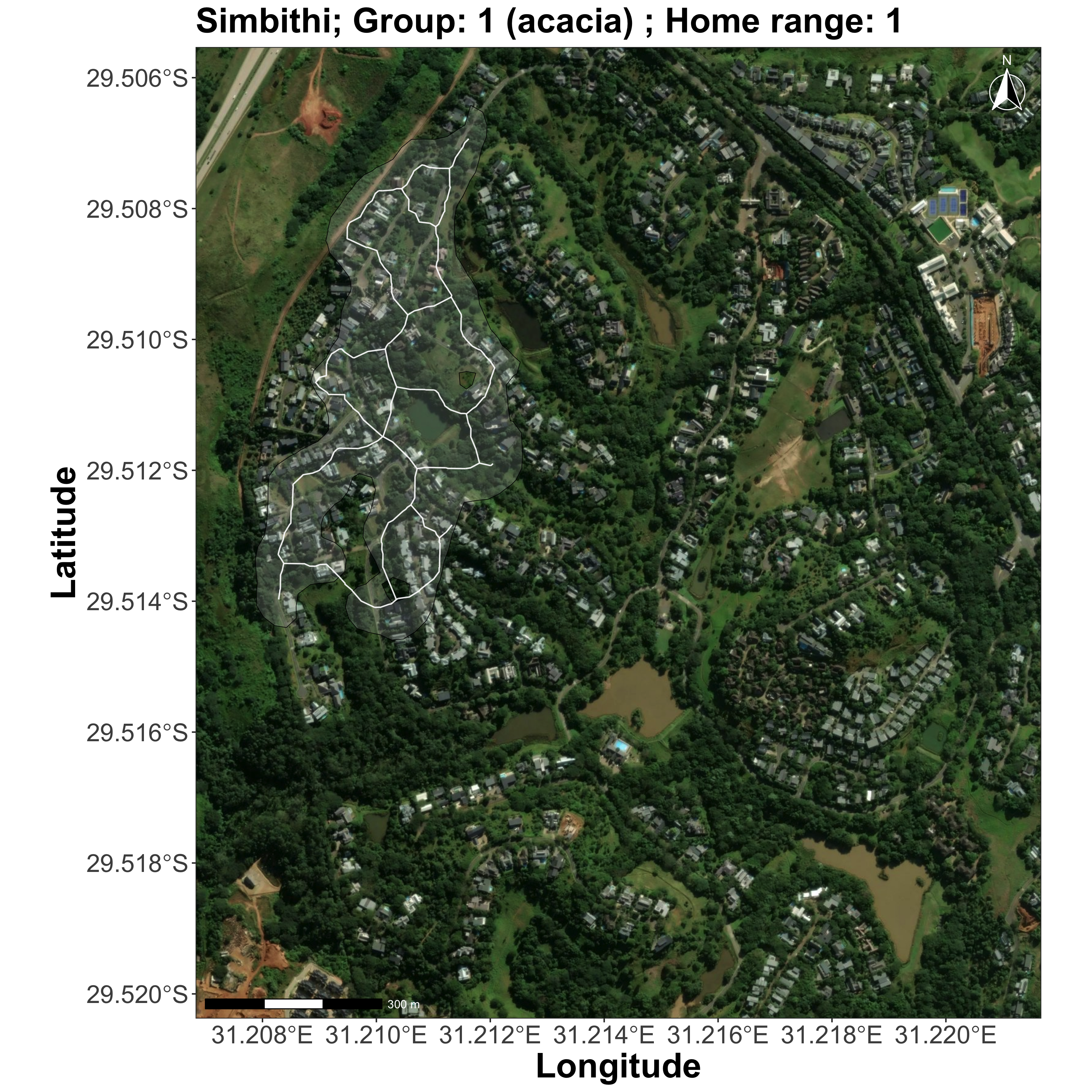

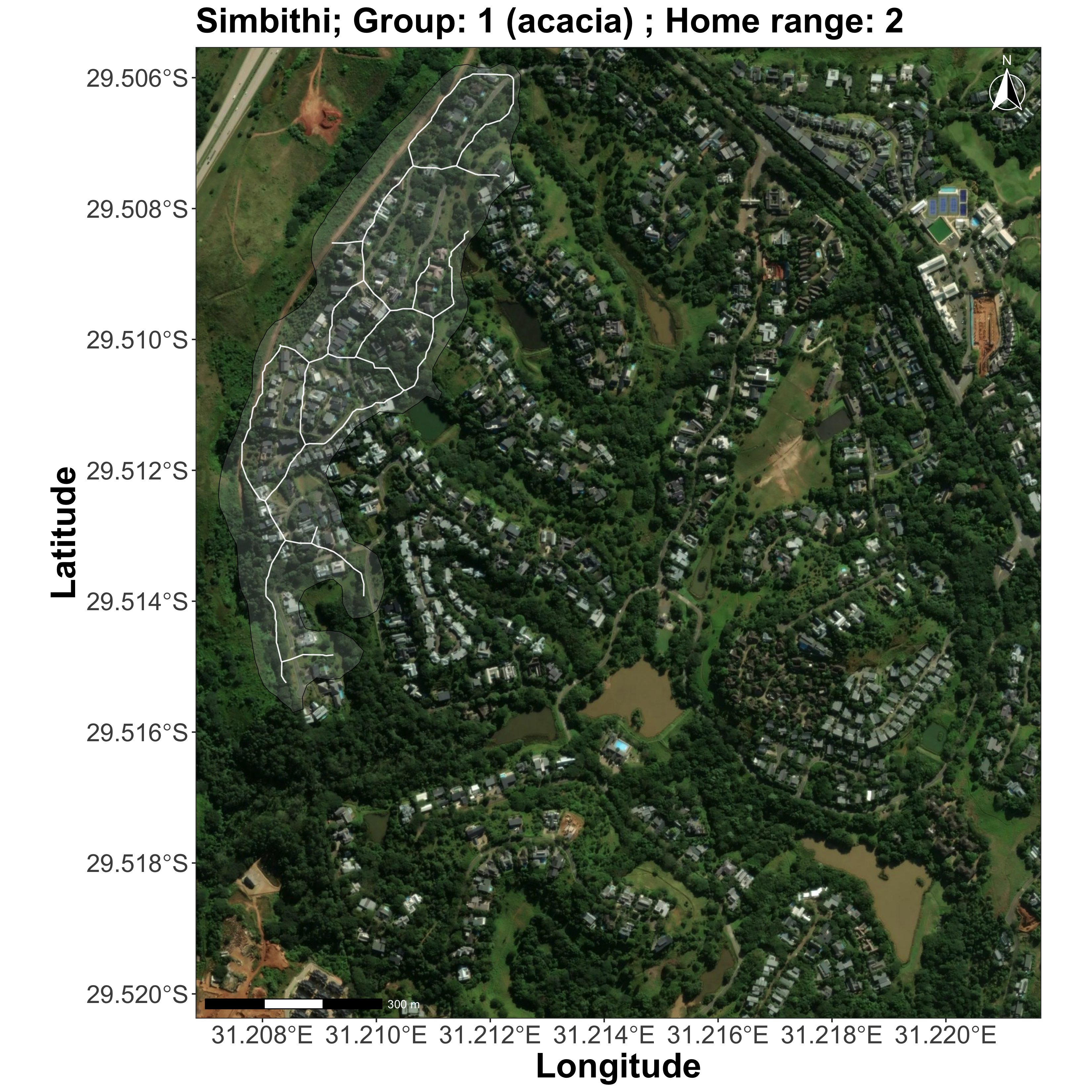

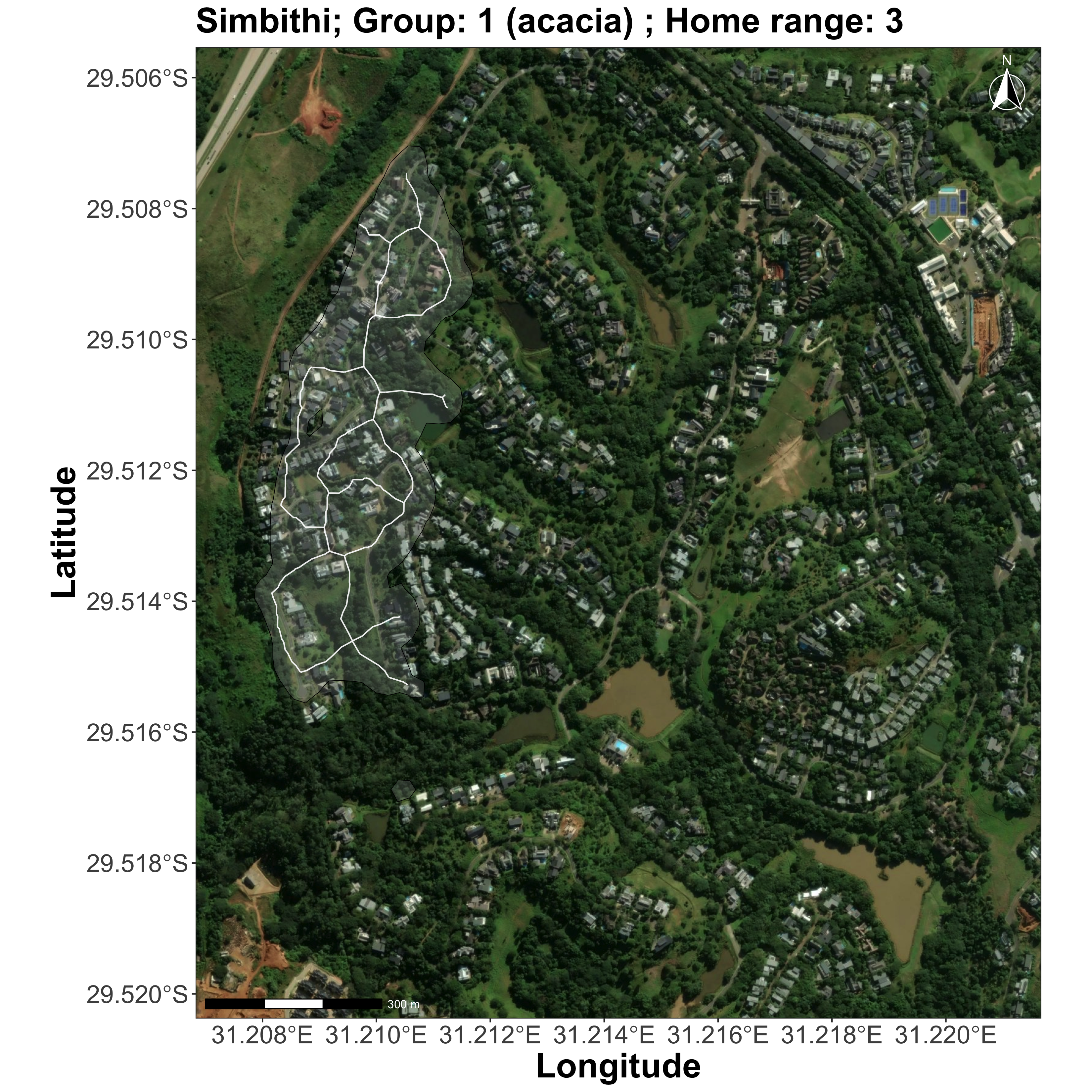

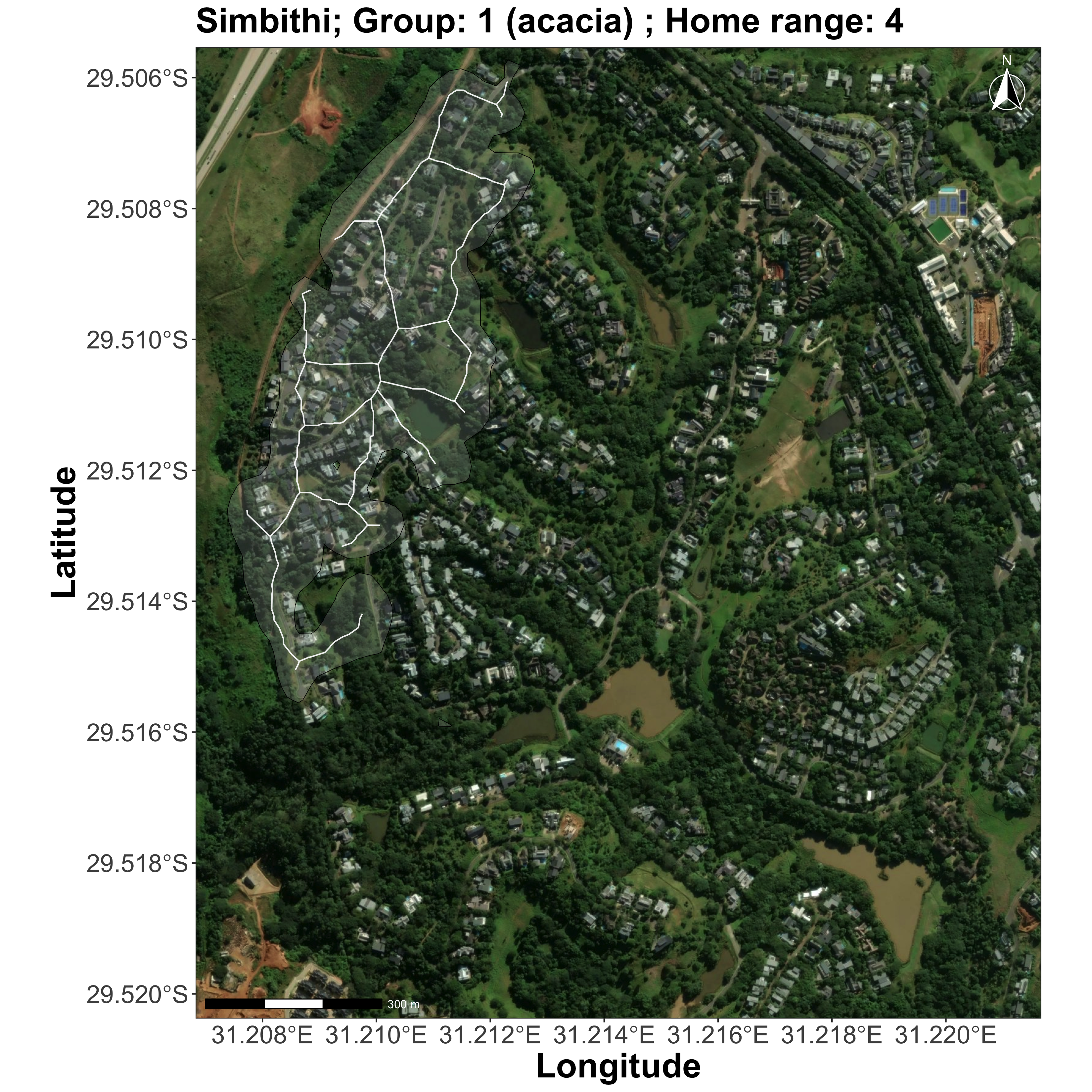

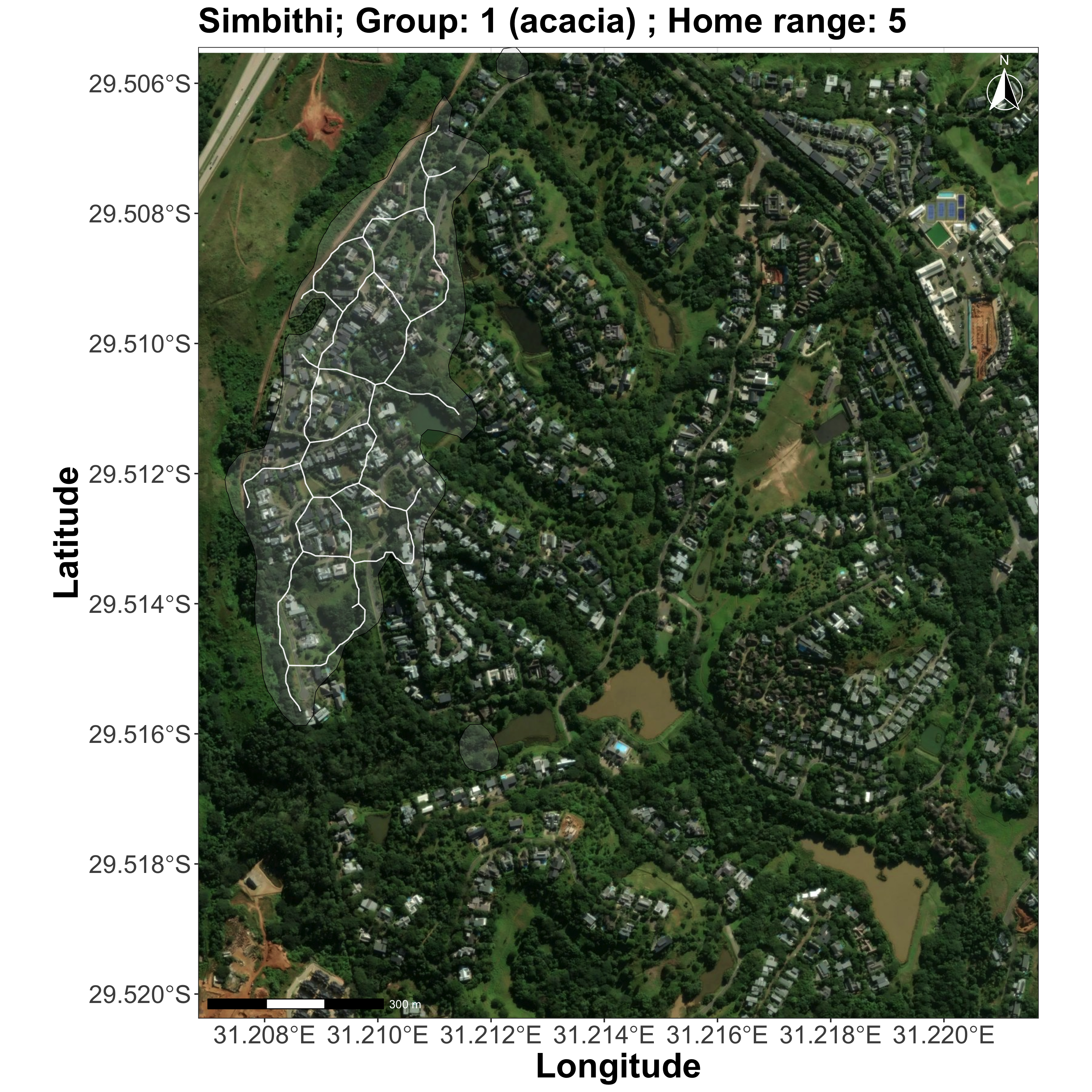

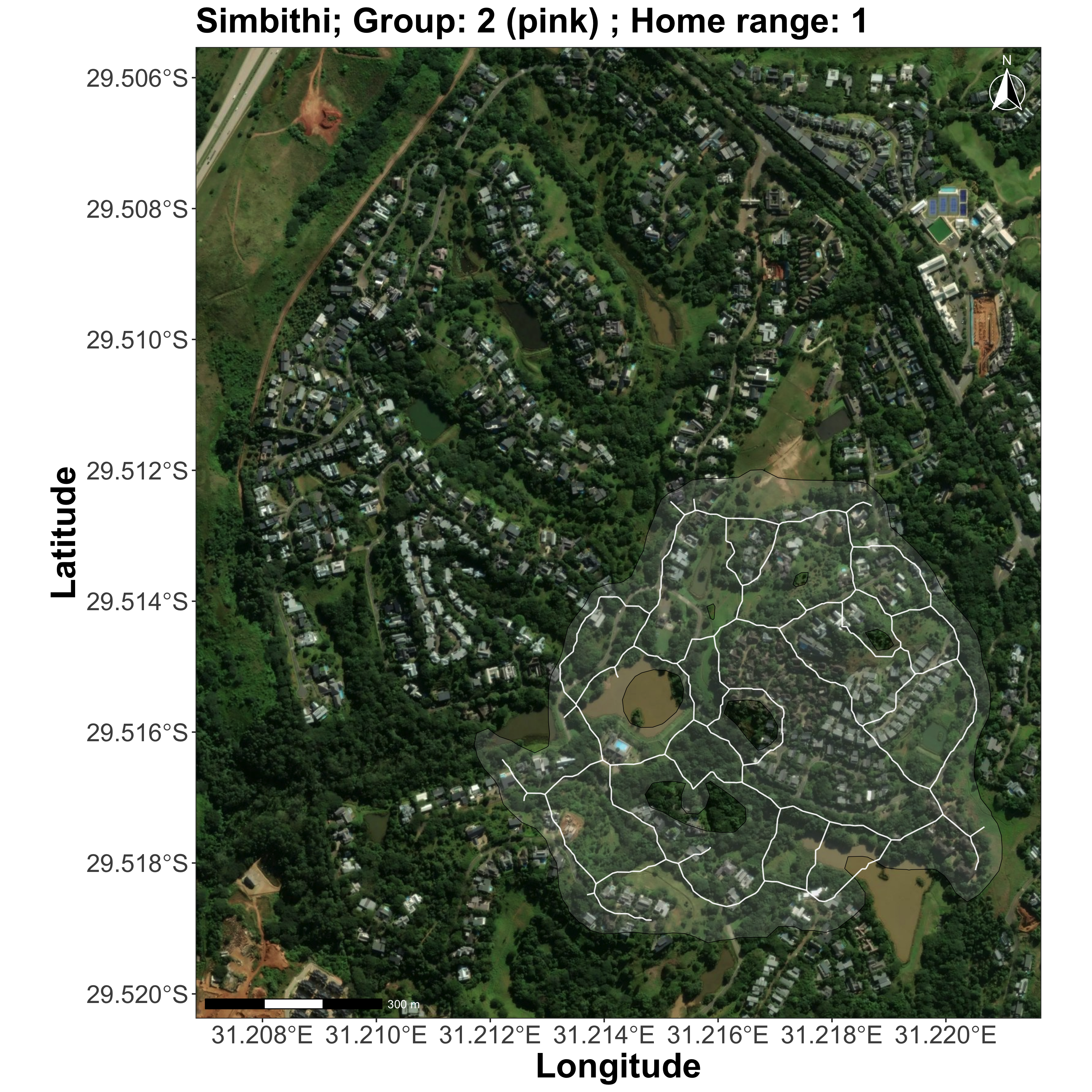

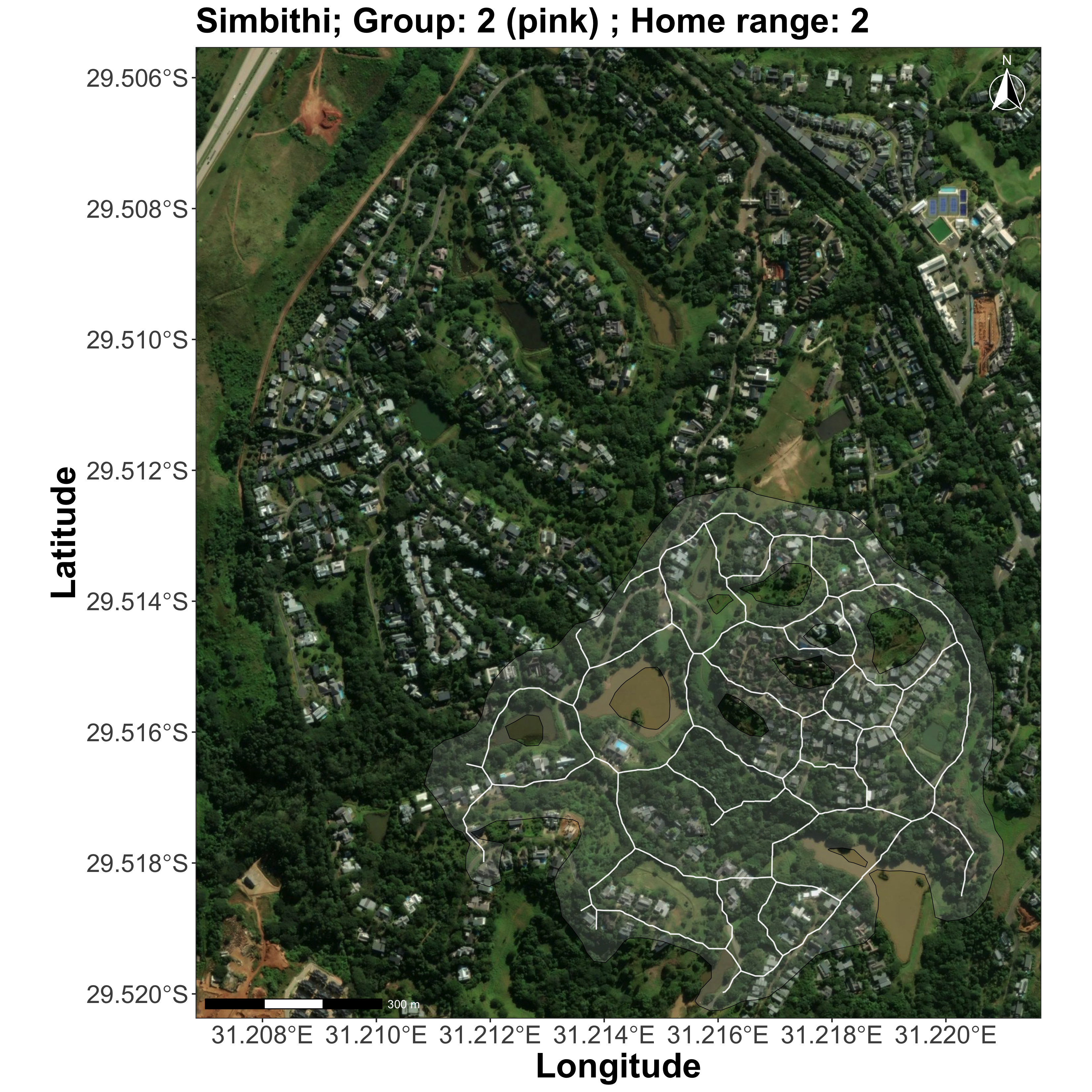

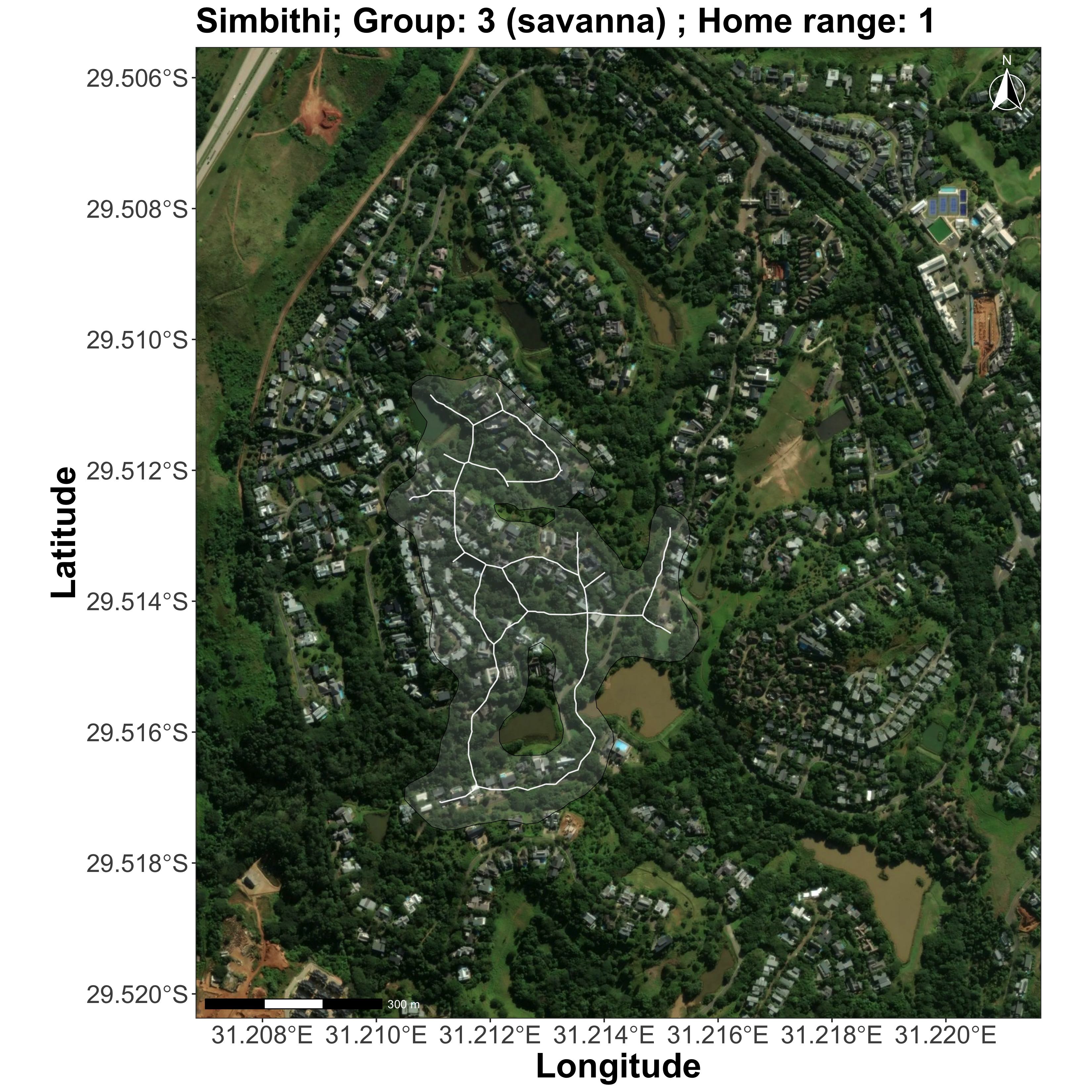

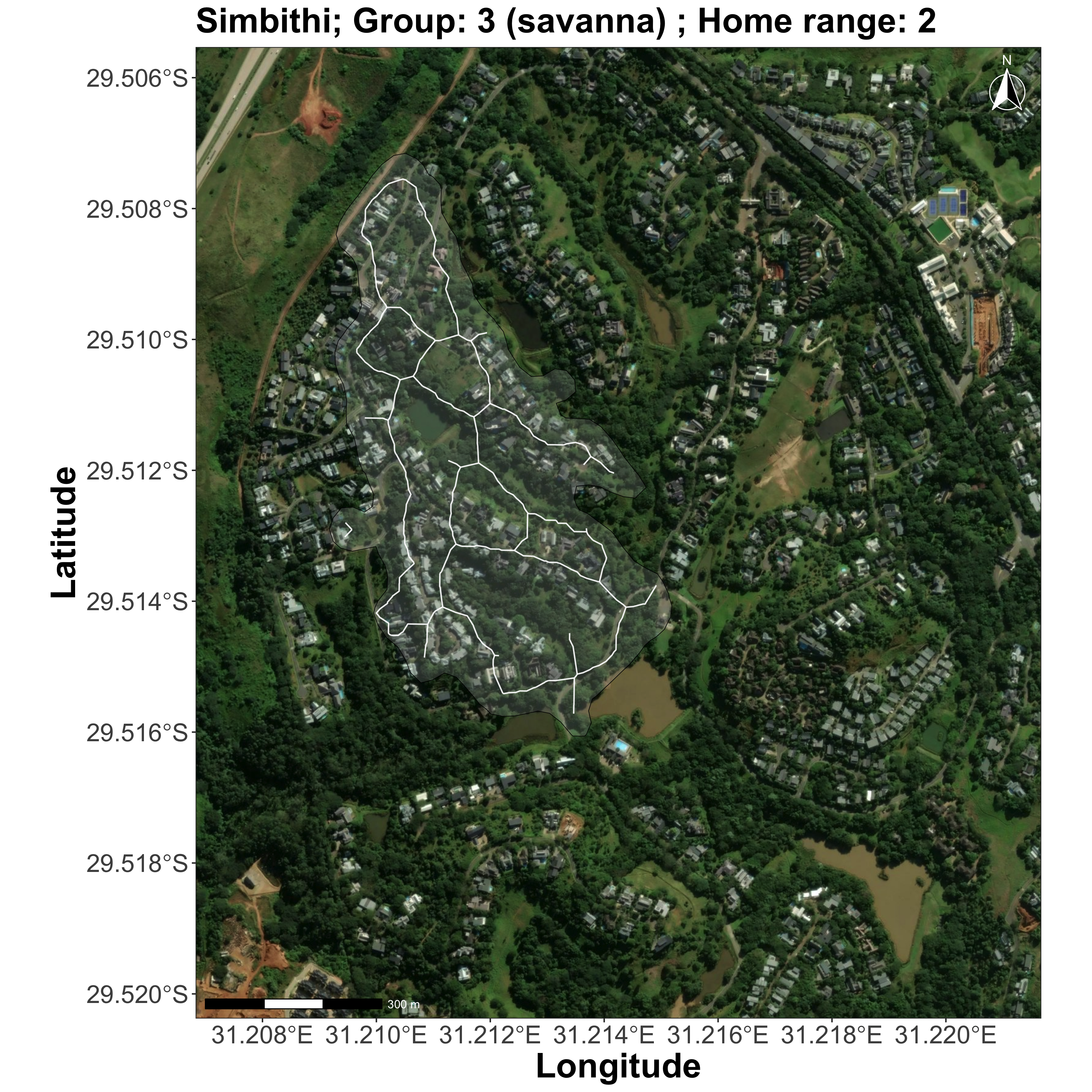

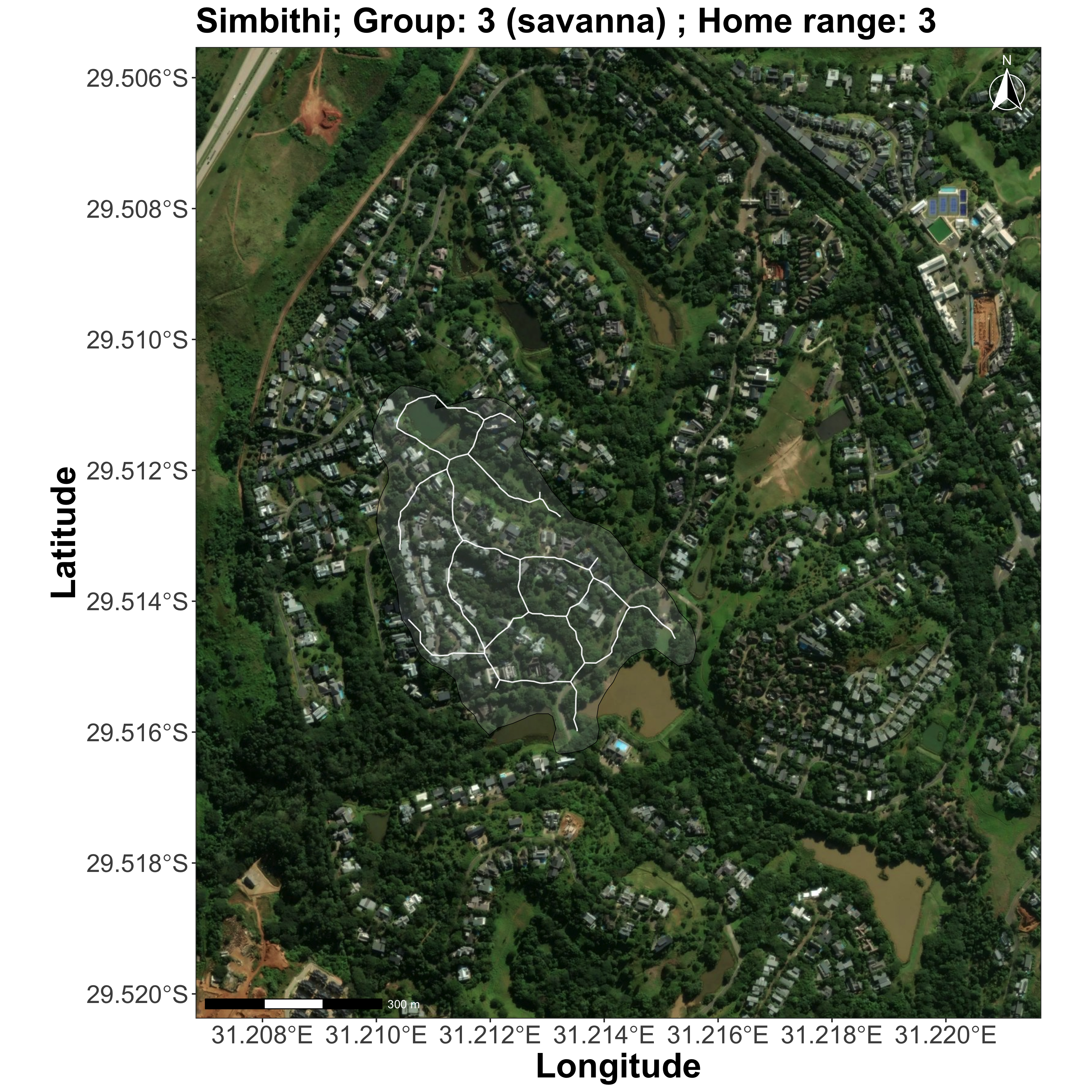

#### Long-term supplementary measures: Core range size, home range shift distances, within-group consecutive home ranges’ overlaps

In addition to estimating the core range size, we also estimated two additional spatial metrics relying on the consideration of two successive home ranges. First, for two consecutive home ranges of the same group (i.e., no time gaps of more than 60 days) of the same group, we estimated their volumetric overlap, that is accounting for both, an overlap in surface and intensity of use, using the Bhattacharyya coefficient (Bhattacharyya 1946). Second, we also focused on the intensity of route network overlap within the common area of two consecutive home ranges of the same group. This was measured as the surface overlap between the route networks (buffered by 15 meters) of the intersection area between home ranges, i.e., the cumulative length of the intersecting route network over the cumulative length of the route network associated with the earliest home range between the two in this intersecting area. To better assess whether this overlap differed from what would be expected by chance, we divided this metric by the exact same metric obtained when the second route network (i.e., associated with the latest home range within the pair of home ranges considered) was rotated by 135°. The choice of this angle value was intended to decouple the route network from any landscape configuration (which in urban environments might still be typical for angles like 45 or 180°). This means that a value superior to one indicates an overlap more important than expected by chance, while a value below one indicates an overlap less than expected by chance.

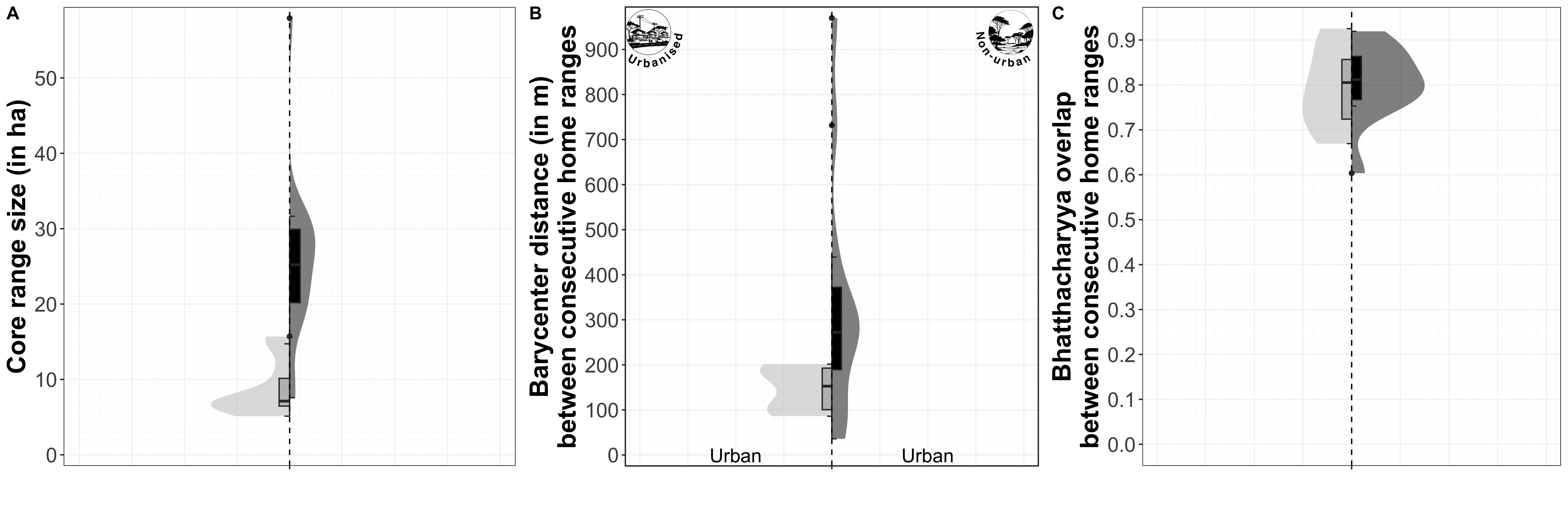

Figure 32: Urbanisation reduced (A) home range core size and (B) home range shift distances but not (C) within-group consecutive home ranges’ overlaps | Overlap between home ranges was measured as the Bhattacharyya coefficient between the spatial utilisation distributions (Bhattacharyya 1946). The raw values’ distribution is depicted by the half-violins and half-boxplots. The white squares and black vertical segments represent the model predictions and their 95% confidence intervals. Within each plot, left are the urban groups, right the non-urban ones.

### Validating route network identification procedure: a simulation approach

In this section, we show that the algorithm develop to map travelling routes was (1) correctly identifying the most used routes, (2) consistently identifying these routes over different time period of stationary use (3) robust to moderately low resolution (ca. 30-min intervals between GPS records), see Supplementary Material, The consequence of lowering the resolution.

  While we ensured ground validation of the identified route networks by the field people who collected the data, we additionally performed agent-based simulations to provide quantitative measures of network identification *ideally* and *in reality*, i.e., based on simulated data at high resolution or matching the resolution we had with our field data.

  To do this, we modelled the movement behaviour of a virtual animal navigating a square environment of 2000 arbitrary spatial units (su) of length, with reflective boundaries (to avoid drifting). This environment was characterised by the presence of game trails. These game trails were simulated using 5 correlated random walks (“simm.crw” function of the *adehabitatLT* package (Calenge 2025) bounded in space; the concentration parameter was fixed to 0.8 and the scaling parameter to 25).

  The virtual animal moved preferentially on the game trails, but could occasionally explore the rest of the space. To do so, we modelled the animal movement as a series of movement bouts of at best 50 steps of 300 arbitrary time units (tu) and 12 su. The animal thus moved at a constant speed. These parameters were chosen based on the wild tracks. We fixed the probability to enter in an exploratory mode, i.e., where the movement bout is characterised by a correlated random walk of concentration parameter fixed to 0.8 (i.e., the variance of the wrapped Gaussian distribution in which turning angles are sampled), to 0.2 to add some noise, while the rest of the time the animal was moving on a game trail (trail-following). During the exploratory movement bout, whenever the animal encountered a game trail after having travelled at least 16 steps, it had a 0.8 probability of ending this movement bout and starting to follow a game trail. If an exploratory movement bout could be terminated without encountering a game trail, and the animal decided to start a trail-following bout, but no game trail was in the immediate vicinity (i.e., at a distance of 12 su), then the animal would target the nearest point of a game trail and only then begin to follow it for the next 50 steps. We repeated these simulations on 50 different environmental maps and let the animal move for 40000 steps each time.

  Using the simulated movement data, we then tested whether our method could identify the routes theoretically (i.e., using all the data points) and empirically (using a subset of the data points so that the time interval between relocations and the average total monitoring spent matched that of our wild data, taking a spatial unit, su, as a meter and a time unit, tu, as a second). We will refer to these as the *ideal* and *realistic* data sets. In the simulations, the animal does not necessarily explore the entire game trail network. Therefore, we compared the *estimated* route network based on the location data (as explained in the main section Extraction of space use metrics) with the game trail network truncated based on actual use during the simulation. To do this, we kept only the routes within the 90% of the utilisation distribution of the virtual animals, as this is for this area that the route network is identified. Then, we counted how many times each section of the remaining route network (i.e., the line connecting two locations used to simulate it initially) had been used by the animal, and kept only segments which were part of the 95% most used segments. This formed the *expected* route network.

  We then buffered the estimated and expected route networks by 10 su, and calculated (1) the ratio of the area of the intersection of the two route networks over the area of the expected route network (i.e., this characterises the “overall” accuracy of the method), (2) the ratio of the difference between the two route networks belonging to the estimated route network over the area of the estimated route network (i.e., this characterises the “false positive” accuracy) and (3) the ratio of the difference between the two networks belonging to the expected network over the area of the expected network (i.e., this characterises the “false negative” accuracy). To offer an empirical benchmark of what value would be expected for a “good” estimation, we “visually” compared these measures to what would have been obtained by comparing similarly the expected route network with the expected route network shifted 10 m east and north, as statistics are meaningless in this case (White et al. 2014).

  An example of the outcome of one simulation is shown in Figure S33. Overall, our method was quite accurate in identifying the route network (Figures S33 and 34), giving an overall overlap that was better than when shifting the route networks from 10 m. It seemed to rarely estimate routes where there was none (“false positive”, Figure S34), but somehow tended to miss many (“false negative”, Figure S34), especially those that were very infrequently used (Figure S33).

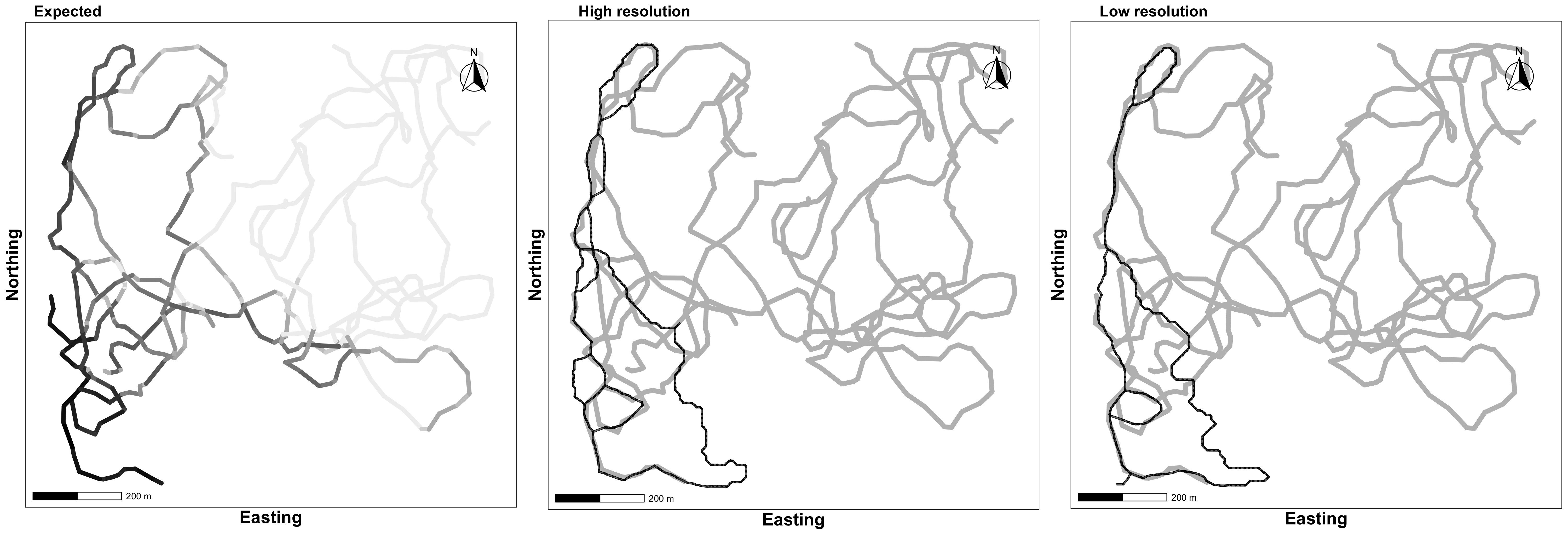

Figure 33: Route patterns expected (left) and identified when using high (middle) or low (right) resolutions in agent-based simulations | The three route distributions illustrate a simulation of an agent-based model partially parameterized based on wild data, in which a virtual animal was allowed to navigate an area with game trails (grey) and followed them most of the time. However, the simulation also included random exploration. Thus, the left plot shows which routes were actually used (the darker the lines, the higher the intensity of use) as a result of partial use of the whole area. The middle and right plots show which routes are identified based on the procedure explained in the main text (black lines; made thinner to show the initial game paths below). They were obtained using high-resolution data (1-min resolution) or low-resolution data consistent with wild data used in the main manuscript (30-min resolution).

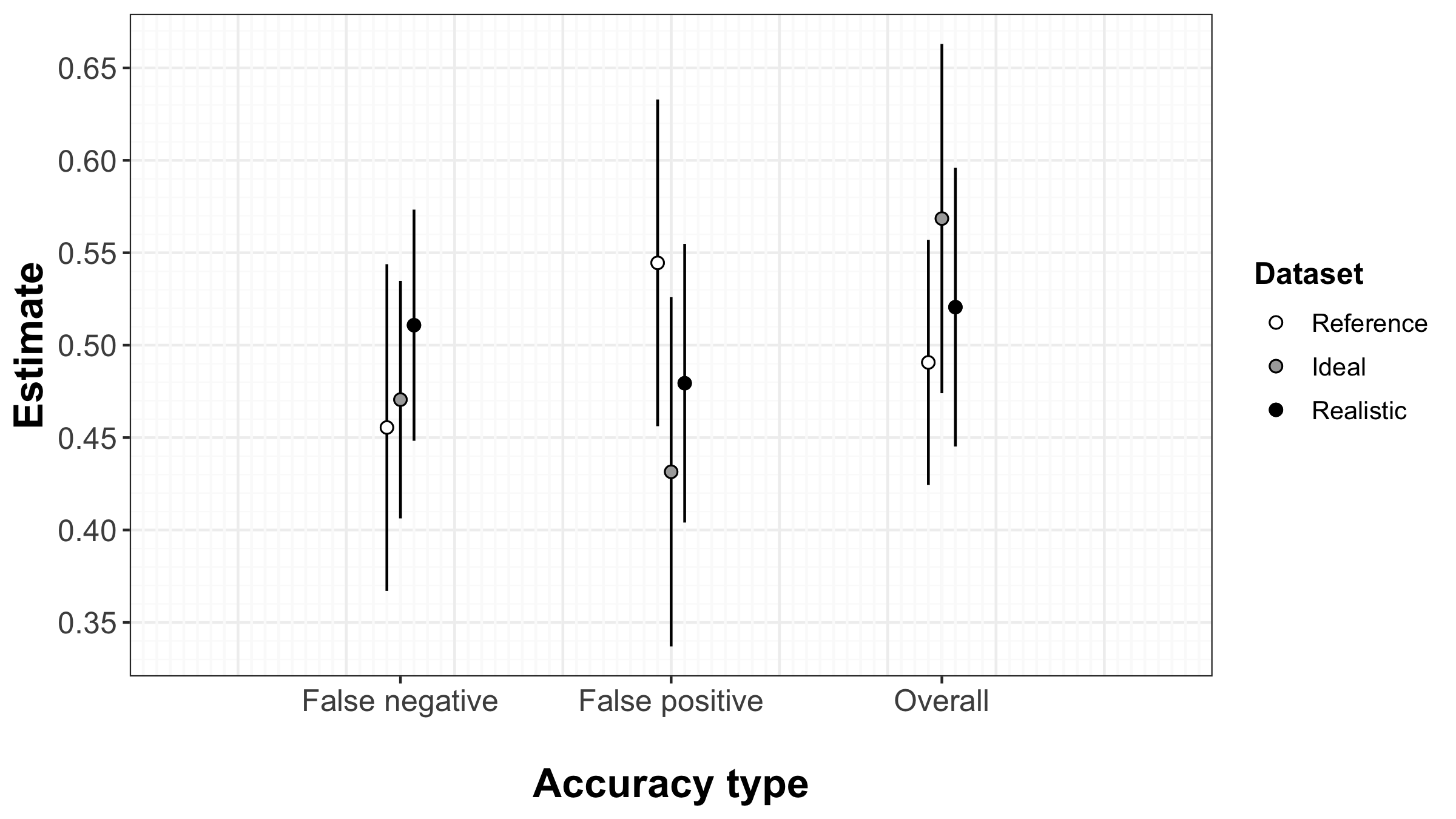

Figure 34: Accuracy of route identification | We estimated the accuracy of our route identification algorithm by measuring an ‘overall’ accuracy as well as a ‘false positive’ and a ‘false negative’ rate, varying between 0 (bad estimation) and 1 (perfect estimation). For comparability, we use low (ca. 30 min, as in the wild data) and high (ca. 1 min) resolution (black and grey, respectively) to compare what we would get by shifting the route network by ca. 5 su to the north and east. The dots show the average of 100 simulations, and the vertical segments show the standard deviation. These standard deviations should be interpreted with caution, as they depend on the number of simulations.

### Model forest plots

For easing readability of the modelling results, we present the models’ forest plots for long-term metrics (Figure S35) and short-term metrics (Figure S36).

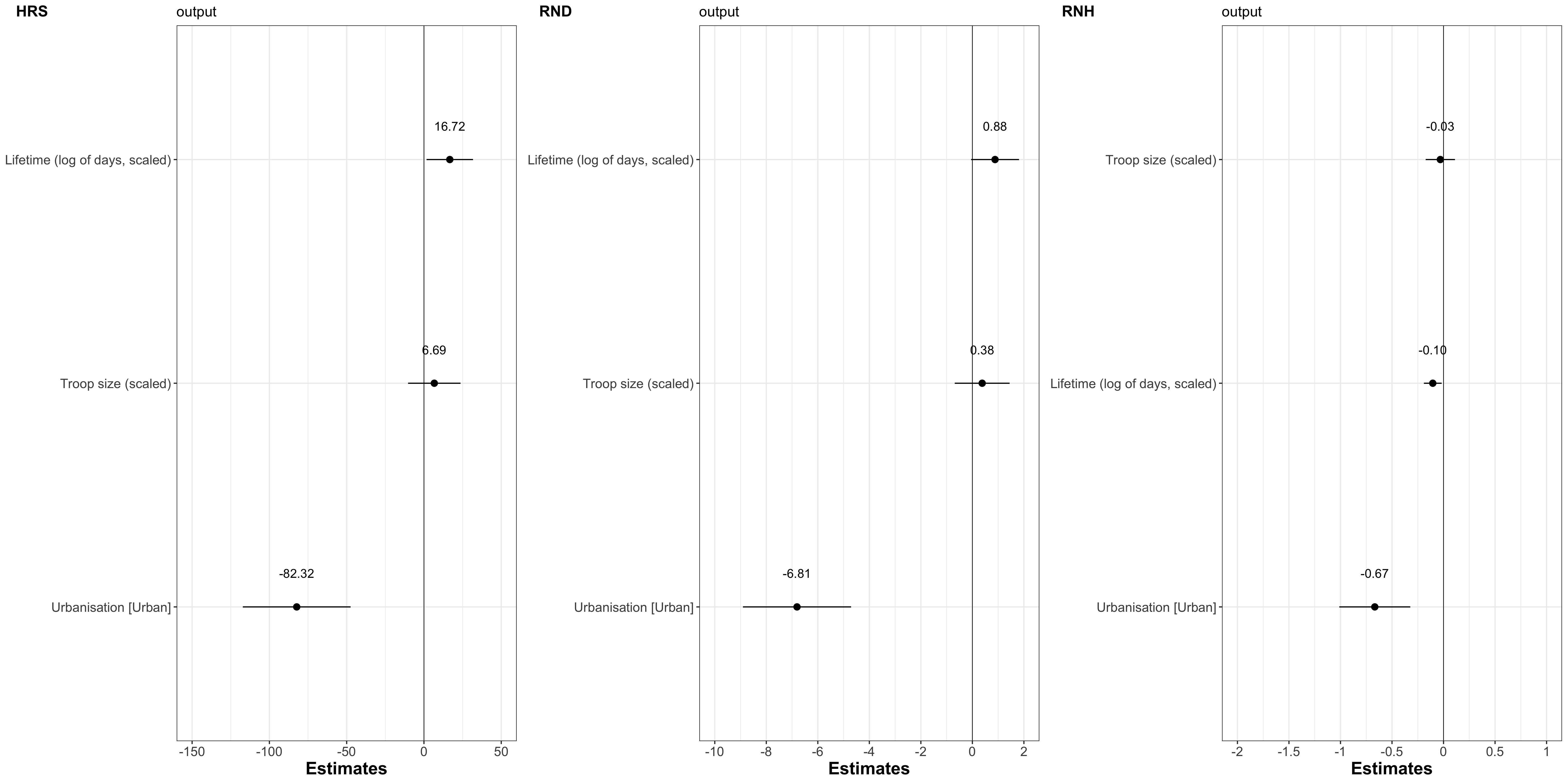

Figure 35: Forest plots of the Home Range Size, Route Network Density, and Route Network Heterogeneity models.

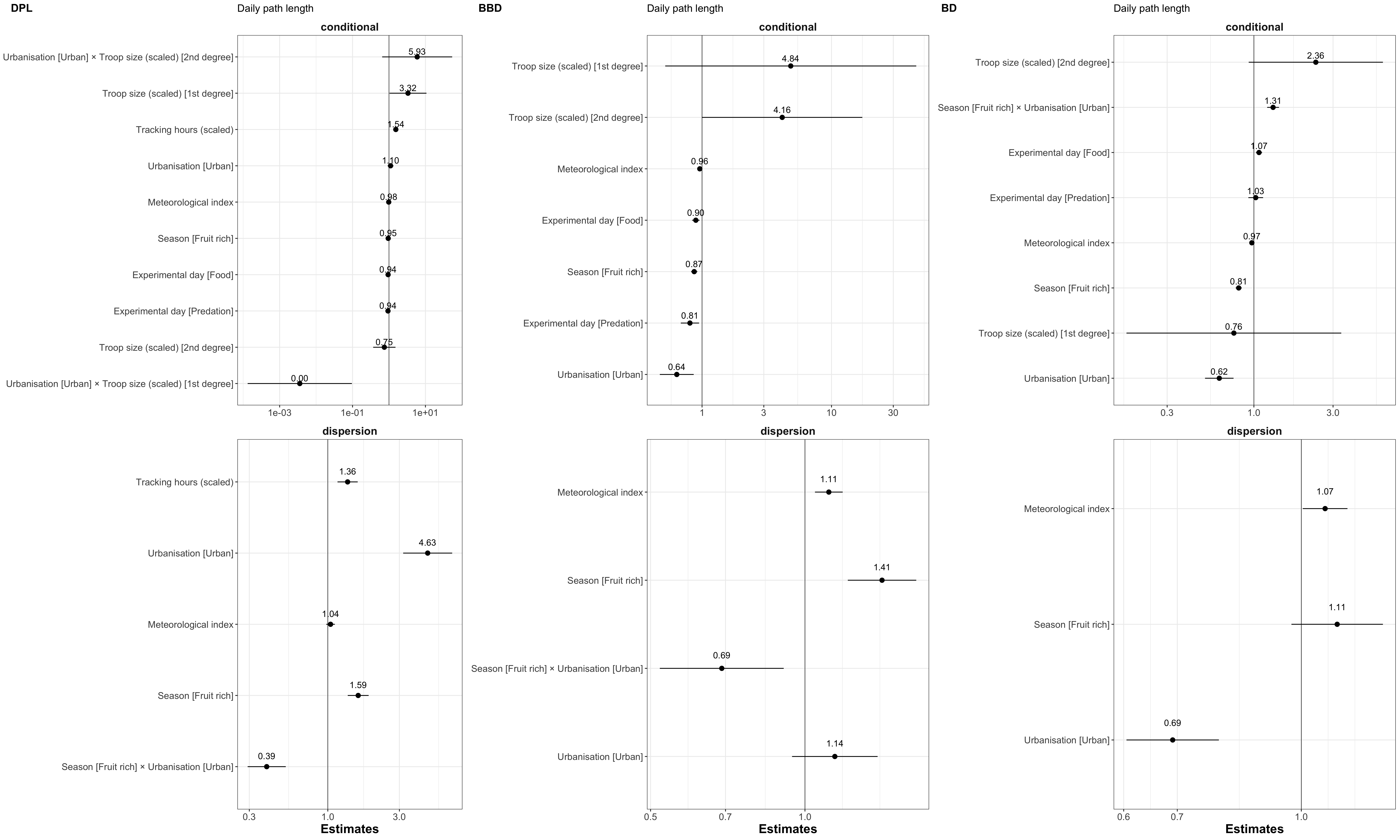

Figure 36: Forest plots of the Daily Path Length, Between-Break Distance, and Break Duration models.

### The consequence of lowering the resolution

For the main analyses, we adjusted all datasets to the lowest temporal resolution, i.e., one GPS position every 30 minutes. While this allows for comparability between datasets, naturally, this downgrade in resolution can affect the quality of our inferences. Therefore, we used the Simbithi data to gauge the impact of this resolution degradation, as the GPS devices at Simbithi recorded movement ‘continuously’ (i.e., the device was set to continuous recording, which in practice means that it records a GPS location every time it assumes that the current location is different from the previous record, i.e., when the movement distance is greater than the GPS error. In this case, it is about 15-30 meters maximum). We therefore performed the same data extractions as in the main text and compared them with those when the GPS locations were sampled every 30 minutes. Because the computational algorithms work with “regular data” either in time and/or space, and to remove noise, we transformed the continuous data to record with a regular time interval of 1 minute (for home range and route estimation), thus keeping “high-resolution” data. Note that for breaks, while we used a better temporal resolution, we maintained the 30-min time window to assess a break for comparability. This window was sliding over locations considering the 15 minutes prior and after the location of interest. In reality, this time window could be downscaled for better biological relevance. Yet, to minimise biases due to this higher resolution tracking, and because observers can move within the (static) group to maintain behavioural collection, hence elading to some movement, we then considered that a break was “new” if it happened more than 5 minutes apart.

  The resolution downgrade of GPS records affected quantitatively the home range estimation (Figure S38). Using GPS locations every 30 minutes decreased the home range size of an average of 3 ha, that is of 11% of the home range size estimated with continuous record data.

  The resolution downgrade of GPS records affected quantitatively the route network estimation (Figure S38). Using GPS locations every 30 minutes decreased the route network defendability index by an average of 0.52 units, that is of 8% of the defendability estimated with continuous data. Skewness in route-use also dropped from 0.03 units (13% of the skewness estimated with continuous record data).

  The resolution downgrade of GPS records affected quantitatively the estimation of daily path length (DPL), between-break distance (BBD) and break duration (BD). Using GPS locations every 30 minutes decreased the DPL by about 2099 m, that is of 69% and while BBD increased by about 52 m, that is of 81%, and BD increased by about 29 min, that is of 196% when estimated with continuous data, but similarly between groups (Figure S37).

  As a conclusion, this suggests that low resolution locational data can only allow for relative inference and one should remain cautious for, and even restrain in, their description of absolute quantification.

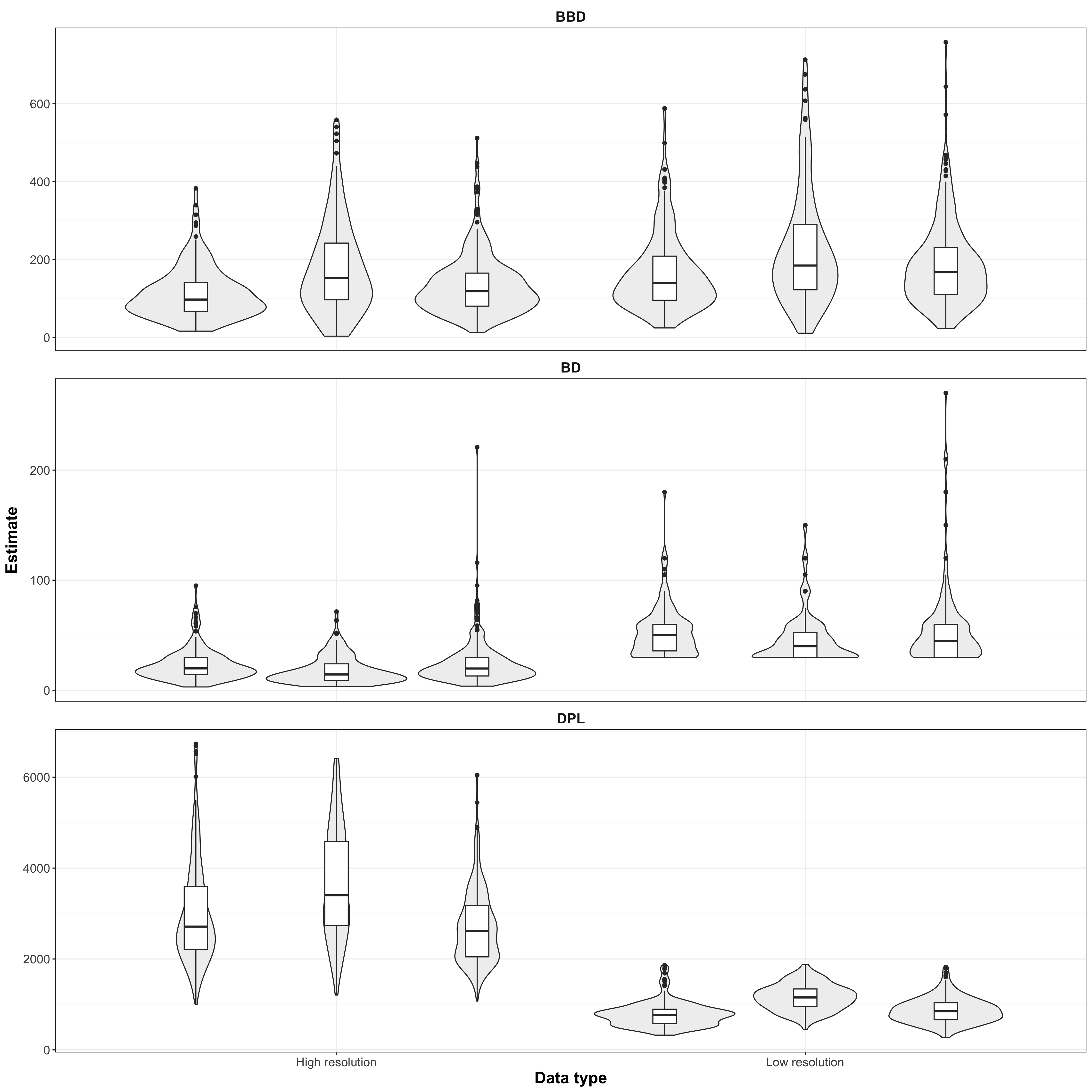

Figure 37: Between-break distance (BBD, in m), break duration (BD, in min), and daily path length (DPL, in m) considering high-resolution data (i.e., continuous GPS records) or low-resolution data (i.e, 30-min interval) | The grey polygons depict the data density curves for each group separately.

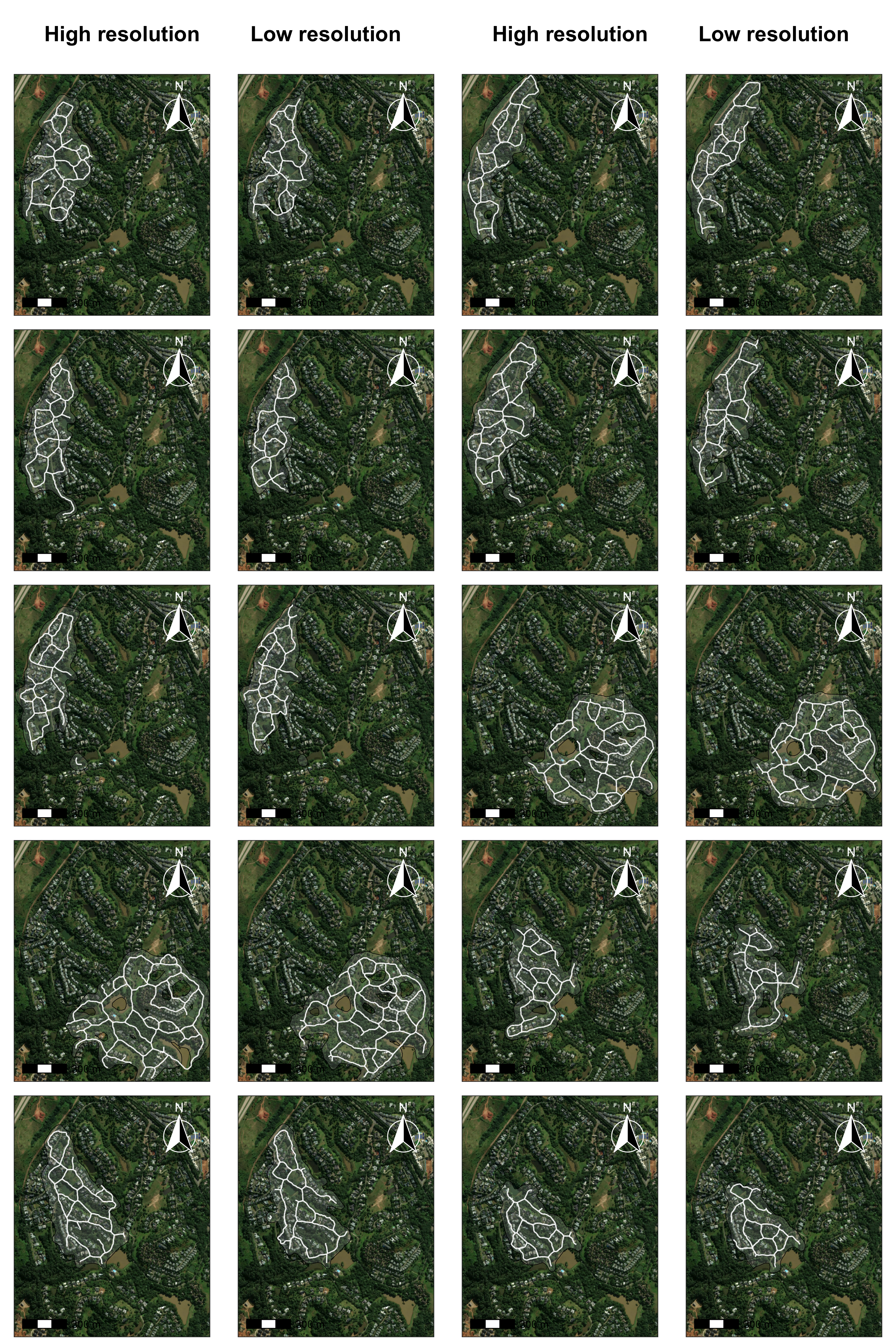

Figure 38: Home range and route network estimations when data were considered based on high-resolution data (i.e., continuous GPS records, left) or low-resolution data (i.e, 30-min interval, right) | Each row corresponds to one group home range (several home ranges are possible for one group for the whole study period). The semi-transparent polygon indicates delineate the home ranges, while the white lines depict the identified routes. For the higher resolution of the data, a break was defined as no movement of more than 20 m occurring in the 30 previous minutes.

### Models’ implementation and verifications

For each model, we first verified whether the predictors had an effect as a whole by comparing the likelihood of the *full* model, considering all variables, and the *null* model, considering the control predictors and the random effect (“anova” function of the *stats* package readily available in *R*). In case these were hierarchical models, we considered the *full* model to have inhomogeneous variance, and the *null* model to have homogeneous variance. We then assessed the marginal conditional effect (and significance) of predictors on the mean one at a time using the “drop1” function of the *stats* package. After fitting, we verified that (1) the model’s assumptions were met (normality of residuals, homoscedasticity) by visually and statistically characterising the distribution of residuals, the QQ-plots of residuals and the scatter plots of residuals vs fitted values (using the *DHARMa* package, Hartig 2024), (2) there was any influential cases (based on Cook’s distance using the *performance* package Lüdecke et al. 2021) and (3) there was good convergence and no singularity issues.

  Table S2 summarises the checks for collinearity problems (with the variance inflation factor, VIF. A VIF greater than 2 or 3 may indicate collinearity problems, Zuur, Ieno, and Elphick 2010), Cook’s distance [Cook (1977); a Cook’s distance greater than 1 may indicate problems], and whether the models were singular (they should not have been) and converged (they should have). Figures S42 to S41 illustrate the verification of the model assumptions (for each fitted linear model) based on the residual distributions.

Table 2:

| Model | VIF (max) | Cook's distance (max) | Convergence | Singularity |
| --- | --- | --- | --- | --- |
| Model DPL | 1.8 |  | 1 | 0 |
| Model BBD | 1.21 |  | 1 | 0 |
| Model BD | 1.55 |  | 1 | 0 |
| Model HR size | 1.36 |  | 1 | 0 |
| Model Route size | 1.5 |  | 1 | 1 |
| Model Route Heterogeneity | 1.37 |  | 1 | 0 |

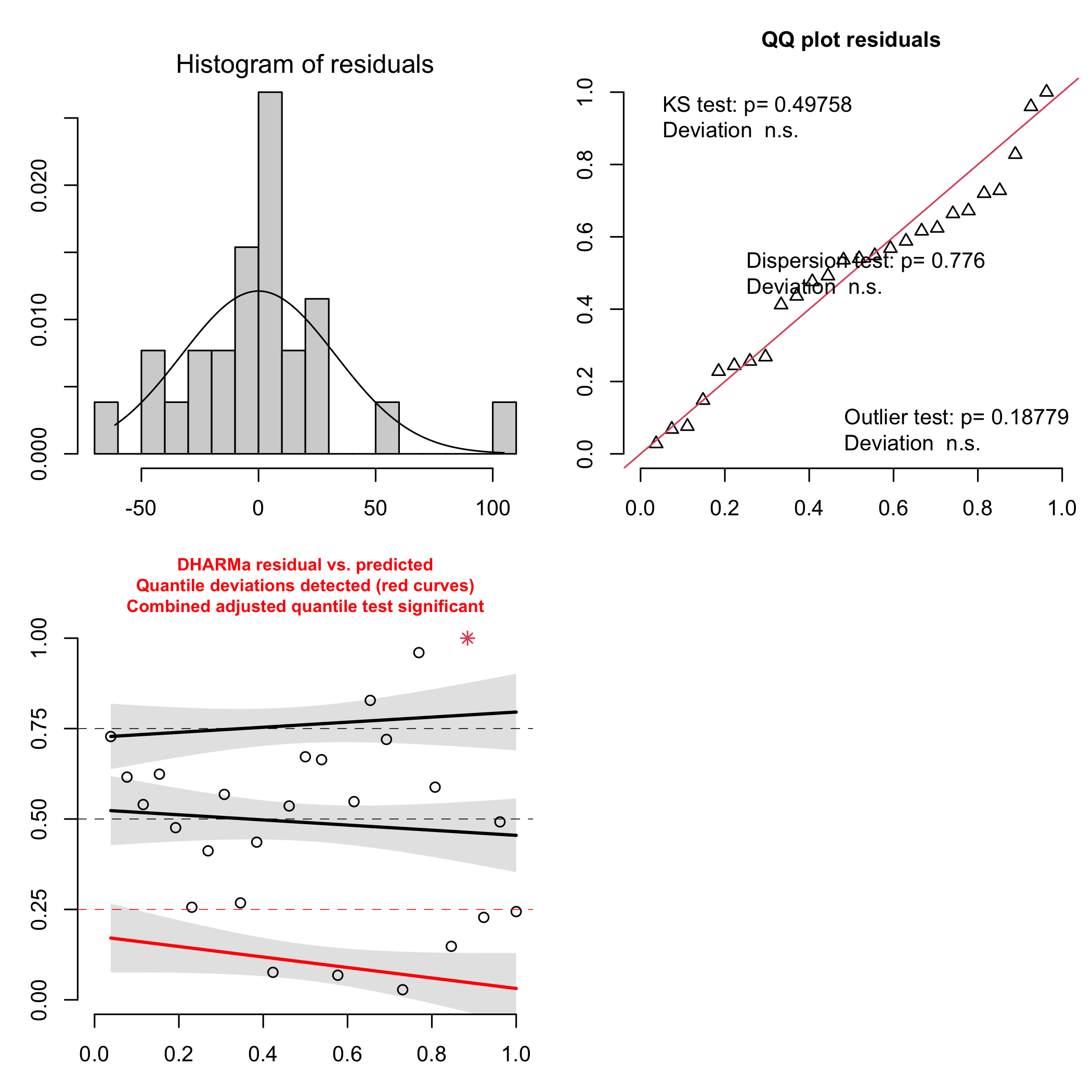

Figure 39: Model assumptions check ‘Model Home Range Size’ | Depicted are the histogram of residuals, the Q-Q plot (adapted for the modelled distribution; with test for deviation of the distribution (Kolmogorov-Smirnov, KS, outliers and overdispersion) and the scatter plot of the fitted values vs. the residuals. Plots were based on the DHARMa package (Hartig 2024).

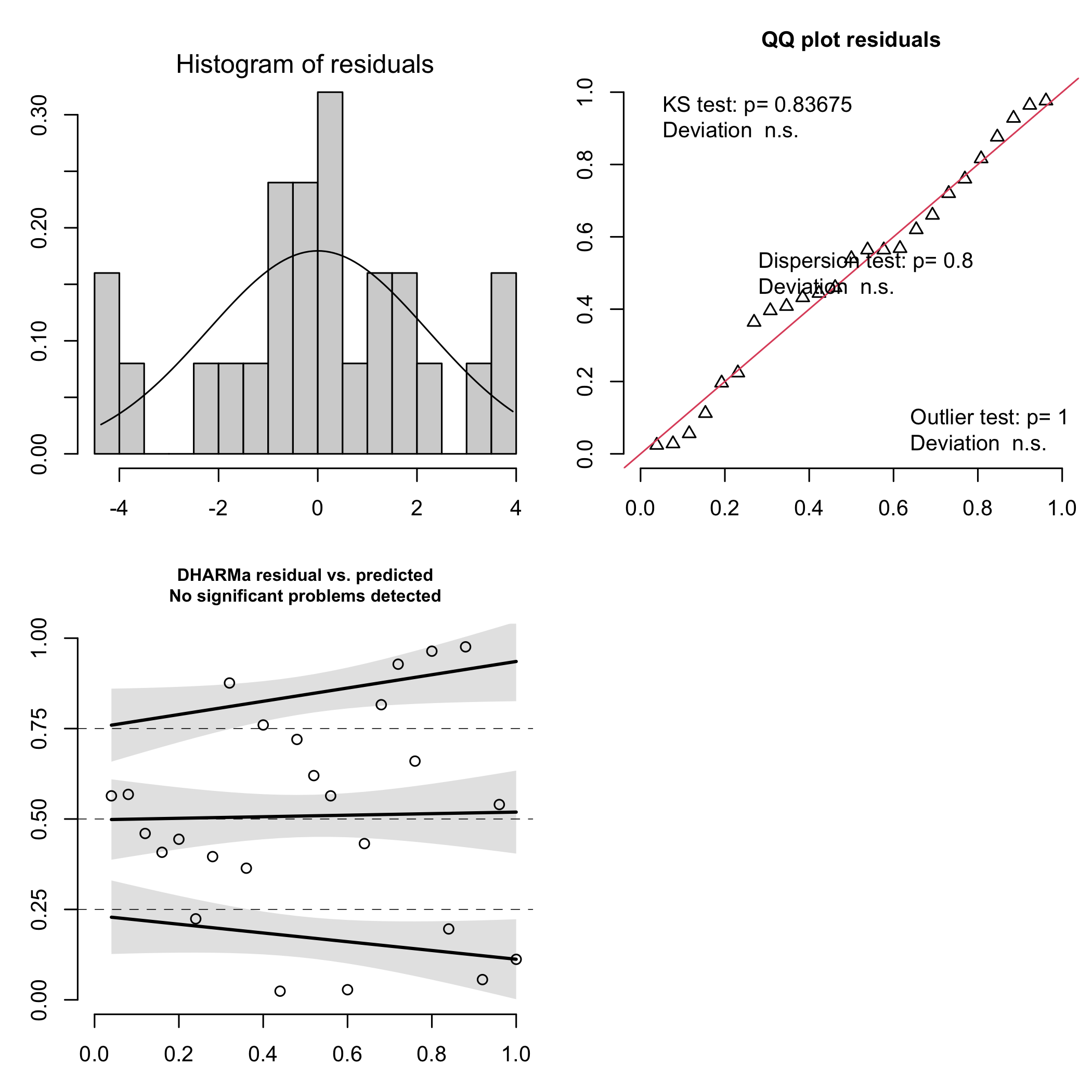

Figure 40: Model assumptions check ‘Model Route Network Density’ | Depicted are the histogram of residuals, the Q-Q plot (adapted for the modelled distribution; with test for deviation of the distribution (Kolmogorov-Smirnov, KS, outliers and overdispersion) and the scatter plot of the fitted values vs. the residuals. Plots were based on the DHARMa package (Hartig 2024).

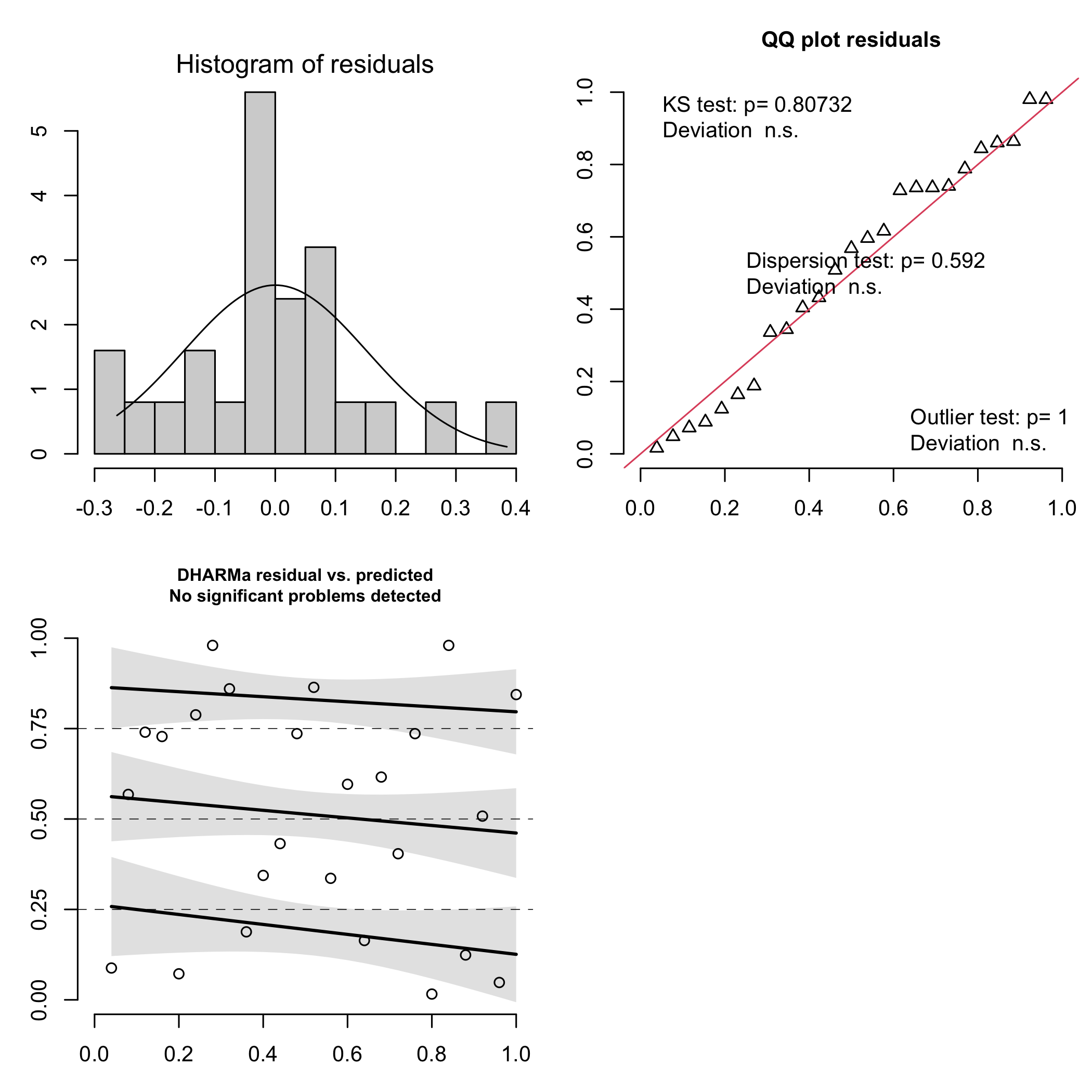

Figure 41: Model assumptions check ‘Model Route Network Heterogeneity’ | Depicted are the histogram of residuals, the Q-Q plot (adapted for the modelled distribution; with test for deviation of the distribution (Kolmogorov-Smirnov, KS, outliers and overdispersion) and the scatter plot of the fitted values vs. the residuals. Plots were based on the DHARMa package (Hartig 2024).

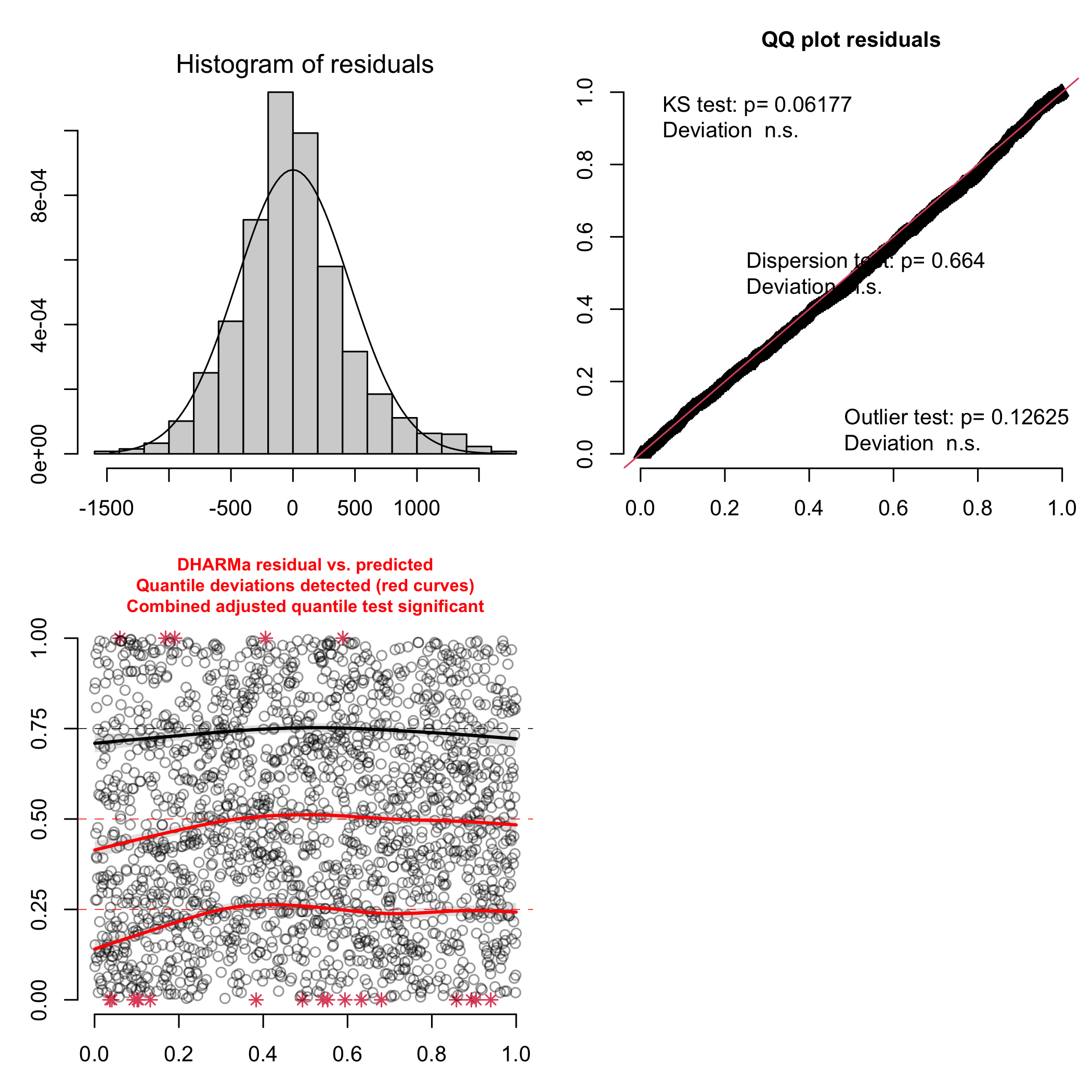

Figure 42: Model assumptions check ‘Model Daily Path Length’ | Depicted are the histogram of residuals, the Q-Q plot (adapted for the modelled distribution; with test for deviation of the distribution (Kolmogorov-Smirnov, KS, outliers and overdispersion) and the scatter plot of the fitted values vs. the residuals. Plots were based on the DHARMa package (Hartig 2024).

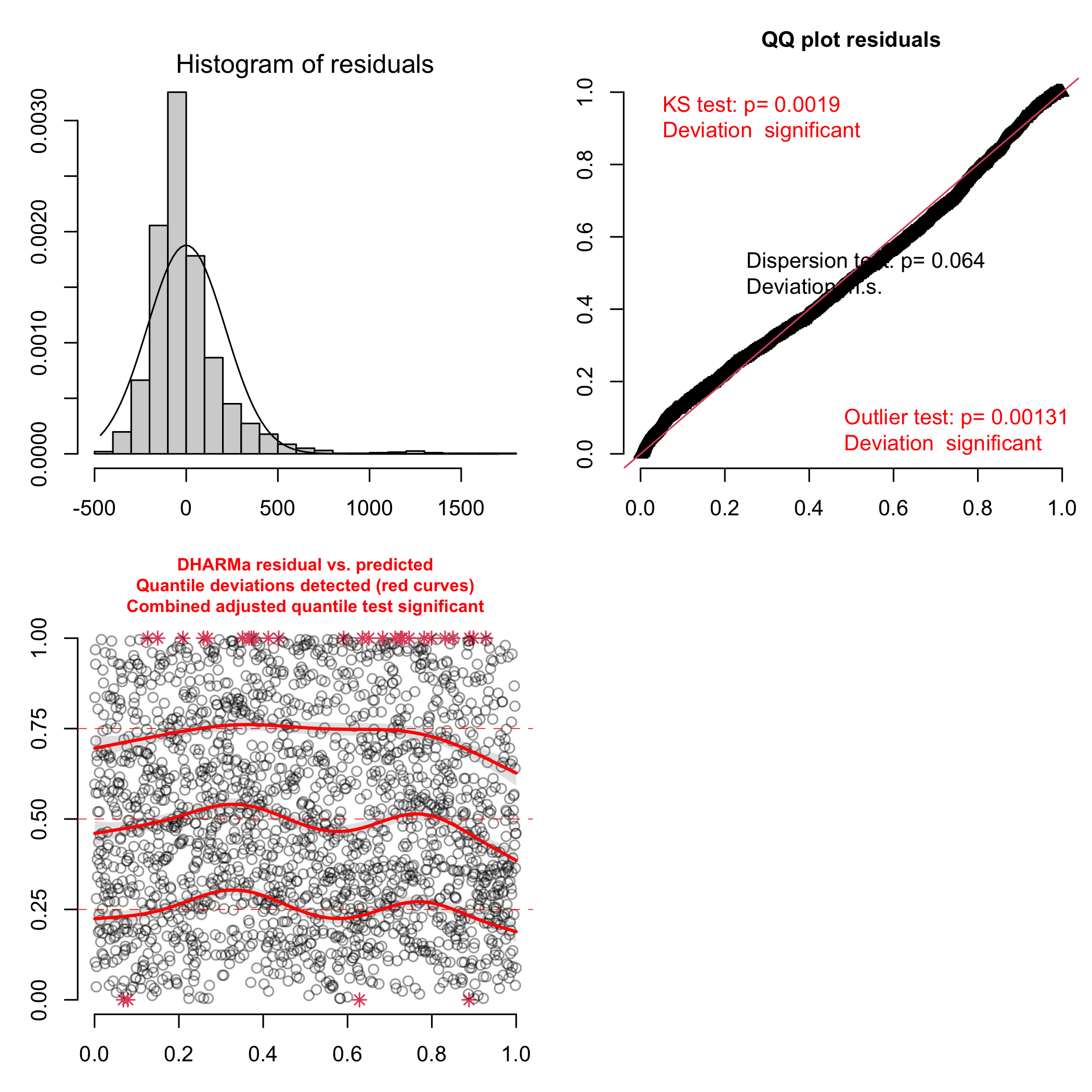

Figure 43: Model assumptions check ‘Model Between-Break Distance’ | Depicted are the histogram of residuals, the Q-Q plot (adapted for the modelled distribution; with test for deviation of the distribution (Kolmogorov-Smirnov, KS, outliers and overdispersion) and the scatter plot of the fitted values vs. the residuals. Plots were based on the DHARMa package (Hartig 2024).

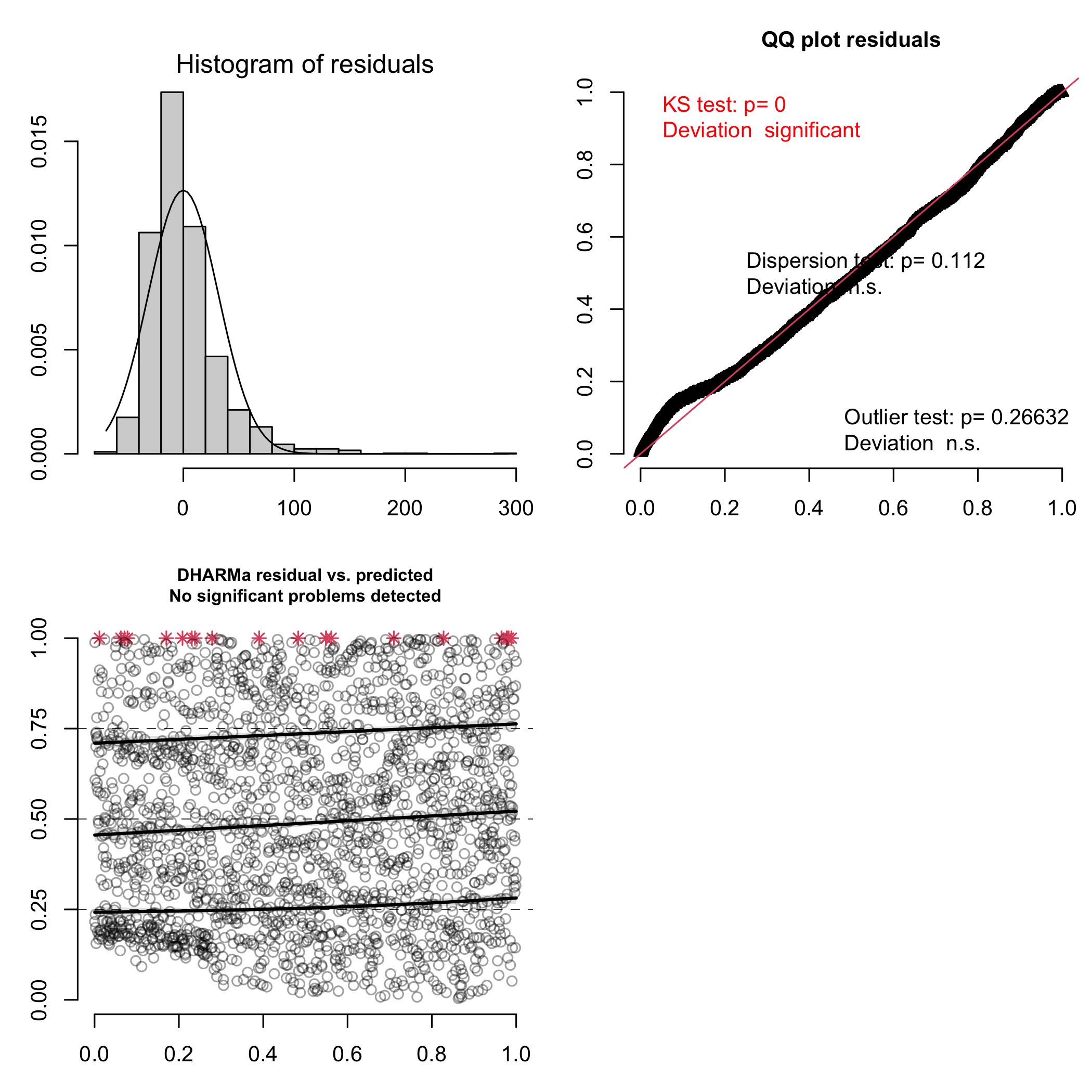

Figure 44: Model assumptions check ‘Model Break Duration’ | Depicted are the histogram of residuals, the Q-Q plot (adapted for the modelled distribution; with test for deviation of the distribution (Kolmogorov-Smirnov, KS, outliers and overdispersion) and the scatter plot of the fitted values vs. the residuals. Plots were based on the DHARMa package (Hartig 2024).

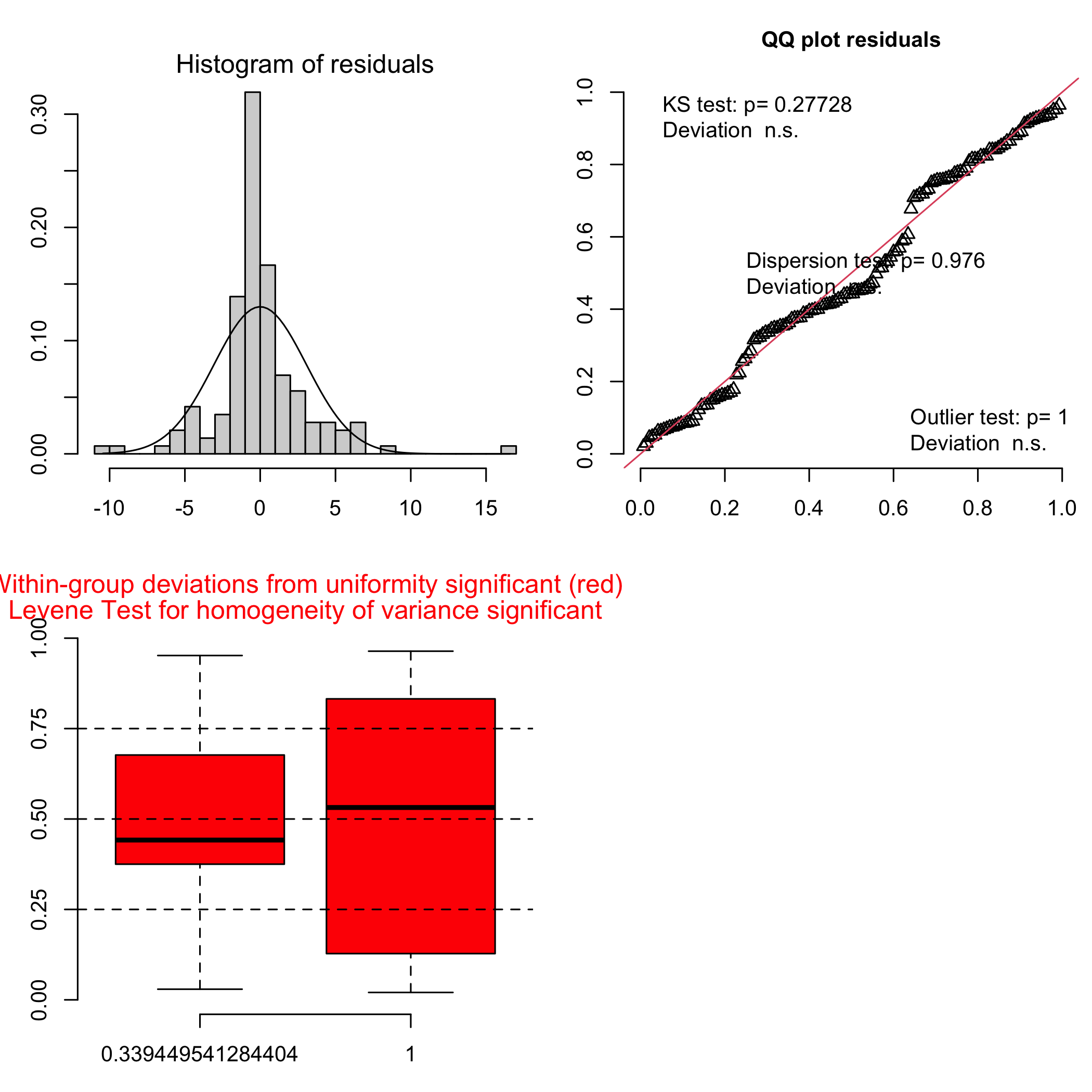

Figure 45: Model assumptions check ‘Model Group Size’ | Depicted are the histogram of residuals, the Q-Q plot (adapted for the modelled distribution; with test for deviation of the distribution (Kolmogorov-Smirnov, KS, outliers and overdispersion) and the scatter plot of the fitted values vs. the residuals. Plots were based on the DHARMa package (Hartig 2024).
